# The ubiquity of paradoxical regulation due to retroactivity

**DOI:** 10.64898/2026.12.18.775398

**Authors:** Domitilla Del Vecchio, Eduardo D. Sontag

**Affiliations:** Department of Mechanical Engineering, MIT, MA, USA; Department of Biological Engineering, MIT, MA, USA; Department of Electrical and Computer Engineering, Northeastern University, MA, USA; Department of Bioengineering, Northeastern University, MA, USA

**Keywords:** resource competition, systems biology, synthetic biology, gene regulation

## Abstract

Biological regulatory networks are often viewed as interconnected modules, in which the output of one module serves as the input to another. This view implicitly assumes that connections to downstream modules do not alter upstream dynamics. In biochemical systems, however, downstream targets bind upstream molecules, thereby imposing a load on the upstream system, a phenomenon known as *retroactivity*. Here, we develop a general input-output framework based on dynamical systems theory to describe retroactivity and unify a broad range of seemingly disparate and sometimes paradoxical behaviors in gene regulation and signal transduction. These include thresholding, delays in regulatory responses, reduced ultrasensitivity in signaling cascades, reversal of the sign of transcriptional regulation, squelching and auto-squelching in gene regulation, and scaffolding. The framework identifies a common underlying mechanism: binding interactions between upstream outputs and downstream targets generate a retroactivity signal, *s*, a reaction flux that alters upstream dynamics. Conventional regulatory behavior is recovered when this flux is negligible, which occurs when downstream targets bind only a small fraction of the upstream species, either because these species are at relatively higher abundance compared to the targets or because binding is weak. Thus, the framework provides a systematic basis for determining when biological modules can be treated as independent and when instead their behavior depends on context. More broadly, it offers a unified perspective for understanding unexpected behaviors in natural systems and for guiding the design of biomolecular systems with predictable modularity.

## 1. Introduction

A central organizing principle in biology is that complex regulatory networks can be understood by decomposing them into simpler functional modules. A transcription factor regulates a set of genes, a signaling pathway transmits information from a receptor to a downstream response, and regulatory modules are connected to form larger networks. This modular description is indispensable both for understanding natural biological systems and for engineering synthetic ones. Yet biochemical modules differ in an important respect from the idealized components used in many other areas of engineering: connecting a downstream system to the output of an upstream system can change the behavior of the upstream system itself. This phenomenon arises because biochemical signals are carried by physical molecules. A transcription factor that regulates a downstream promoter must bind to that promoter; an activated signaling protein must interact with downstream substrates; and many regulatory processes require access to shared molecular machinery. Consequently, a downstream system can sequester molecules that participate in the dynamics of the upstream system. The downstream system therefore acts as a *load*. The resulting influence of downstream processes on upstream dynamics has been termed *retroactivity*.

Retroactivity was originally introduced in (1) to formalize the loss of modularity caused by such loading and to provide a dynamical systems framework analogous to loading effects in electrical and mechanical systems. Even the simplest binding interactions can substantially alter system behavior. Downstream binding sites for a transcription factor can modify the effective input–output relationship of a transcriptional regulatory system, producing threshold-like behavior (2) and generating temporal sign-sensitive delays (3). In signaling networks, loading by downstream substrates or targets can similarly reshape responses (4, 5) and, in particular, suppress or quench ultrasensitivity (6). Conversely, suitable insulating mechanisms can reduce these effects and restore an approximately modular input–output behavior (7, 8).

A much broader collection of biological phenomena appears, at first sight, to be qualitatively different from classical retroactivity. Competition among transcriptional regulators for genomic binding sites can cause the biological effect of a regulator on its intended target to reverse sign: an activator can effectively become a repressor when embedded in a larger regulatory context, and a repressor can analogously become an activator (9). Shared cellular resources such as RNA polymerase and ribosomes can couple regulatory functions that would be independent in an idealized description in which resources were unlimited; competition for transcriptional cofactors underlies the classical phenomenon of *squelching* (10). At the network level, this coupling can generate behaviors that are absent from the corresponding network when resource sharing is neglected (11, 12). In *auto-squelching*, increasing the concentration of an activator can eventually decrease, rather than increase, expression of its target (13). Related nonmonotone “scaffolding” effects arise in systems in which productive function requires the assembly of several interacting components, including CRISPRa regulatory systems and bispecific or trispecific antibody therapies (14, 15). These effects are often analyzed separately because their biological implementations and mathematical models look quite different. Competition for DNA binding sites, sequestration of transcriptional machinery, loading of signaling proteins, competition for ribosomes or RNA polymerase, and formation of multicomponent complexes appear to represent distinct mechanisms. We argue here that they are manifestations of the same underlying dynamical phenomenon.

The common structure consists of an upstream system that produces an output species and a downstream system that interacts with that output through binding. The downstream binding targets may be DNA sites, protein substrates, mRNA, sigma factors, transcriptional regulators, or other molecular species. These targets bind the upstream output, which may be a signaling regulator or a shared resource. Binding changes the amount of output that remains free and, through mass balance, affects the dynamics of the upstream system. In this sense, the downstream system exerts retroactivity on the upstream system. The general input–output formulation developed here makes this influence explicit through a retroactivity signal *s*. In the absence of loading, *s* = 0, the upstream system exhibits the behavior that would ordinarily be assigned to it when considered in isolation. We refer to this as its *nominal* or intended behavior. Once the upstream system is interconnected with downstream targets, binding generally produces *s* ≠ 0, and the realized behavior may differ from the nominal one. Thus, the distinction between an isolated module and the same module operating in a biological context can be expressed precisely as the distinction between *s* = 0 and *s* ≠ 0.

A central observation is that the retroactivity signal becomes negligible when the downstream targets bind only a small fraction of the upstream species, either because the targets are scarce relative to that species or because binding is weak. In this regime, downstream sequestration represents only a small perturbation to the upstream system, and the nominal behavior is approximately recovered. In this case, the interconnected system approaches the behavior predicted by an ideal modular description. When the amount of downstream target is not negligible relative to the amount of upstream regulator, however, the retroactivity signal need not be small. The consequences can then be much more than quantitative changes in output level or response time. Appreciable retroactivity can introduce threshold behavior, substantial temporal sign-sensitive delays, and quench ultrasensitivity. It can further couple otherwise independent regulatory functions, generate nonmonotone dose responses, or even reverse the apparent sign of a regulatory interaction. The paradoxical behaviors considered in this paper therefore arise not from unrelated biological mechanisms but from different ways in which the assumption *s* = 0 fails. This viewpoint suggests a useful distinction between the *nominal* regulatory function of a biological component and its *contextual* regulatory function. The nominal function is the input–output relationship obtained when the retroactivity signal vanishes. It is the function implicitly assumed when calling a component an activator, a repressor, an ultrasensitive signaling module, or an independent gene-expression unit. The contextual function is the behavior realized after the component has been embedded in a larger system and exposed to downstream binding targets or shared molecular resources. These two functions need not agree qualitatively. Thus, biological context dependence is not merely a small correction to an otherwise fixed regulatory function. It can fundamentally alter the qualitative logic implemented by a network.

The same perspective also provides a natural interpretation of resource sharing. Two systems that are nominally independent can become dynamically coupled if they bind to, or compete for, a common molecular species. Each system then contributes a load that changes the availability of that shared resource, thereby modifying the behavior of the other. Resource-mediated coupling can therefore be viewed as an extension of the same retroactivity principle: interconnection occurs not necessarily because the output of one system is deliberately used as the input to another, but because different systems interact with a common finite pool of binding molecules. Similarly, scaffolding phenomena can be understood within the same framework. When productive activity requires the simultaneous assembly of multiple molecular components, increasing one component does not necessarily increase the amount of productive complex. Excess of one species may sequester another into incomplete or nonproductive complexes, thereby imposing an effective load and decreasing the desired output. Classical transactivator auto-squelching (13), CRISPRa scaffolding effects (14), and analogous phenomena in multispecific antibody systems (15) can thus be interpreted as different realizations of the same general mechanism of context-dependent loading. The resulting theory places retroactivity, resource competition, and multicomponent binding competitive effects within a common systems framework. From a biological perspective, it provides a way to understand how regulatory behavior emerges from the physical constraints imposed by finite molecular abundances and binding interactions. From an engineering perspective, it clarifies the conditions under which modular descriptions are justified and suggests principles for insulating designed biological systems from their downstream context. More broadly, it emphasizes that interconnection in biochemical networks is itself a dynamical operation: because signals are embodied by physical molecular species, transmitting a signal to a downstream process can necessarily perturb the system transmitting it.

The paper develops these consequences in increasing order of generality, described through a sequence of case studies. Section 2 introduces the general upstream–downstream architecture and the retroactivity signal used throughout the paper. Section 3 treats direct retroactivity in gene expression and signal transduction, including static and dynamic effects and mechanisms for insulation. Section 4 considers gene regulatory networks with several regulators and binding targets and shows how downstream loading can produce paradoxical regulation, such as effective repression by activators.

Section 5 shows how competition for shared cellular resources, modeled in detail for ribosomes, couples otherwise independent regulatory functions and how new network behaviors can emerge, and discusses squelching and competition for transcriptional resources as further instances. Finally, Section 6 turns to scaffolding systems whose function requires the assembly of multiple interacting components, including CRISPRa constructs and bispecific or trispecific antibody systems. Despite the diversity of the phenomena described in these vignettes, the same distinction recurs throughout: when retroactivity is negligible, the intended behavior is recovered, whereas appreciable loading can generate behavior dramatically different from that predicted by the unloaded system.

## 2. The general architecture of retroactivity

In this paper, we consider a general biomolecular interconnection between an *upstream system* and a *downstream system*. The terms “upstream” and “downstream” refer to the nominal direction of signal or resource transmission: the upstream system produces a molecular signal that is read by the downstream system. The general setup is illustrated in Fig. 1. The state of the upstream system is partitioned into internal variables *x* and output species *y* = (*y*_1_, …, *y*_*n*_). The components *y*_*i*_ are the molecular outputs that are directly read by the downstream system, whereas *x* affects the downstream system only indirectly through its effect on *y*. The vector *u*_*U*_ contains external inputs to the upstream system, such as extracellular ligands, optogenetic signals, physical stimuli, or regulatory species originating outside the system of interest.

**Fig. 1.**
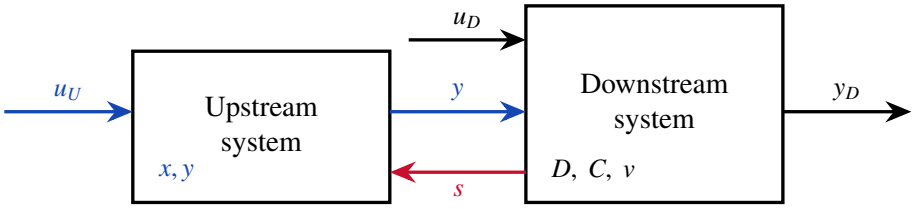
System architecture. An upstream system, with state variables *x, y* and input *u*_*U*_, drives a downstream system through the molecular signal *y*. The downstream system has state variables *D, C, v*, may have its own input *u*_*D*_, and produces an output *y*_*D*_. The red signal *s* represents retroactivity: the physical process by which the downstream system reads *y* feeds a load back into the upstream dynamics. In the biomolecular systems considered here, this load arises from binding of the upstream output to downstream molecular targets.

The downstream system is described by variables grouped into the blocks *D, C*, and *v*; not every application will require all three blocks. We allow the possibility of an external input *u*_*D*_ acting on the downstream system. The coordinates *D*_*k*_ of *D*, for *k ∈* {1, …, *m*} represent the class of downstream binding targets to which each of the outputs *y*_*i*_ can bind, and 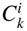 represents the complex of *y*_*i*_ bound with *D*_*k*_. When output *y*_*i*_ does not bind to target *D*_*k*_, we will assume that 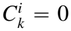. We also allow for each target to be bound by multiple outputs. When this binding is not exclusive and the same target *D*_*k*_ can be bound by two outputs *y*_*i*_ and *y* _*j*_, we will denote the corresponding complex by 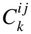, which is the same as 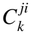. When target *D*_*k*_ is not bound by *y*_*i*_ and *y* _*j*_ concurrently, we will let 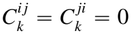. In general, it is of course possible to have complexes with more than two outputs and more than two targets. In this paper, we do not introduce them to avoid complicating notations. The framework that we propose, however, can be easily extended to include these additional complexes and to study the emergent regulatory effects. The additional downstream variables *v* accommodate interactions that arise in the more elaborate architectures considered later in the paper among the species of the downstream system. We define the *retroactivity*:

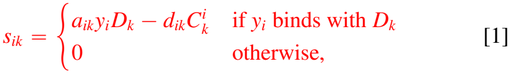

(with the convention *s*_*ik*_ = 0 when 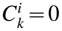). This is the key concept in this paper: *s*_*ik*_ acts as a correction term on *y*_*i*_ arising from its binding to downstream target *D*_*k*_ through reversible binding: 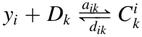. The aggregate retroactivity acting on the upstream output *y*_*i*_ is

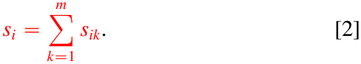

Thus, the individual quantities *s*_*ik*_ are binding fluxes associated with specific downstream targets, while *s*_*i*_ is the total flux that these targets impose on the upstream species *y*_*i*_. In addition to these, an output *y*_*i*_ can bind to a complex 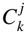 formed by output *y* _*j*_ and downstream target *D*_*k*_. We therefore have 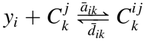, giving the net flux

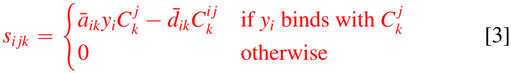

(with the convention *s*_*i jk*_ = 0 if 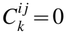). Here, *s*_*i jk*_ is the retroactivity arising on *y*_*i*_ due to its binding with *C*_*k*_^*j*^. Since the binding of *y*_*i*_ to its target *D*_*k*_ when this is bound by *y* _*j*_ may alter the binding and unbinding rates of *y*_*i*_ to *D*_*k*_, we have used “bars” to represent the possibly different binding rate constants. The aggregate retroactivity acting on the upstream output *y*_*i*_ due to binding with these complexes is thereby given by

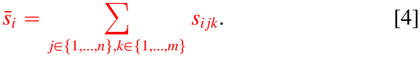

The genuine binding, production, dilution/degradation, and target-recovery processes common to the applications below can be represented schematically as

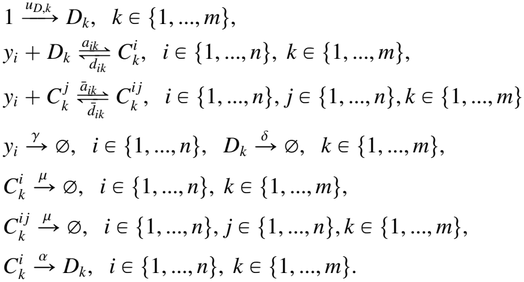

The last reaction represents recovery of a downstream target due to degradation of the protein *y*_*i*_ when bound to *D*_*k*_. In fact, depending on whether the degradation domain of *y*_*i*_ is exposed or not when bound to *D*_*k*_, it can be degraded, just like *y*_*i*_ or not, in which case we say the protein is protected from degradation. Therefore, if protection holds we have *α* = 0, otherwise we set *α* = *γ*; in the latter case, *µ* = 0, so that *y*_*i*_ is removed at the same rate whether free or bound. We use deterministic ordinary differential equation (ODE) models throughout, leading to the following ODE system:

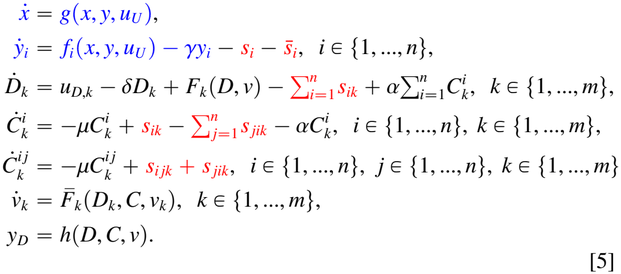

In Eq. 5, we have included generic terms to allow for interactions that are application-dependent but need not correspond to a single elementary chemical reaction. We collect their net contributions into functions *g* and *f*_*i*_ for upstream functions, and *F*_*k*_(*D, v*) and 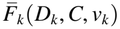 for additional interactions affecting the downstream variables *D* and *v*, respectively.

Solutions of Eq. 5 remain nonnegative if started from nonnegative initial conditions (see SI Appendix, Section S1). Let us define 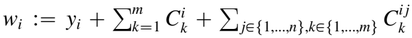, which represents the total amount of *y*_*i*_ in the system, either free (*y*_*i*_), bound to 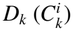, or bound to 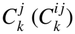. In the case in which *α* = 0 and *µ* = *γ*, that is, *y*_*i*_ and all its complexes decay at the same rate, which occurs when *y*_*i*_ is diluted but it is not degraded, then (see SI Appendix, Section S1) 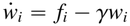, indicating that the total amount of *y*_*i*_ does not depend on the downstream system but only on the dynamics of the upstream system. Throughout the paper, we use the following convention: blue color is used for variables and dynamics associated with the upstream system, black for those associated with the downstream system, and red for the retroactivity terms coupling the downstream binding reactions back into the upstream dynamics.

The central comparison in this paper is between the physical interconnected system and its *unloaded* or nominal counterpart. *By “s* = 0*” we mean the idealized comparison obtained by suppressing the retroaction terms* −*s*_*i*_ *and* 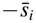 *in the upstream equations while allowing the downstream system to continue to read the signal y through the various terms s*_*ik*_ *and s*_*i jk*_. This counterfactual comparison isolates the effect of loading itself. If the retroactivity terms are absent, the upstream equations involve only *x, y* and *u*_*U*_, so the upstream output *y*_*i*_ evolves independently of the downstream system, and none of the paradoxical effects analyzed in this paper arise. Moreover, the physical interconnection approaches this unloaded limit when the amount of downstream binding targets is small compared with the total abundance of the corresponding upstream regulator, or when the relevant binding is sufficiently weak. Conversely, when downstream targets are not negligible on this scale, the retroactivity signal can substantially modify the behavior of the interconnected system.

Our goal is to characterize how these retroactivity terms alter input–output responses. Referring to Fig. 1, we will consider four progressively richer manifestations of the same architecture: (i) *Direct retroactivity effects*: We study the response *u*_*U*_ ↦*y* when the upstream system is either a gene-expression module or a signaling module, and ask how downstream loading changes its static and dynamic input–output behavior. (ii) *Paradoxical gene regulation*: We study the response *u*_*U*_ ↦*y*_*D*_ in a gene regulatory network containing multiple downstream DNA targets shared by an upstream activator *y*_1_ and a competing repressor *y*_2_. Retroactivity can then reverse the apparent sign of regulation. (iii) *Resource competition and squelching*: We study the response *u*_*D*_ ↦*y*_*D*_ in downstream architectures whose modules all sequester a shared upstream resource *y*. Retroactivity to the shared resource couples modules that would otherwise be independent. (iv) *Scaffolding effects*: We study *u*_*D*_ ↦*y*_*D*_, now for architectures in which productive downstream function requires uptake of two upstream resources, so that *y* is a vector of resources. The resulting retroactivities can generate nonmonotone responses in which increasing one downstream component decreases the desired output.

These four cases represent an increasing departure from the ideal modular picture: loading first modifies the response of a single module, then creates unexpected regulatory signs in more complex network topologies, couples nominally independent modules through shared resources, and finally produces nonmonotone behavior when several resources must be assembled into productive complexes.

## 3. Direct Retroactivity Effects

We first consider the most direct manifestation of retroactivity: a single downstream load changing the input–output behavior of the upstream system. We treat two examples. The first is a gene-expression system whose transcription-factor output binds downstream DNA; the second is a covalent-modification cycle. In both cases the question is how the *u*-to-*y* response changes when *y* is physically read by a downstream system. Fig. 2 summarizes this question.

**Fig. 2.**
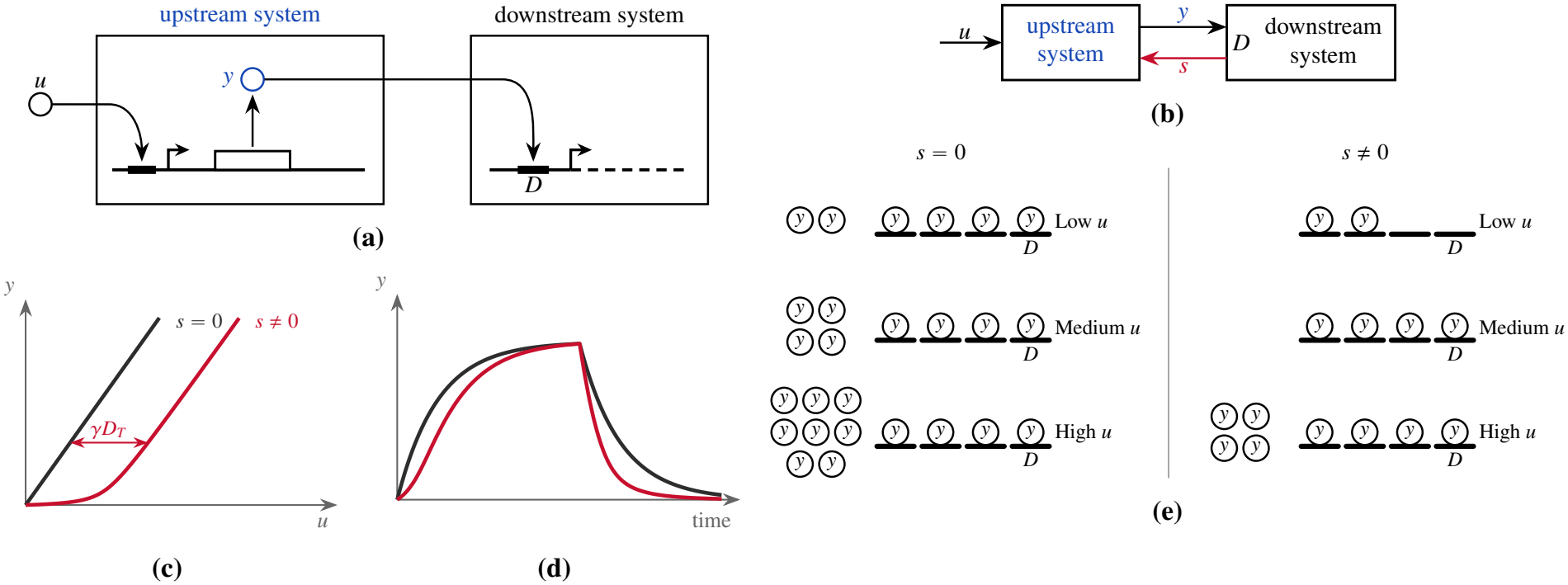
Direct retroactivity in a gene regulatory module. (a) Gene regulatory system diagram with an upstream transcriptional module producing a regulator targeting sites *D* in a downstream module. (b) The binding of the upstream output *y* to sites *D* generates a retroactivity signal *s*. (c) Illustration of the steady-state response of the transcriptional module when bound regulator is not protected from degradation (*α* = *γ*) and binding is tight: in this case, *y* stays low until the *D*_*T*_ downstream sites have been filled, shifting the response by an amount *γD*_*T*_. (d) Response to a pulse input applied at time 0, under the assumption that *α* = *γ*; now each plot is normalized by the value that it had when the input was removed. Retroactivity produces a sign-sensitive delay in the activation phase, but in contrast it produces an advance at the end of the input. In (b)–(d), the black curves correspond to no retroactivity, *s* = 0, while red curves correspond to *s* ≠ 0. (e) Molecular diagram comparing the no retroactivity case (*s* = 0) on the left to the retroactivity case (*s* ≠ 0) on the right. When *s* = 0, the value of *free y* depicted as unbound is equal to *u*/*γ* and does not depend on the presence of the downstream sites *D*, which we assume to have very high affinity so that they are all filled by *y*. When *s* ≠ 0 the value of *total y*, that is, the free plus the bound to *D*, called *y*_*T*_, is equal to *u*/*γ*. In this case, the molecules of *y* that in the left panel were free, are now the total amounts *y*_*T*_. Given the high affinity of the binding sites, these will fill all possible *D*.

### A. Transcriptional loading by downstream DNA sites

An upstream gene-expression module produces a transcription factor *y* that regulates downstream promoters by binding to DNA. Bound molecules are removed from the free transcription-factor pool and therefore cannot participate in the reactions constituting the upstream module. This load can be appreciable for high-copy plasmids, repeated decoy sites, or regulators with many genomic targets. The original analysis predicted that retroactivity is strongest when the abundance of binding sites is comparable to that of the transcription factor and when binding affinity is high (1). Natural regulators can be in this regime: certain *E. coli* transcription factors are present at fewer than ten copies per cell, a number comparable to, or smaller than, that of their binding sites (16, 17). In vivo experiments using an inducible LacI-LVA module in *E. coli* subsequently compared the same module with and without an additional plasmid carrying LacI operator sites, directly demonstrating both static and temporal effects of this load (3).

Here we specialize system 5 to when the upstream system is a genetic module and the downstream system is a binding DNA target (Fig. 2(a)). We will determine how the presence of this downstream target affects the upstream system’s input/output response, both when the input is a constant (steady state dose response curve) and when it is time-varying (dynamic response). We have *y* = *y*_1_, *u*_*U*_ = *u*, and *f*_1_ = *u* (Fig. 2(b)). The downstream system only has one target *D*_1_, which we will denote by *D*, and similarly just one complex 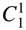, which will be denoted by *C*. Also, *u*_*D*_ = 0, *δ* = 0, *µ* = 0, 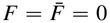 and *v* is absent. Therefore, the constitutive equations become

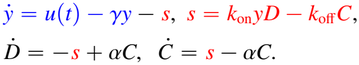

The decay rate constant *γ* captures degradation and the term *αC* accounts for the fact that it is possible for the protein *y* to be degraded, possibly at a different rate, while bound to *D*, which leads to *C* decaying with rate *αC* and to *D* freeing up from the complex also at rate *αC*. The chemical reactions corresponding to this system therefore are: 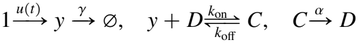. The analysis will consider two cases: (i) Protection from degradation: when *y* is bound to *D* it is not degraded, because, for example, the degradation site is obstructed from the binding with *D*. In this case, we have *α* = 0. (ii) No protection from degradation: when *y* is bound to *D* it still degrades, so that *α* = *γ*. In either case, we note that *D*_*T*_ ≔ *D*+*C*, the total amount of downstream target, is such that 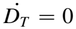, and hence *D*_*T*_ is a conserved quantity. We can therefore rewrite both systems as:

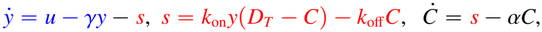

in which *α* = 0 for case (i) and *α* = *γ* for case (ii).

#### Effect of retroactivity on steady states

For a constant input *u*, there is a unique steady state, and when *α* = *γ* (case (ii)) and the dissociation constant 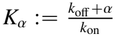 approaches zero, at steady state we have

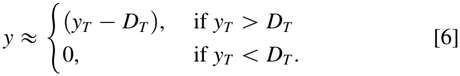

where *y*_*T*_ ≔ *y* +*C* is the total regulator (see SI Appendix, Section S2). To interpret the formula in Eq. 6, consider that at steady state *y*_*T*_ = *u*/*γ*. Therefore, as we increase the input *u*, the output *y* remains at zero until all the binding sites have been filled, a phenomenon called *thresholding* (Fig. 2(c)). The formula in Eq. 6 also makes explicit how the extent of the effect increases with the amount of downstream target sites *D*_*T*_. Experimentally, high-affinity decoy sites have been found to sharpen a graded transcriptional dose response into a threshold-like response (2), and the transition becomes sharper as the affinity of the decoys increases relative to that of the regulatory site (18).

When *α* = 0 (case (i)), instead, we have *y* = *u*/*γ*. This is the same steady state value of *y* with no retroactivity, *s* = 0. Therefore, when *α* = 0 the upstream system steady state *y* has homeostasis, that is, it does not depend on the presence of the downstream binding sites. This is a form of feedback regulation implemented by the continuous production and turnover of *y*, which manifests in the adaptation of *y* to step-changes in the amounts of downstream binding sites *D*. The molecular diagram of Figure 2(e) illustrates the difference between *s* = 0 and *s* ≠ 0 for the steady state.

#### Effect of retroactivity on dynamic behavior

Retroactivity also has a major effect on *transient* behaviors. We next illustrate such effects for the above simple model of transcriptional regulation; a similar analysis can be performed for the systems considered later on.

In order to probe dynamic effects, one can perform an experiment in which a system is stimulated by a rectangular pulse (3). It was found that during the interval when the input is applied the loaded response lags the unloaded response, but during the de-induction phase, the loaded response runs ahead of the unloaded one. In other words, loading does not just slow down the system; whether loads delay or advance the response depends on the direction of the input change. Fig. 2(d) illustrates the effect, which can also be seen in model simulations (see SI Appendix, Section S3).

Assuming that *k*_off_ and *k*_on_*D*_*T*_ are large compared to *γ* and *α*, that is, that DNA binding and unbinding are faster than transcription-factor production and removal (19), one can show (see SI Appendix, Section S3) that, for the output *y*(*t*) under a rectangular pulse input 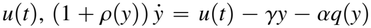, where we define 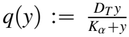 and *ρ*(*y*) = *q*′(*y*), with *K*_*α*_ as above. Therefore, the load *D*_*T*_ acts in two complementary manners: once through the *dynamic loading factor* 1 +*ρ*(*y*), which rescales time, and also through the term *αq*(*y*), which is only present if *α* ≠ 0, i.e., if bound regulator is not protected from degradation. Observe that 1 +*ρ*(*y*) ≈ 1 whenever *D*_*T*_ is small or if binding is weak (*K*_*α*_ *→* ∞), and is large for abundant downstream targets *D*_*T*_ which bind tightly (*K*_*α*_ small), which is consistent with the finding in (1). The net effect of these considerations is that, when starting from *y* = 0 and an input is applied, the prefactor is non-zero but *q* = 0, so there is a slow-down in the induction period. On the other hand (when *α* is large enough), the *αq*(*y*) term may dominate once *y* > 0 and thus creates a speed-up of the response.

In summary, even one transcription factor and one class of downstream DNA sites can produce thresholding or purely dynamic loading, depending on affinity, relative abundance, and the turnover of the bound regulator. In all cases the effects disappear in the limit of negligible downstream binding material or sufficiently weak binding.

#### Broader implications

Retroactivity makes it difficult to predict the behavior of a module once it is placed in a system, and in that sense it represents a limitation of modular design. Nevertheless, one can dually think of retroactivity as an enabler of flexibility: changing the number of targets or decoys tunes the abundance and dynamics of a transcription factor, thus modifying its downstream effects. Many natural systems exhibit retroactivity. Genome-wide binding studies have found that many transcription factors occupy specific sites with no apparent regulatory role, and such sites are often conserved across species, which suggests that they have a function, possibly as decoys that tune the response to the transcription factor (17). Post-transcriptional regulators are subject to the same effects. RNA decoys sequester small regulatory RNAs and RNA-binding proteins (17); for example, the RNA CsrB binds many copies of the global regulator CsrA and antagonizes its activity (20), and in *Arabidopsis* the noncoding RNA IPS1, which is induced by phosphate starvation, sequesters the microRNA miR-399 and raises the level of its target (21). Titration of microRNAs by their targets creates thresholds in target expression (22), and competition among RNAs for shared microRNAs is the basis of the competing endogenous RNA hypothesis (23). In *Drosophila* embryos, the actual levels of MAPK phosphorylation may depend on the concentration of substrates, and substrate competition serves to correlate these phosphorylation levels (4, 5).

The chitosugar utilization system of *E. coli* and *Salmonella* shows how the same interaction can play different roles depending on which partner is in excess. When chitosugars induce the *chb* transcript, it acts as a decoy that sequesters the small RNA ChiX and relieves the repression of the chitoporin gene *chiP*; in the absence of chitosugars, ChiX is in excess and the same base pairing represses *chbC* (17, 24, 25). The titration of ChiX is thought to set a threshold concentration of chitosugars and a delay for the activation of the system, the same two effects found above, and this may prevent induction when only small amounts of chitosugars are available (17, 25).

More generally, as an enabler of flexibility, context dependence might confer an evolutionary advantage. Indeed, Kirschner and Gerhart (26, 27) have argued that evolvability is facilitated when conserved core processes, which behave as robust modules, are connected by weak regulatory linkages, which can easily be rewired to produce phenotypic variation. Retroactivity conceptually refines the understanding of this process: as we show in this and the following sections, changing targets and decoys modifies how the module responds, shifting thresholds, introducing sign-sensitive delays, changing ultrasensitivity into graded responses, coupling pathways, or even inverting the directionality of a response to a stimulus, all the while leaving the upstream module unchanged. Considering that numbers of targets and decoys can be modified through small mutations of binding motifs, this process may be easier to achieve than changes in the kinetic constants of a module. In summary, weak linkages may reshape emergent responses across cell types and over evolutionary time.

### B. Retroactivity in covalent modification cycles

We next consider a signaling system based on reversible covalent modification. Such cycles are ubiquitous in cell signaling: a substrate is converted between an unmodified form and a modified form by two antagonistic enzymatic activities, and one of these forms carries the signal to downstream targets (Fig. 3(a)). Phosphorylation– dephosphorylation cycles are the most familiar example, but the same architecture also describes other modifications, such as methylation–demethylation, and the uridylylation cycle studied experimentally in (6). A central property of these cycles is that they can display zero-order ultrasensitivity when the enzyme modifications operate near saturation, a phenomenon that occurs when the substrates of each modification reaction are in abundance compared to their Michaelis-Menten constants (28).

**Fig. 3.**
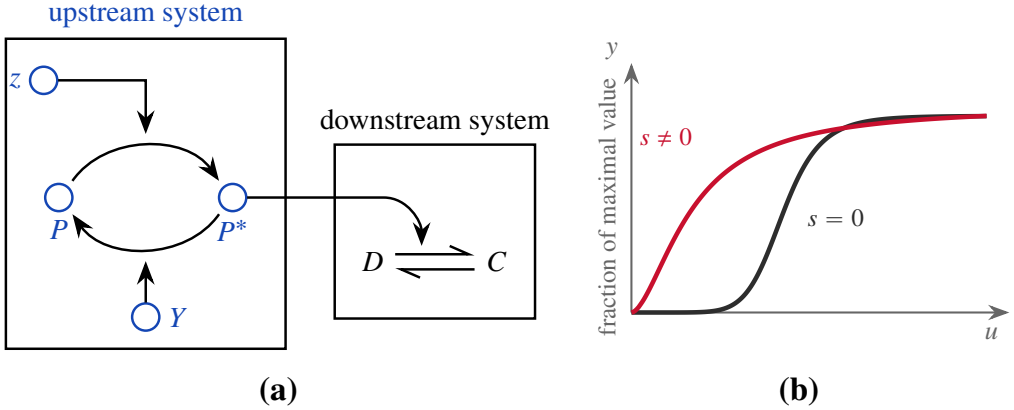
Direct retroactivity in a covalent modification cycle. (a) Diagram of a covalent modification cycle, where enzyme *z* catalyzes the conversion of *P* to *P*^∗^ and, in turn, enzyme *Y* catalyzes the conversion of *P*^∗^ back to *P*. Then *P*^∗^ binds with *D* to form complex *C*. Here, *D* can represent a DNA binding site, or more generally a substrate modified enzymatically by *P*^∗^. (b) An ultrasensitive response without retroactivity (*s* = 0) becomes less ultrasensitive in the presence of retroactivity (*s* ≠ 0).

Retroactivity is therefore particularly consequential: sequestration of either substrate form by a downstream target decreases the amounts available to the modifying enzymes and can move the cycle away from the zero-order regime.

We use the phosphorylation–dephosphorylation realization as illustration. The input is the production rate *u* of a kinase *z*. The kinase converts the substrate *P* into its modified form *P*^∗^ through the intermediate complex *C*_1_, while a phosphatase *Y* converts *P*^∗^ back to *P* through the complex *C*_2_. The output of the upstream signaling system is *y* = *P*^∗^. A downstream target *D*, in the role of *D*_1_ in system 5, reads this output by reversible binding, forming the complex *C*, in the role of *C*_1_^1^ in system 5, and generating the retroactivity flux *s*. We thus let the state of the upstream system be *x* = (*z, P, Y, C*_1_, *C*_2_) and *y* = *P*^∗^. The downstream system has 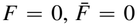, *v* and *y*_*D*_ are absent, and *f* and *g* are implicitly defined.

Introducing for simplicity the notation *U* ≔ *k*_1_*z*_*T*_, we determine how the load affects the shape of the steady state input/output response of the cycle, by computing the response coefficient defined as *R* ≔ *U*_90_/*U*_10_ where *U*_*x*_ is the value of *U* where *P*^∗^ reaches *x*% of its maximal value. This coefficient is a measure of the ultrasensitivity of the response: for a step-like response, *R* ≈ 1, while *R* = 81 for a Michaelis-Menten-like response (19). We let *z*_*T*_ ≔ *z* + *C*_1_, *P*_*T*_ ≔ *P* + *P*^∗^ + *C*_1_ + *C*_2_ + *C, Y*_*T*_ ≔ *Y* + *C*_2_, and *D*_*T*_ ≔ *D* + *C* be the total amounts of these species. Letting *α* = *γ*, that is, the decay rate of *P*^∗^ is the same whether it is bound to *D* or not (no protection), and assuming *z*_*T*_, *Y*_*T*_ ≪ *P*_*T*_, we can compute an explicit expression of *R*, which makes it clear the effect of the load. Specifically, when *γ* is sufficiently small *R* approaches 1 when 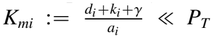, leading to an ultrasensitive response (28). For any fixed *K*_*mi*_, increasing the load *D*_*T*_, increases *R*, making the input/output response less ultrasensitive (19), as shown in Fig. 3(b) (see SI Appendix, Section S4).

This loss of sensitivity has been demonstrated experimentally in a purified biochemical system (6). That paper used the *E. coli* UTase/UR–PII covalent-modification cycle, in which glutamine controls the balance between uridylylation and deuridylylation of PII, and NRII acts as a downstream PII target. The unloaded cycle was ultrasensitive, with an apparent Hill coefficient of about 2; adding the NRII target changed the response to be less sensitive with an apparent Hill coefficient of about 1. The same study showed, both experimentally and with analytical models, that the effect of the load on the steady state response depends on whether the downstream target sequesters one or both substrate forms (modified and unmodified PII). When a load is applied to both the inactive *P* and active *P*^∗^ versions of the substrate, the expression of the response coefficient is modified, with the net effect that the reduction of ultrasensitivity is even more pronounced and in fact *R* → 81 as *D*_*T*_ → ∞, which corresponds to a non-ultrasensitive Michaelis-Menten type of response. This was shown in the experiments of (6), which resulted in a significant reduction of the effective Hill coefficient from 2.21 in the unloaded system to 0.74 in the loaded system. Therefore downstream binding redistributes the finite substrate pool and changes the steady-state signaling characteristic, which is even more graded than the Michaelis-Menten limit of the model.

#### Dynamic retroactivity in signaling

Dynamic retroactivity effects in the covalent modification cycle are analogous to those in the transcriptional loading example. Specifically, as before, the step-up temporal response is slowed down by the presence of a load, while the step-down can be faster when *α* is sufficiently large (see SI Appendix, Section S5). These effects were experimentally validated in a purified covalent modification cycle (29).

#### Insulation

The downstream binding reactions are fast and generate a very large instantaneous retroactivity flux, yet a signaling system whose internal dynamics are faster than the temporal variations in the upstream input *u*(*t*) can readjust rapidly enough that its observable output *y* = *P*^*^ remains close to the output of the system lacking the downstream load, i.e., the isolated system. This mechanism was formalized using singular perturbation arguments (30), and it was experimentally demonstrated in purified covalent modification cycles (29) and in covalent modification systems built in yeast cells (7). For a phosphorylation cycle, a sufficient regime for insulation combines fast modification and demodification reactions relative to the input dynamics (the larger the load, the faster the cycle must be) with a substrate pool large enough that the amount of modified substrate captured by downstream targets is a small fraction of the total. In our notation, the latter requirement is represented by *D*_*T*_ /*P*_*T*_ ≪ 1. This latter requirement is alone sufficient to ensure lack of steady state effects of retroactivity, as experimentally demonstrated in bacterial cells (8). The important point is that attenuation does not require the physical retroactivity flux *s* itself to vanish instantaneously: rather, the internal cycle rapidly absorbs its effect so that the connected output trajectory is close to the isolated one on the slower timescale of interest (see SI Appendix, Section S6).

#### Broader implications

Because downstream substrates (*D*_*T*_) in natural signaling cascades are typically present at much higher concentrations than upstream modifying proteins (*P*^*^), the sequestration effects are likely to be pronounced. Consequently, the input/output characteristics of an entire pathway may not be directly inferred from the responses of its constituent signaling modules. This further suggests that natural systems may exploit retroactivity to shape the response of a cycle without altering its underlying biochemical parameters. The implications of insulation are expected to be similarly broad. In fact, as noted in (7), many natural transcription factors in eukaryotic cells undergo covalent modification before binding to their genomic targets. Although these processes are often referred to as “futile” cycles (31), as they continuously modify and demodify proteins without an apparent functional outcome, such rapid cycling can insulate transcription factors from their downstream targets. This insulation allows transcription factors to regulate multiple targets without perturbing the signal they transmit through target-induced retroactivity.

## 4. Paradoxical regulation in gene regulatory networks

Gene regulatory networks (GRNs) often contain several transcriptional regulators that share multiple genomic targets. In such settings the effect of a regulator on one target cannot in general be inferred from its local biochemical action at that target alone. Binding elsewhere in the network changes the free pools of regulators, and hence changes the signals presented to the target of interest. This is a direct extension of the retroactivity mechanism discussed above, but it can have a qualitatively stronger consequence: an activator can acquire an *effective* repressive action, or a repressor can become an effective activator, even though their local biochemical functions have not changed. General effects of this type are already implicit in mechanistic descriptions of transcriptional networks that retain retroactivity from DNA binding (32). Here we focus on a minimal architecture in which the sign reversal for activators can be understood analytically and has been observed experimentally (33, 34). The system is illustrated in Fig. 4(a). Two upstream modules produce an activator *A* and repressor *R* with concentrations *y*_1_ and *y*_2_ respectively. Both regulators bind to a target in system Σ_1_, whose output is *z*_1_, and to additional binding sites in system Σ_2_ that act as decoys. At each decoy site, activator and repressor binding are mutually exclusive.

**Fig. 4.**
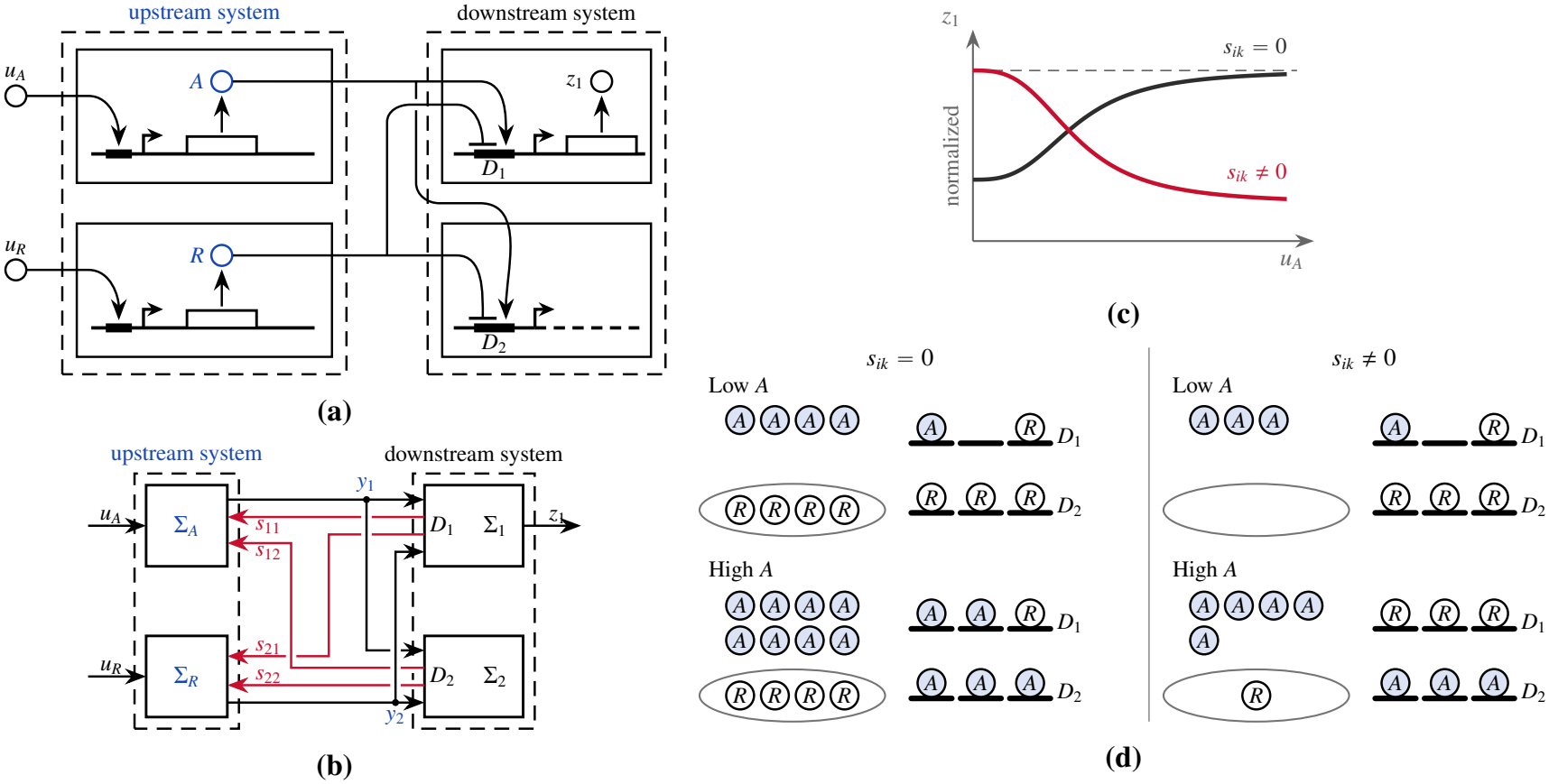
Paradoxical regulation generated by competition for genomic binding sites. (a) Gene regulatory diagram. Two upstream transcriptional modules express an activator *A* and a repressor *R*, which co-regulate target *D*_1_ expressing output protein *z*_1_, while competing for binding at decoy sites *D*_2_. (b) Here, *y*_1_ is the concentration of activator *A*, produced by Σ_*A*_ with input *u*_*A*_, and *y*_2_ is the concentration of repressor *R* produced by Σ_*R*_ with input *u*_*R*_. The red arrows are the retroactivities created by the binding interactions between *A* and *R* and the downstream sites *D*_1_ and *D*_2_: *s*_11_ and *s*_12_ act on Σ_*A*_, and *s*_21_ and *s*_22_ act on Σ_*R*_. (c) Schematic steady-state target output *z*_1_ plotted as a function of *u*_*A*_, where each curve is normalized by its own maximum (dashed line). When *s*_*ik*_ = 0 (*i* =1, 2, *k* = 1, 2), *A* acts as an activator. When *s*_*ik*_ ≠ 0, in the regime discussed in the text (abundant decoys, sufficiently weak binding of *A* to *D*_1_), increasing *u*_*A*_ decreases *z*_1_, so *A* acts as a repressor. (d) Molecular diagrams showing the effect of retroactivity as activator levels are increased from low *A* (top) to high *A* (bottom). When there is no retroactivity, *s*_*ik*_ = 0 for *i, k* = 1, 2 (left panel), the free amounts of *R* are not affected by the binding to the targets *D*_1_ and *D*_2_, and hence they are not affected by changes in *A*. As a consequence the amounts of *R* bound to the target do not increase since the free amount of *R* does not increase when *A* goes up. So, raising *A* increases target expression and no paradoxical behavior takes place. With retroactivity, *s*_*ik*_ ≠ 0 for *i, k* = 1, 2 (right panel), the free level of *R* is not constant as *A* increases, but its total amount (bound to the target and decoys, and free) is. At high concentrations, the activator *A* displaces *R* from the decoys (*D*_2_), so the free amount of *R* goes up and, as a consequence more of *R* can bind to the target *D*_1_, reducing target expression.

Referring to system 5, we will regard the upstream system as the one producing both the activator *A* and the repressor *R*, so that *y* = (*y*_1_, *y*_2_), while its downstream system will contain both Σ_1_ and Σ_2_ (Fig. 4(b)). There are two downstream targets, *D*_1_ and *D*_2_, in which *D*_1_ is the regulated target producing the output *z*_1_ while *D*_2_ represents genomic decoy sites. Here, 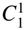 will represent the complex of *A* with *D*_1_, 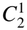 the complex of *A* with *D*_2_, 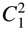 the complex of *R* with *D*_1_, and 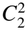 the complex of *R* with *D*_2_. In the upstream system, we have *f*_1_ = *u*_*A*_ and *f*_2_ = *u*_*R*_, while the downstream system captures the dynamics of *D*_1_ and *D*_2_. We also have *s*_*ijk*_ = 0, and *v* = *z*_1_. Also, *u*_*D,i*_ = 0, *F* = 0, and *δ* = 0. We will assume that proteins decay at the same rate whether bound or not to the downstream sites, *α* = *γ*. Note that *n* = 2 and *m* = 2. For the corresponding differential equations and reaction network, see SI Appendix, Section S7.

Analysis of the steady state of the differential equations predicts that when the binding of the activator to the target is sufficiently weak, then the presence of the decoy sites *D*_2_ causes the output *z*_1_ to decrease as the input to the activator *u*_*A*_ is increased (Fig. 4(c)). System Σ_2_ can therefore serve as a reservoir for the repressor. When activator abundance is low, a substantial fraction of repressor *R* is sequestered by the decoys. As the activator abundance increases, activator molecules displace repressor molecules from these decoys. The released repressor is then available to occupy the target in Σ_1_. If the binding of the activator to the target is weak enough compared to the binding of the repressor to the target, the available repressor will bind to the target instead of the activator (Fig. 4(d)), leading to decreased target expression.

### Broader implications

In this competitive binding problem, an activator and a repressor share a primary functional target as well as other genomic binding sites (thought of as “decoys”). Decoy sites alone already reshape the response to a single regulator (Section 3; see for instance (2, 18)), and appear in natural systems. Competition of an activator and a repressor for shared sites is a phenomenon that also arises in naturally occurring systems. As one example, in embryonic stem cells, T-cell factor 3 (Tcf3, also known as TCF7L1) counteracts SRY-box transcription factor 2 (Sox2) regulation by competing for binding at shared Oct–Sox regulatory elements, in a manner that is dependent on Oct4 (35, 36). Another example arises in hematopoietic differentiation, where GATA-binding transcription factors GATA1 and GATA2 recognize the same motif and GATA1 can displace GATA2 from shared genomic binding sites (37–39). Finally, in cell-cycle control, activating adenovirus E2 promoter binding factor (E2F) complexes and the multi-protein transcriptional repressor complex DREAM can also occupy the same E2F regulatory elements at promoters of genes involved in the G1/S transition (40–42). These examples all illustrate the potential biological relevance of competition for the same genomic binding site. As we have shown theoretically and experimentally in (33, 34), when the response of a target to one regulator depends on how decoy binding redistributes the other regulator, the net sign of regulation inferred from perturbation experiments need not match its local action. An analogous phenomenon has been observed in cancer epigenetics, where eliminating an activating chromatin regulator in the presence of a competing repressor resulted in an increase, not a decrease, of expression of a target gene. Competition between the two regulators can explain that phenomenon, as shown in (9). More generally, perturbation-based reconstruction of signaling networks is subject to similar ambiguities due to retroactivity (43).

## 5. Limited resource sharing

All the genes that are expressed in the cell, whether synthetic or endogenous, use the same molecular resources to transcribe DNA into mRNA and to translate mRNA into protein. These resources, in turn, are limited in the cell, which causes a situation of competition among different genes for expression resources. Resource limitation plays a role in both bacteria, especially at the translational level where ribosome limitations cap the total amount of protein that can be translated (44) and in eukaryotic cells wherein transcriptional activators can cause repression of off-target genes (10), a phenomenon called *squelching*. In the context of natural bacterial gene regulation, competition for RNA polymerase by different sigma factors is implicated in redirecting RNA polymerase toward genes involved in stress survival after nutrient depletion (45). In synthetic genetic circuits, it was shown that ribosome competition creates couplings among the expression of otherwise independently regulated proteins in bacteria (12) while competition for transcriptional co-factors couples the expression of independently regulated genes in eukaryotic cells (46). These resource competition phenomena are therefore ubiquitous in both natural and synthetic systems. Here, we demonstrate how these phenomena are due to retroactivity on the cellular resource pool and analyze mathematically the qualitative consequences for gene regulation more generally.

### Two parallel downstream systems

We first consider a scenario where two genes with output proteins *P*_1_ and *P*_2_ are independently regulated by inputs *u*_*D*,1_ and *u*_*D*,2_, and the translation of the mRNA into protein requires the use of a shared resource *R*. The upstream system subject to retroactivity is the pool of gene expression resources required for translation (*R*). The downstream system includes all the gene expression modules using such resources (Fig. 5(a)). Therefore, referring to the block diagram in Fig. 5(b) and to the general system 5, we have *y* = *R* and *x* is absent. The downstream system is given by gene expression modules producing the target mRNA *m*_*k*_, so that *D*_*k*_ = *m*_*k*_, for *k* ∈ {1, 2}. Therefore, *n* = 1 with *y*_1_ = *y* = *R, f*_1_ = *u*, and *D* = (*D*_1_, *D*_2_). The input of interest is *u*_*D*,1_, enhancing the production of *m*_1_, and the output is *y*_*D*_ = *y*_*D*,1_ = *P*_1_, the protein translated from mRNA *m*_1_. We have that *v*_*k*_ = *P*_*k*_, (with 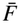 implicitly defined and *F* = 0 (see SI Appendix, Section S8). We take *α* = 0 as well as *µ* = *γ*, which models that mRNA bound to ribosomes is protected from degradation (a phenomenon called ribosome shielding or translational protection (47)). The question to be addressed here is: how is the *u*_*D*,1_ to *P*_1_ response when *s*_11_ and *s*_12_ are not zero?

**Fig. 5.**
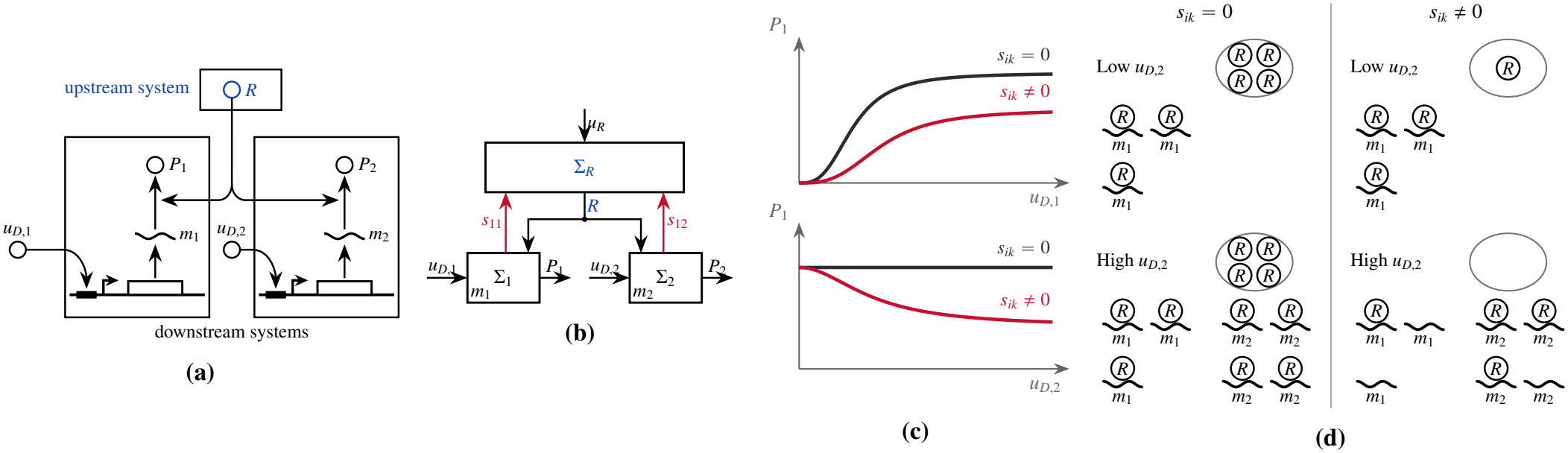
Coupling of two independent gene-expression modules through a shared resource. (a) Multi-gene expression system with shared ribosome. Inputs *u*_*D*,1_ and *u*_*D*,2_ control the transcription rate of mRNAs *m*_1_ and *m*_2_, which are translated by ribosome *R* into proteins *P*_1_ and *P*_2_, respectively. (b) The modules Σ_1_ and Σ_2_, with inputs *u*_*D*,1_ and *u*_*D*,2_ and outputs *P*_1_ and *P*_2_, both make use of the pool of ribosomes *R*, generated by the system Σ_*R*_, and in turn affect it through the retroactivities *s*_11_ and *s*_12_. (c) Schematic of the steady state response. Top: the response of *P*_1_ to *u*_*D*,1_ is lowered when *s*_12_ ≠ 0, because Σ_2_ competes for ribosomes. Bottom: as there is no direct path from *u*_*D*,2_ to *P*_1_ in the block diagram, *P*_1_ does not depend on *u*_*D*,2_ when *s*_12_ = 0; on the other hand, if *s*_12_ ≠ 0, then *P*_1_ decreases as *u*_*D*,2_ increases. (d) Molecular diagram showing the effect of increasing *m*_2_ by *u*_*D*,2_ when there is no retroactivity (*s*_*ik*_ = 0, *k* ∈ {1, 2}, *i* = 1, left) and when there is retroactivity (*s*_*ik*_ ≠ 0, *k* ∈ {1, 2}, *i* = 1, right). Without retroactivity (left), the free level of resource *R* (the upstream system’s output) are unchanged by the increase of *u*_*D*,2_. As a consequence, *R* occupies the same number of *m*_1_ molecules in system Σ_1_. By contrast, with retroactivity (right), it is not the free amount of *R* that is constant, but it is the total amount that stays constant, which includes the free *R* as well as that bound to either *m*_1_ or *m*_2_. As a consequence, when *u*_*D*,2_ increases, there are more molecules of *m*_2_ to which *R* can bind, the free *R* concentration goes down and, as a consequence, also the amount of *R* bound to *m*_1_ goes down, thereby reducing the output *P*_1_ of system Σ_1_.

We can obtain an explicit expression of *P*_1_ as a function of the input under the assumption of small free ribosome level and/or weak binding to the mRNA (see SI Appendix, Section S8). The resulting response of *P*_1_ to its own input *u*_*D*,1_ and to *P*_2_’s input *u*_*D*,2_ is shown in Figure 5(c). The corresponding molecular mechanism is depicted in Figure 5(d), which illustrates that when we increase the amount of mRNA *m*_2_ (via *u*_*D*,2_), the ribosome will occupy the *m*_2_ molecules, leaving less *m*_1_ molecules occupied. This ultimately leads to a decrease of the translated protein *P*_1_ as *u*_*D*,2_ increases. As in the previous cases, when *s*_12_ = 0, *s*_11_ = 0 in the differential equation of *R*, given by 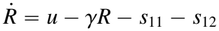, then the steady state *R* is not affected by the increase of *u*_*D*,2_. Therefore the output *P*_1_ is not affected by *u*_*D*,2_.

A detailed mathematical analysis of this system was performed in (12), along with experiments in a bacterial synthetic genetic circuit, that showed a decrease in *P*_1_ of up to about 70% due to the induction of a different *P*_2_ protein, both expressed from the same medium copy plasmids. The work also demonstrated that the levels of any two proteins *P*_1_, *P*_2_ are constrained on an “isocost line”, which captures conservation of ribosomes. A consequence of this work is that the levels of any two proteins in bacterial cells are coupled by competition for ribosomes, wherein increased expression of one protein will result in a decreased level of the other protein. The work also demonstrated that competition for transcriptional resources, such as RNA polymerase, is negligible in bacterial cells. By contrast, competition for transcriptional resources is substantial in mammalian cells and hence overexpression of one protein causes expression of other proteins to decrease, but due to competition for transcription cofactors (46). This phenomenon is classically called *squelching*. Gill and Ptashne introduced this term after observing that high expression of GAL4 derivatives could inhibit transcription from genes without GAL4 binding sites, and proposed that the activation domain was titrating a limiting component of the transcriptional machinery (10).

### Broader implications

These results indicate that competition for limited cellular resources can act as an indirect regulatory interaction. This provides a mechanism by which changes in one gene’s expression could affect other genes, potentially influencing cellular responses and coordination. For example, in bacterial cells, overexpression of a protein reduces the capacity of the cell to synthesize other proteins, especially those involved in growth, through ribosome re-allocation (48, 49). The competition of sigma factors for RNA polymerase is another example. During favorable conditions, *E. coli* uses the housekeeping sigma factor *σ* ^70^ to express genes needed for growth. When nutrients become limited, the alternative sigma factor *σ*^*S*^ (RpoS) increases and directs RNA polymerase toward genes involved in stress survival. Both sigma factors need the same limited pool of core RNA polymerase. As RpoS competes more effectively for that pool, transcription of some *σ*^70^-dependent genes can decrease. This competition was demonstrated experimentally in naturally occurring bacterial stress-response regulation (45). Therefore, resource competition is likely a pervasive phenomenon in natural regulatory mechanism.

### Two cascaded downstream systems

We now consider a modification to the above system, shown in Figure 6(a), in which the two downstream systems are connected to each other such that the output of the first system is an activator for the second system. This is a prototypical example of how competition for limited gene expression resources can affect the regulatory logic of gene regulatory networks, as experimentally investigated in (11). Referring to the block diagram of Fig. 6(b), the response of interest is the one of the output of the second gene expression module *y*_*D*_*= P*_2_ to the input of the first one *u*_*D*,1_, and how the presence of retroactivity *s*_11_, *s*_12_ in the differential equation of *R* affects such a response. By computing the steady state expression of the output proteins *P*_1_ and *P*_2_ as a function of the input *u*_*D*,1_ (see SI Appendix, Section S9), we obtain that, even if *P*_1_ increases with *u*_*D*,1_, *P*_2_ → 0 as *u*_*D*,1_ → ∞. On the other hand, when *u*_*D*,1_ = 0 we have that *P*_1_ = 0 and *P*_2_ = 0, and therefore, there must be a maximum for a non-zero value of *u*_*D*,1_. This leads to the biphasic response shown in Figure 6(c).

**Fig. 6.**
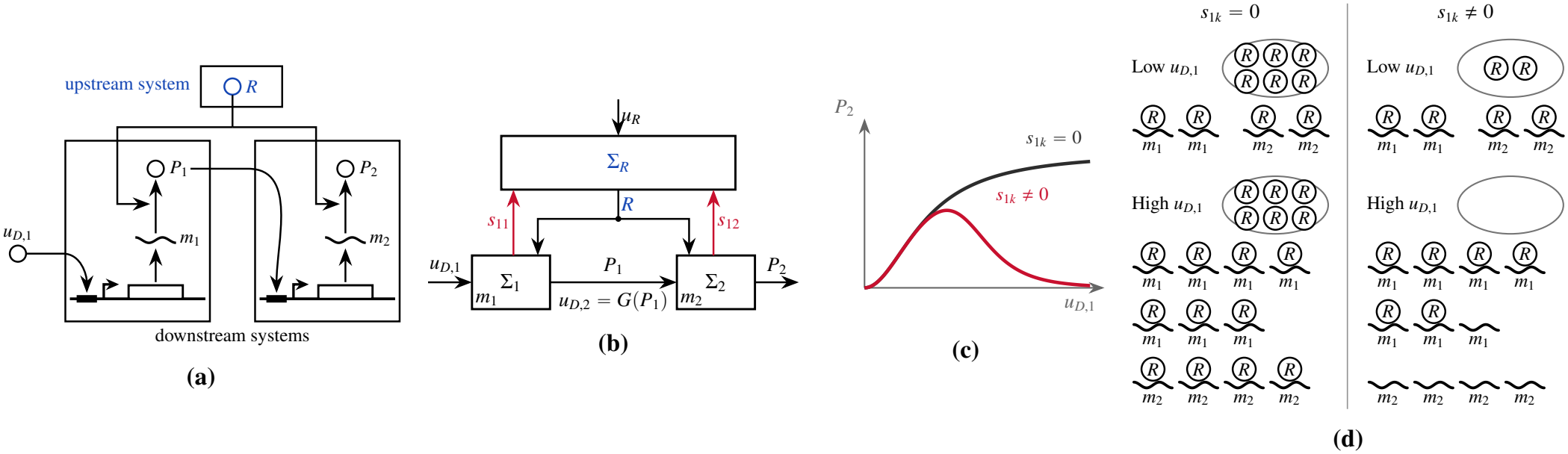
A cascade of two gene-expression modules that share the same finite resource. (a) Gene expression system with shared ribosome where the output of the first gene activates transcription of the second gene. (b) The output *P*_1_ of Σ_1_ drives the transcription of mRNA *m*_2_ in Σ_2_ through the input *u*_*D*,2_ = *G*(*P*_1_), and both modules make use of the pool of ribosomes *R*, inducing retroactivities *s*_11_ and *s*_12_ on Σ_*R*_. (c) Schematic steady-state response of *P*_2_ to *u*_*D*,1_. When *s*_*ik*_ = 0 the cascade response is monotone increasing, as expected from a cascade; on the other hand, when *s*_*ik*_ ≠ 0, this response becomes biphasic, in the sense that at high *u*_*D*,1_ we obtain a decrease in *P*_2_, because the mRNA *m*_1_ sequesters the ribosomes that would be needed in order to translate *m*_2_. (d) Molecular diagram showing the effect of increasing *u*_*D*,1_ in the absence, *s*_1*k*_ = 0, *k* ∈ {1, 2}, on the left, or in the presence *s*_1*k*_ ≠ 0, *k* ∈ {1, 2}, on the right, of retroactivity. Without retroactivity, the free amounts of *R* remain unchanged when *m*_1_ is increased via *u*_*D*,1_. As a consequence, more *m*_2_ will also lead to more *m*_2_ bound to *R*, which results in an increase of the output *P*_2_ of system Σ_2_. By contrast, with retroactivity, the total amount of *R*, that is, the one free plus bound to *m*_1_ or *m*_2_ stays constant, but not the free amount. In this case, when *u*_*D*,1_ is increased, the free amount of *R* drops, which can cause a drop in the amount of it bound to *m*_2_ even if *m*_2_ increases. This, in turn, causes a drop in the output *P*_2_ of system Σ_2_.

The mathematical model of this system was developed in (11), where predictions were tested on a synthetic genetic activation cascade in bacteria *E. coli*. The circuit consisted of two transcriptional activation stages. In the first stage, activator LuxR with small molecule AHL was transcriptionally activating NahR activator, which, in turn, was transcriptionally activating green fluorescent protein (GFP) output. Each activation stage considered separately had a monotone increasing dose response. Yet when the two stages were composed, the GFP response to AHL was biphasic for one circuit and could even become monotonically decreasing when resource demand was increased and the basal expression rate of *P*_2_ was non-zero. This is not explained by the standard composition of Hill functions (19), because that model treats free ribosome concentrations as fixed. In the model in (11) and this model, instead, when the level of mRNA *m*_1_ in the first stage is low, there is sufficient ribosome to translate both the *m*_1_ and the *m*_2_ molecules produced under *P*_1_ activation (Figure 6(d), left). When the level of *m*_1_ molecules increases, although more *P*_1_ will generate more *m*_2_ in the second system, the ribosome will be occupied by the *m*_1_ molecules and less of it will be available to translate mRNA *m*_2_ (Figure 6(d), right).

### Broader implications

This example illustrates how the emergent response of a gene regulatory network to its input is not only shaped by the intended regulatory interactions encoded by transcriptional regulators, but it is also shaped by competition for a limited pool of resources by the different genes in the network, as experimentally demonstrated in (11). For synthetic genetic circuit engineering, this result demonstrates how designing the local regulator/promoter interactions is insufficient to achieve a global regulatory response since ribosome competition modulates the effective gene regulatory output. More generally, beyond genetic circuits, this example shows how in a cascade of regulations in which each stage is sharing the same resource, the emergent input/output response does not follow solely from each stage regulatory activities, but is modulated by resource conservation that unavoidably couples all the stages together. Beyond gene regulatory networks, naturally occurring systems where this is found include signaling cascades where each stage uses the same phosphatase (50) and multi-site protein phosphorylation, in which each phosphorylation stage uses the same kinase (51). In a natural setting, these effects are therefore expected to be pervasive especially in signaling and metabolic networks.

## 6. Scaffolding

The resource-sharing examples of the previous section involved several downstream systems competing for one common resource. We now consider a complementary architecture: production of the output requires the simultaneous assembly of two or more finite molecular resources on the same target, or scaffold. Increasing the amount of this recruiting species initially promotes formation of the productive complex. At sufficiently high abundance, however, it can partition the required resources among different incomplete complexes, so that the amount of fully assembled complex decreases. The result is a biphasic dose response: more of the scaffold can eventually produce less activity. Scaffold proteins are ubiquitous in cellular networks as they offer a simple strategy for shaping selectivity in signaling pathways, output behaviors, and in enabling new responses from preexisting components (52). In transcriptional regulation, a related phenomenon is *auto-squelching*, wherein a potent transcriptional activator can cause the repression of its own targets at high concentrations. This occurs when the free-floating activator level becomes much higher than the concentration of the available cofactors. As a result, the free activators outcompete the DNA-bound activators for cofactor binding (46, 53). The term scaffolding is useful for the more general physical architecture in which one molecular species recruits several binding partners into a productive assembly.

We consider an instance of scaffolding in which we have two resources *R*_1_ and *R*_2_ that need to be assembled on a target *A* (the scaffold) to form a productive complex that enables transcriptional activation (Fig. 7(a)). The block diagram in Fig. 7(b) summarizes the systems viewpoint. The same binding reactions that are needed to generate the output also remove free *R*_1_ and *R*_2_ and therefore generate retroactivities *s*_1_ and *s*_2_. In the ideal unloaded comparison, these resource concentrations would not be changed by being read; in the physical system.

**Fig. 7.**
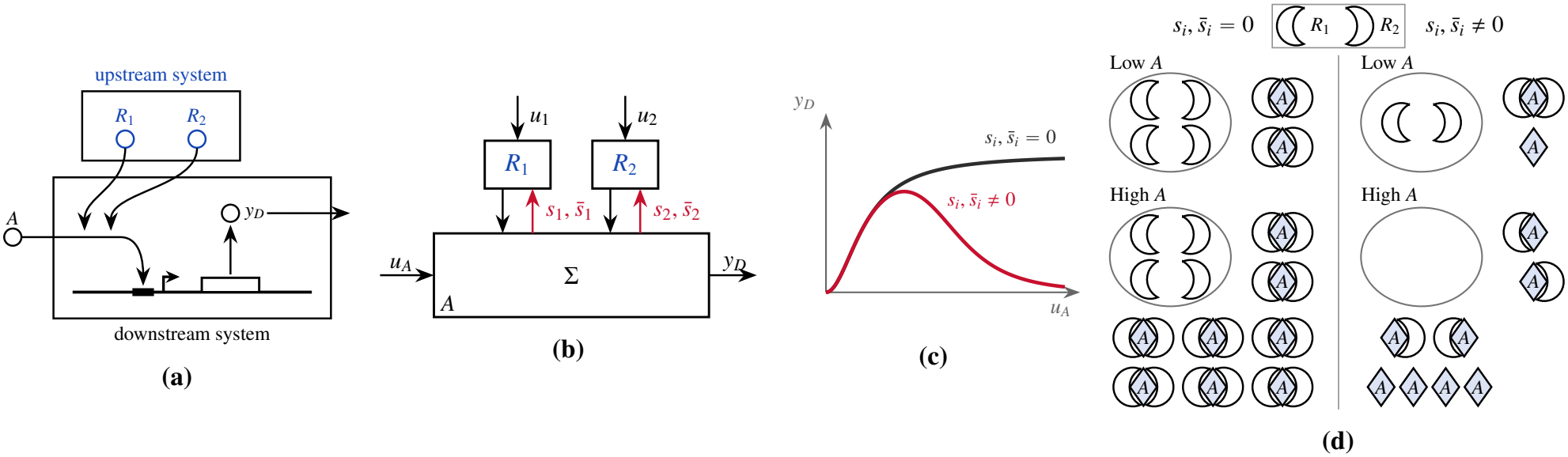
Scaffolding of two resources. (a) Gene regulatory system where activator *A* needs both *R*_1_ and *R*_2_ to activate the target gene. (b) The scaffold *A* is produced at rate *u*_*A*_ in system Σ, and is able to recruit the two resources *R*_1_ and *R*_2_, themselves produced at rates *u*_1_ and *u*_2_, respectively. We take the output *y*_*D*_ as the concentration of the protein whose expression is activated by the fully assembled complex. Binding to the scaffold generates the respective retroactivities *s*_1_, 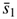 and *s*_2_, 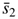, which thus deplete the corresponding free resource pools. (c) Schematic steady-state response of *y*_*D*_ to *u*_*A*_. If resources could be read without also being depleted (*s*_*i*_ = 0,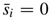), then increasing the scaffold would lead to a monotone response; however, with finite resource pools (*s*_*i*_ ≠ 0,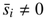) the response becomes biphasic. (d) Molecular diagram showing the effect of increasing the scaffold level *A* without retroactivity, that is, *s*_*i*_ = 0, 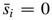, *i* ∈ {1, 2} (left) or with retroactivity, that is, *s*_*i*_ ≠ 0, 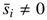, *i* ∈ {1, 2}. Without retroactivity, the free amount of resources *R*_1_ and *R*_2_ does not change as *A* is increased. As a consequence, increased *A* will lead to also an increase of the fully assembled complexes. On the other hand, with retroactivity, the total amount of the resources *R*_1_ and *R*_2_ stays unchanged as *A* increases, but their free amounts go down. In this case, the limited resources become spread among incompletely formed complexes, leading to a decrease in the concentration of fully assembled complexes, which results into a decrease of *y*_*D*_.

Referring to the general system 5, the upstream system has two outputs, namely the two resources *R*_1_ and *R*_2_, so that *y*_1_ = *R*_1_ and *y*_2_ = *R*_2_ and *n* = 2. The downstream system comprises an activator *A* that is produced at a constant rate *u*_*A*_ and is a binding target for both *R*_1_ and *R*_2_ and thus covers the role of *D*_1_ so that *m* = 1. Specifically, each of these resources can bind to the target *A*, one at the time, to form complexes 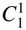 and 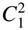, respectively, creating retroactivities *s*_11_ and *s*_21_ on *R*_1_ and *R*_2_, respectively. In turn, each of these complexes can bind to the additional resource. Specifically, 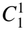 reversibly binds to *R*_2_ and 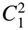 reversibly binds to *R*_1_ to form the fully assembled complex 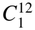. This fully assembled complex, in turn, leads to expression of protein output *y*_*D*_ = *v*. In our general model, we take *f*_*i*_ = *u*_*i*_, *F=* 0, 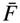 describing the production of *y*_*D*_ from 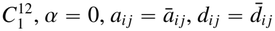, and let *µ* = *γ* = *δ* be the decay rate constant for all species other than *y*_*D*_. Observe that each resource is loaded in two ways: it can bind a free scaffold, or it can complete a scaffold that already carries the other resource. Here, we ask how the response of *y*_*D*_ to *u*_*A*_ is affected by *s*_1_, *s*_2_, 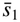, and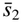. By computing the steady state of the differential equations (see SI Appendix, Section S10), one can show that *y*_*D*_ is zero for *u*_*A*_ = 0, and approaches zero for *u*_*A*_ → ∞ (Figure 7(c)). A similar statement holds for any number of independently binding molecules *R*_*i*_ as shown in (15). Diagrams in Fig. 7(d) illustrate the molecular mechanism by comparing the *s*_*i*_ =0, 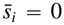 case to the case *s*_*i*_ ≠ 0,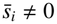.

### Transcriptional auto-squelching

In mammalian transcriptional regulation, squelching experiments provide an early biological example of general resource-titration principle, as indicated in the previous section (10). It was later experimentally demonstrated in mammalian cells that excess activator can sequester a limiting component from its own DNA target, leading to auto-squelching, that is, increased activator leads to overall repression of its target (46). The model proposed for this phenomenon in (46) fits the general scaffold model proposed in this section, in which *A* is the transcriptional activator, *R*_1_ is a transcriptional cofactor, such as the Mediator, and *R*_2_ is the DNA binding site on the target gene expressing *y*_*D*_. To achieve gene expression, the complex where the transcriptional activator is bound to the DNA and to the co-factor needs to form. In this situation, at moderate activator abundance, a productive assembly containing both can form efficiently. At excessive activator abundance, one population of activator molecules can capture the cofactor while another population occupies available DNA, reducing the fraction in which the required ingredients are brought together. We do not mean that every instance where an activator results in repression of its target is reducible to this scaffold model as transcriptional regulation involves many cofactors and other phenomena may also arise. What is general is the systems mechanism: an activator must recruit finite molecular partners, and increasing activator abundance changes the free concentrations of those partners. The same interaction that is required for activation therefore creates the retroactivity that can ultimately suppress activation.

### CRISPRa: A synthetic instance of scaffolding

CRISPR-mediated gene activation provides a particularly direct synthetic example of scaffolding. In the system studied in (14), the input scaffold RNA (scRNA), covering the role of *A*, contains binding elements that recruit both dCas9, as *R*_1_, and an RNA-binding protein fused to an activation domain (RBP-AD), covering the role of *R*_2_. A productive activation complex must contain the scRNA together with both of these resources and must then be localized to the target promoter. Experimentally, increasing scRNA expression produced a biphasic on-target response: output first increased, then plateaued, and finally decreased at high scRNA abundance. The model in that work identifies the same sequestration mechanism as the minimal scaffold model. At low scRNA abundance, dCas9 and RBP-AD are available in excess, so most scRNA can participate in complexes containing both resources. As scRNA becomes abundant relative to the free protein pools, however, scRNA–dCas9 and scRNA–RBP-AD intermediate complexes accumulate. These incomplete complexes sequester the two resources from one another and reduce the concentration of the complex containing both proteins. The transcriptionally active DNA-bound complex therefore decreases, and so does the target gene’s output (14). If the target DNA site is also treated as a binding partner, the idealized scaffold contains three ligands, an application discussed explicitly in (15). Although the detailed CRISPRa chemistry is not identical to the fully independent-binding model of (15), this model isolates the same generic high-dose mechanism: when a scaffold must collect several finite partners, excess scaffold can separate those partners into incomplete assemblies and reduce the fully productive complex. This interpretation also distinguishes the present phenomenon from the resource-sharing effects of the previous section. There, several genes interfere because they draw on a common resource pool. Here, even a single on-target CRISPRa response can become biphasic because one scRNA must simultaneously collect two limiting resources. The two effects coexist in multi-scRNA systems: different scRNAs compete with one another for dCas9 and RBP-AD, while each individual scRNA can also exhibit a high-dose on-target squelching effect.

### Bispecific and trispecific antibodies

The same mathematics arises outside gene regulation. A bispecific antibody can act as a scaffold that binds two distinct cell-surface receptors, for example a CD3 receptor on a T cell and a tumor-associated antigen on a cancer cell. The functionally relevant molecular species is then the ternary bridge in which one antibody molecule is bound to both partners. At low antibody concentration, increasing antibody dose creates more such bridges. At very high concentration, however, receptors on the two cell populations are increasingly occupied by different antibody molecules, so fewer antibodies simultaneously bind both partners. The fully bridged complex therefore decreases. This is precisely the *n* =2 scaffold response of (15). With respect to our model, the antibody covers the role of *A*, while the receptor on the T cell and the antigen on a cancer cell cover the role of the two resources *R*_1_ and *R*_2_.

For an ideal independent-binding bispecific scaffold, a theorem in (15) gives a strong statement: for arbitrary positive receptor totals and positive binding constants, the steady-state concentration of the ternary complex has one and only one maximum as total antibody concentration is varied. Trispecific antibodies lead naturally to the *n* = 3 version, and the same theorem guarantees a unique maximum of the fully bound complex. The biological readout— for example, target-cell killing—need not be exactly proportional to complex concentration over every dose range, so the theorem is a statement about the molecular assembly rather than directly about a clinical dose-response curve. It nevertheless provides a rigorous mechanistic basis for a biphasic component of such responses. The connection with retroactivity is again direct. The receptors or other ligands are affected by binding to antibody, thus changing their free abundances. As scaffold dose rises, the free ligand concentrations decrease monotonically and the ligands become distributed among an increasing number of partially occupied scaffolds (15).

In summary, scaffold-induced biphasic responses represent a particularly strong manifestation of retroactivity, which is pervasive in several cellular molecular interactions. When a productive output requires several finite resources to be assembled on the same molecular species, loading can reverse the sign of the dose response itself. In the independent-binding scaffold model this is a universal property for two or more required ligands, and the same sequestration logic appears in classical transcriptional auto-squelching, CRISPRa, and multispecific antibody systems.

## 7. Conclusions

We have argued that a single mechanism underlies a broad class of context-dependent behaviors in biomolecular networks: when downstream targets bind an upstream species, the resulting binding flux *s* acts back on the upstream system’s dynamics. Thresholding, sign-sensitive delays, reversal of the sign of regulation in gene regulatory networks, reduced ultrasensitivity in signaling cycles, coupling of the expression of independently regulated genes through shared resources, and the nonmonotone responses of scaffolds all arise when *s* is appreciable. Instead, the nominal behavior of each system is recovered when *s* is negligible. This gives a simple criterion for deciding when a modular description can be used. Our analysis relies on deterministic mass-action models and focuses mainly on steady states; stochastic and spatial effects, as well as insulation strategies for the many classes of effects besides signaling cycles, remain to be explored.

### AI use

During the preparation of this manuscript, the authors used various AI tools to help edit the paper and to improve the clarity and readability of the Introduction and Conclusion sections.

## Acknowledgments

This work was partially supported by grant AFOSR FA9550-22-1-0316.

## Supporting Information for The ubiquity of paradoxical regulation due to retroactivity

### S1. Nonnegativity **of dynamics, and equation for** *w*_*i*_

Solutions of these equations remain nonnegative if started from nonnegative initial conditions. This can be proved by showing that motions at the boundary point into the nonnegative orthant, as follows. Since the variables *y*_*i*_, *D*_*k*_, 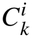,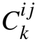 are nonnegative, we have that each *s*_*ik*_ ≥ 0 when 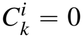 and −*s*_*ik*_ ≥ 0 when *D*_*k*_ = 0, and the same properties hold for the *s*_*i*_. Similarly, each *s*_*ijk*_ ≥ 0 when 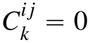 and thus, for each *i*, 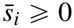 when 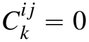. Also, *s*_*ik*_ ≤ 0 and *s*_*ijk*_ ≤ 0 when *y*_*i*_ *=* 0, so also −*s*_*i*_ ≥ 0 and 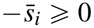 when *y*_*i*_ *=* 0.

Recall that we defined

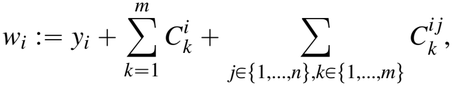

which represents the total amount of *y*_*i*_ in the system, either free (*y*_*i*_), bound to 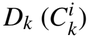, or bound to 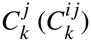.

We have that

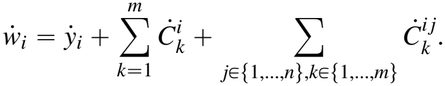

Because 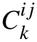 and 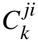 are the same species, we set 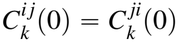 so that 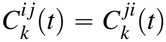 for all time *t* ≥ 0.

Therefore,

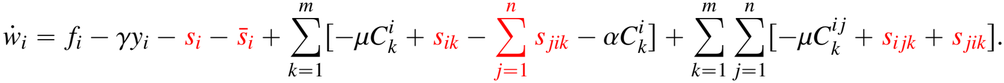

Since 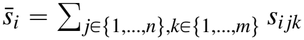, we obtain that

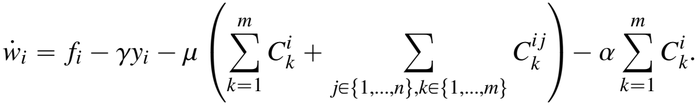

Therefore, if *α =* 0 and *µ= γ*, that is, *y*_*i*_ and all its complexes decay at the same rate, which occurs when *y*_*i*_ is diluted but it is not degraded, it follows that

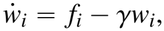

as claimed.

### S2. Computing retroactivity on steady states in the transcriptional loading example

We recall the equations (see Fig. S1 for a molecular picture):

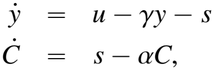

where *s* = *k*_on_*y*(*D*_*T*_ − *C*) − *k*_off_*C*, with *D*_*T*_ = *D* +*C* (a constant). We will focus on the *α*=*γ* case (ii). For a constant input *u*, there is a unique steady state, which satisfies *s* = *αC* and hence:

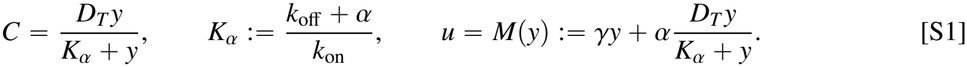

**Fig. S1.**
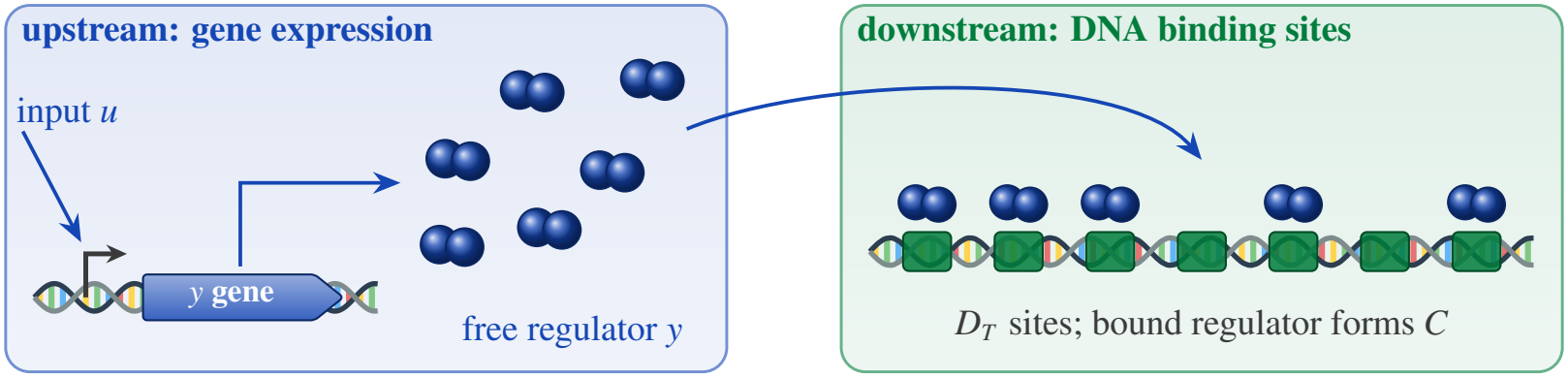
Molecular picture of the transcriptional loading example of Sections S2 and S3. Left: the input *u* drives the expression of the gene for the regulator *y*, which accumulates as free regulator. Right: the downstream module has *D*_*T*_ DNA binding sites, and regulator bound to a site forms the complex *C*. Free regulator binds empty sites (blue arrow). Regulator bound to a site is not free, so it does not count as the upstream output *y*. This removal of free regulator by the downstream sites is what creates retroactivity.

The function *M* : [0, + ∞) → [0, + ∞) is strictly increasing. Since *M* (0) = 0 and lim_y→ +∞_ M (y) = +∞, it follows that it admits an inverse y = M^−1^ (*u*), which is also strictly increasing. This means that direct retroactivity might quantitatively change a gain or a threshold, but does not reverse the monotonically increasing sign of regulation.

In particular, when free and bound regulator turn over at the same rate, *α* = *γ*, the total regulator *y*_*T*_ ≔ *y* + *C* satisfies 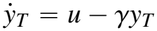, and thus *u* = *γy*_*T*_ at steady state. Substituting this expression into the last equality in Eq. S1, and using that *α= γ*, after dividing by *γ* we obtain:

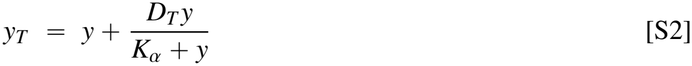

As before, the right-hand side is strictly increasing, so this equation on *y* has a unique positive solution, which we denote by *y*(*y*_*T*_; *K*_*α*_). When *K*_*α*_ is small, we claim that the approximation in Eq. 6 holds, that is:

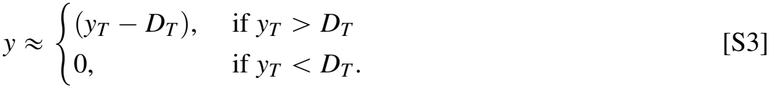

Using the notation (*x*)_+_ = max {*x*, 0} for the right-hand side of Eq. 6, the precise claim is that the solution *y(y*_*T*_; *K*_*α*_ )decreases monotonically to (*y*_*T*_ − *D*_*T*_)_+_ as *K*_*α*_ ↓ 0 and more specifically that the following estimate holds:

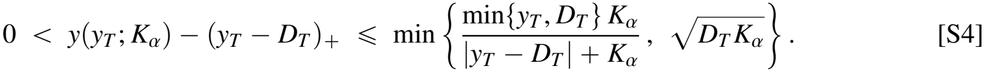

This estimate tells us that the approximation error is *O*(*K*_*α*_) on any set |*y*_*T*_ *−D*_*T*_ |≥*c* >0 (from the first term), and can never be larger than 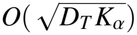 (from the second term). The maximum error is confined to a narrow interval of width 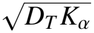around the threshold *y*_*T*_ = *D*_*T*_, which is the point where where the corner of the piecewise linear function in Eq. 6 is rounded off. See Fig. S2 for an illustration.

To establish the estimate in Eq. S4, we first multiply Eq. S2 by *K*_*α*_ +*y*, and obtain the following quadratic equation:

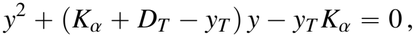

which can be rearranged as follows:

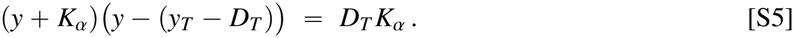

We have that *y*(*y*_*T*_; *K*_*α*_) is the positive solution of the quadratic:

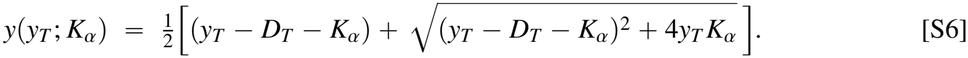

#### Proposition S1.

*Fix D*_*T*_ *> 0 and let δ* := *y*_*T*_ − *D*_*T*_, *m* := *min*{*y*_*T*_, *D*_*T*_}, *and e* := *e*(*y*_*T*_; *K*_*α*_) = *y*(*y*_*T*_; *K*_*α*_) − (*y*_*T*_ − *D*_*T*_)_+_. *Then:*

i. *e > 0 and e*(*e* + |*δ*| + *K*_*α*_) = *mK*_*α*_, *so that*

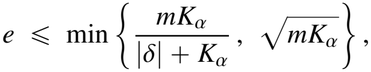 *which gives Eq. S4 since m ⩽ D*_*T*_.
ii. *∂y*(*y*_*T*_; *K*_*α*_)*/∂K*_*α*_ *> 0 for every y*_*T*_ *> 0; hence y*(*y*_*T*_; *K*_*α*_) *decreases to* (*y*_*T*_ − *D*_*T*_)_+_ *as K*_*α*_ *↓ 0*. *Proof*. We first show (i). Write *y* = *y*(*y*_*T*_; *K*_*α*_). By Eq. S5, (*y* + *K*_*α*_)(*y* − *δ*) = *D*_*T*_*K*_*α*_, so we have that *y* − *δ* = *D*_*T*_*K*_*α*_/(*y* + *K*_*α*_) > 0, so since *y* is the positive root, *y* > max{0, *δ*} = (*y*_*T*_ − *D*_*T*_)_+_, which gives us that *e* > 0. We want to show next that *e*(*e* + |*δ*| + *K*_*α*_) = *mK*_*α*_.

There are two cases to consider. Take first *y*_*T*_ ⩾ *D*_*T*_. In this case, *e* = *y* − *δ, m* = *D*_*T*_, and |*δ*| = *δ*, and so (*y* + *K*_*α*_)(*y* − *δ*) = *D*_*T*_*K*_*α*_ becomes (*e* + *δ* + *K*_*α*_)*e* = *mK*_*α*_, as we wanted.

The second case is *y*_*T*_ < *D*_*T*_. Now *e* = *y, m* = *y*_*T*_, and |*δ*| = −*δ* = *D*_*T*_ − *y*_*T*_, and (*y* + *K*_*α*_)(*y* − *δ*) = *D*_*T*_*K*_*α*_ is now equivalent to: (*e* + *K*_*α*_)(*e* + |*δ*|) = *D*_*T*_*K*_*α*_. That is,

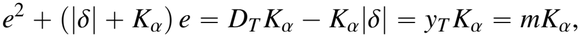

which is again the identity that we wanted.

Removing *e* or |*δ*| + *K*_*α*_ in the second factor, we have in particular *e*(|*δ*| + *K*_*α*_) ⩽ *mK*_*α*_ and *e*^2^ ⩽ *mK*_*α*_ respectively, giving the inequality in (i).

(ii) We perform implicit differentiation of Eq. S2 with respect to *K*_*α*_ (keeping *y*_*T*_, *D*_*T*_ constant) to obtain:

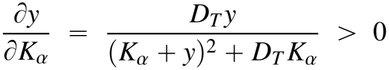

which means that *y* strictly increases as a function of *K*_*α*_, which is the same as saying that it decreases as *K*_*α*_ ↓ 0, which is what we wanted. □

### S3. Dynamic effects in the transcriptional loading example

A natural experiment for probing dynamics is to force a system with a *rectangular pulse*, in which the input *u*(*t*) is held at a constant positive value *u*(*t*) ≡ *ū* over an interval [*T*_on_, *T*_off_], and is zero outside this interval. This is what was done in the experiments reported in (1). Both the loaded and the unloaded system are started from rest at time *t* = 0 meaning that *y*(0) = 0 (no regulator has yet been produced) and *C*(0) = 0 (no downstream site is occupied). For the input *u* = 0, this is the only steady state for either of the two systems, so the states remain zero until time *t* = *T*_on_. We assume that *T*_off_ − *T*_on_ is large enough so that at the end of the *induction* phase *t* ∈ [*T*_on_, *T*_off_] each system comes close to its own plateau, before the input is reset to zero in the *de-induction* phase. The difference between the loaded (with retroactivity) and unloaded (*D*_*T*_ = 0) behaviors is shown in Fig. S3: during induction, the loaded response lags the unloaded response, but during the de-induction phase, the loaded response runs ahead of the unloaded one. In other words, loading does not just slow down the system; whether it delays or it advances the response depends on the direction of the input change. During this experiment, the loaded and unloaded systems start induction from the same state; however, they do not start de-induction from the same state, as the loaded system settles at a lower plateau. In Fig. S3, we normalized each plot by its own plateau in order to make the two de-induction phases visually comparable.

**Fig. S2.**
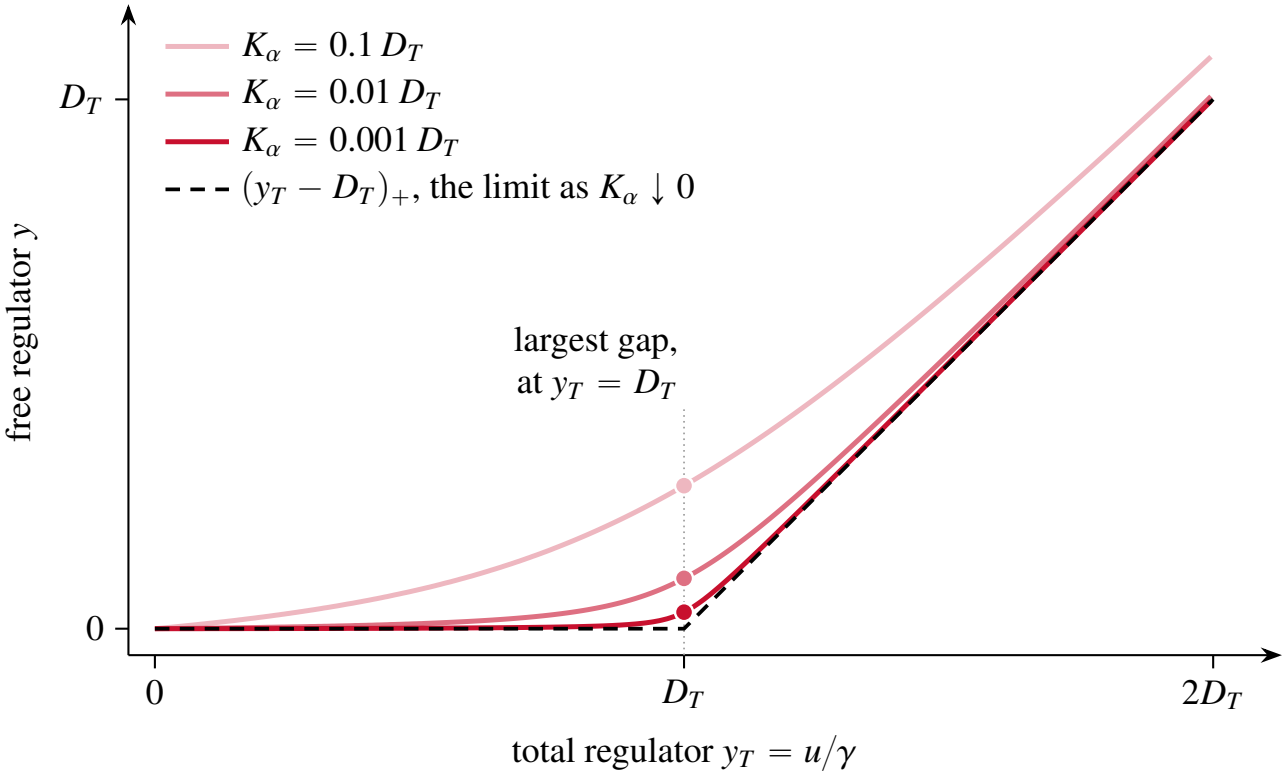
Approximation of the steady-state free regulator by the threshold-linear (“ReLU”) function in Eq. 6, for *α = γ*. The solid curves show the steady state *y* (*y*_*T*_; *K*_*α*_), that is, the positive solution of Eq. S2, given in closed form by Eq. S6, as a function of the total regulator *y*_*T*_, for *K*_*α*_ *=* 0.1 *D*_*T*_, 0.01 *D*_*T*_ and 0.001 *D*_*T*_ (from light to dark). The dashed line is the limit (*y*_*T*_ *−D*_*T*_)_+_ as *K*_*α*_ ↓0. Since *y*_*T*_ = *u*/*γ* at steady state, the threshold *y*_*T*_ = *D*_*T*_ corresponds to the input *u* = *γD*_*T*_, and for larger inputs the limit *y* = *u*/*γ* − *D*_*T*_ is the response without retroactivity, *y* = *u*/*γ*, shifted to the right by *γD*_*T*_. This is the shift marked in Fig. 2(c), where the response is plotted against *u*. Each curve lies above the limit and decreases to it, uniformly in *y*_*T*_, as *K*_*α*_ decreases (Proposition S1). The gap is largest at the threshold *y*_*T*_ = *D*_*T*_ (dots), where it equals 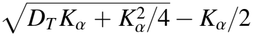 that is, 0.27 *D*_*T*_, 0.095 *D*_*T*_ and 0.031 *D*_*T*_, so that each tenfold decrease of *K*_*α*_ divides it by only about 3, in line with the bound 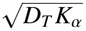 in Eq. S4. Away from the threshold the gap is *O* (*K*_*α*_): at *y*_*T*_ *=* 2*D*_*T*_ it is 0.084 *D*_*T*_, 0.0098 *D*_*T*_ and 0.0010 *D*_*T*_. The axes are offset slightly, so that the flat part of the limit, on *y* = 0, is visible.

DNA binding and unbinding are typically fast compared with transcription-factor production and removal (2), that is, *k*_off_ and *k*_on_*D*_*T*_ are large compared to *γ* and *α*. We will assume this. We now let the input *u = u(t)* be time-dependent, requiring only that it be bounded; in particular it may be switched on and off instantaneously, as in a rectangular pulse. We next focus on analyzing how the lag and anticipation magnitudes depend on whether the regulator bound to the downstream site is still removed at an appreciable rate (*α*).

We first use singular perturbation theory to reduce the model to a scalar differential equation, and then we analyze that equation.

Again we recall the equations (but now with a time-dependent input *u*):

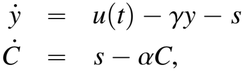

where *s* = *k*_on_*y*(*D*_*T*_ − *C*) − *k*_off_*C*, with *D*_*T*_ = *D* + *C* (a constant). We will focus on the *α* = *γ* case (ii).

#### Slow and fast variables

Observe that neither *y* nor *C* is a slow variable, because the retroactivity term *s*, which is a fast flux, appears in both equations. On the other hand, the *total* regulator *y*_*T*_ *=y +C* (unbound plus bound) is not affected by the binding and unbinding term, because *s* cancels when we add the two equations:

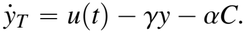

**Fig. S3.**
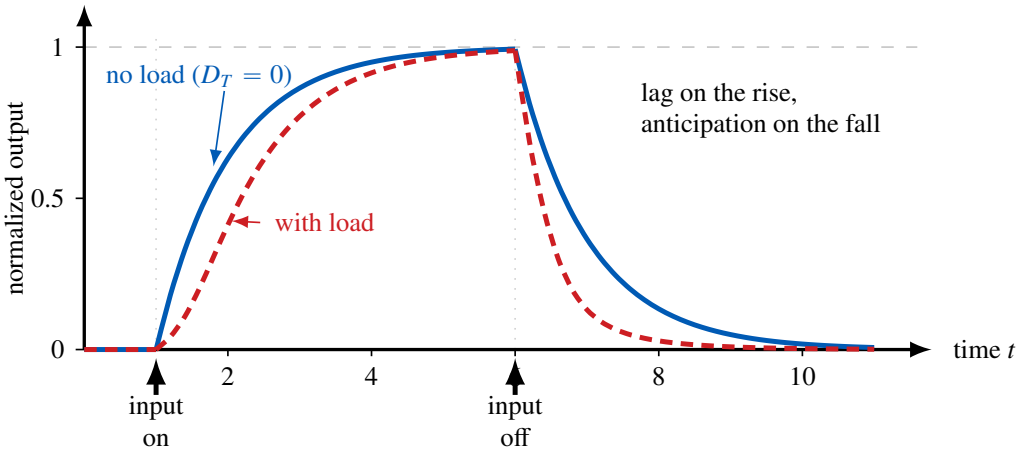
Response to a rectangular input pulse, with and without a downstream load. Both systems start from rest, *y =*0 and *C=* 0. The input is switched on and off at the times marked by the arrows on the time axis. Each trace is normalized by its own plateau value; in absolute terms the loaded output is lower at all times, because its steady state is lower. Loading delays the rise and advances the fall, an asymmetry called a *sign-sensitive delay*. We used the following parameters, with concentrations in units of *K*_*α*_ and rescaled time in units of 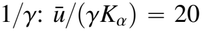, and *D*_*T*_ */K*_*α*_ *=*10. We take *α= γ*, meaning that regulator bound to a downstream site is removed at the same rate as free regulator. The half-maximal times do not depend on *γ* separately. When measuring them to half the asymptotic plateau on the induction phase, and to half the value at input removal on the de-induction phase, in the unloaded case they are (log 2)/*γ* ≈0.69 /*γ* in both phases, whereas in the loaded case they are 1.18/ *γ* on the induction phase and 0.37/ *γ* on the de-induction phase. The same phenomenon is reported in Figures 3 and 4 of (1), where there are two separate simulations with independent time origins and in terms of the reporter rather than the regulator. In that paper, the reporter is repressed by the regulator, so the loaded curve appears above the unloaded one, compared to below in ours.

In the equation for *C*, let us collect the two ways in which the complex is lost (unbinding and removal). Using once again the constant *K*_*α*_*=(k*_off_ + *α*)/*k*_on_ of Section S2, we can write:

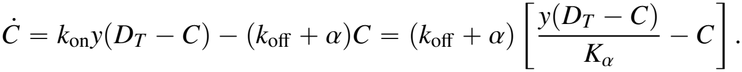

Let us introduce a perturbation parameter:

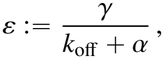

which is small by assumption. Taking now *y*_*T*_ and *C* as state variables, instead of *y* and *C*, and substituting *y* = *y*_*T*_ − *C*, we can rewrite the system in standard singular perturbation form:

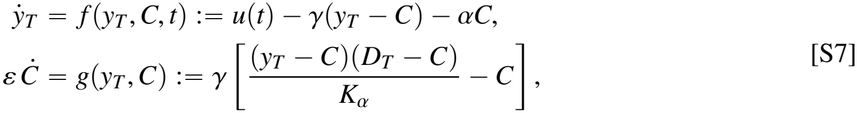

with state space 0 ≤ *C* ≤ min{*y*_*T*_, *D*_*T*_} (this constraint corresponds to asking that *y, D* and *C* are all nonnegative). We let *ε* ⟶ 0 while keeping *K*_*α*_, *D*_*T*_, *γ, α* and *u* fixed, so that *f* and *g* do not depend on *ε*. In this limit both *k*_off_ = *γ*/*ε− α* and *k*_on_*D*_*T*_ = (*D*_*T*_ /*K*_*α*_) *γ*/*ε* are large compared with *γ* and *α*, as assumed.

#### The slow manifold

Setting *ε=* 0 in Eq. S7 gives the algebraic equation *g*(*y*_*T*_, *C*) = 0, that is, *y*(*D*_*T*_ − *C*) = *K*_*α*_*C* with *y* = *y*_*T*_ − *C*, or equivalently

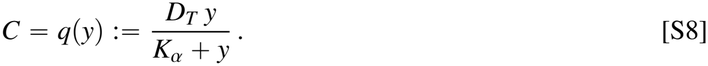

This is the relation between bound and free regulator that holds at the steady states computed in Eq. S1; along the reduced system defined below, it holds at all times. For each *y*_*T*_ ≥0, the equation *g*(*y*_*T*_, *C*) = 0 has exactly one solution *C* = *ϕ*(*y*_*T*_) in the *state space*. To see this, we note that we have a strictly decreasing function *g*(*y*_*T*_,·), with nonnegative and nonpositive values at the endpoints of the interval of definition:

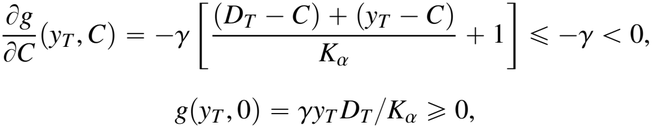

and

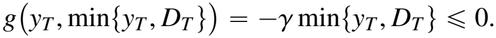

The graph of *ϕ* is the *slow manifold*. The first inequality above shows that the slow manifold is uniformly exponentially attracting for the boundary-layer system *dC*/*dτ* = *g*(*y*_*T*_, *C*), in the fast time *τ* = *t*/*ε* and with *y*_*T*_ frozen. In the original time *t*, the local relaxation rate is |∂*g*/∂*C*|/*ε* = *k*_on_(*D* + *y*) + *k*_off_ + *α* ⩾ *k*_off_ + *α*. Note that, during this fast relaxation, *y*_*T*_ is essentially constant, so that *y* changes by the same amount as *C*, in the opposite direction.

#### On the choice of *K*_***α***_

In Eq. S7 we placed the removal term −*αC* in the fast equation, together with unbinding. One could instead keep it in the slow part, writing

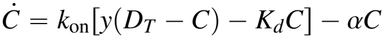

with *K*_*d*_ ≔ *k*_off_/*k*_on_, and let *ε* → 0 with *K*_*d*_ fixed instead of *K*_*α*_. The slow manifold would then be *C* = *D*_*T*_*y*/(*K*_*d*_ + *y*), and everything that follows would also hold with *K*_*d*_ in place of *K*_*α*_. Since *K*_*α*_ − *K*_*d*_ = *α*/*k*_on_ = (*α*/*γ*) *εK*_*α*_, the two reductions differ by *O*(*ε*) (which is the accuracy of the reduction in any case). We used *K*_*α*_ because then the reduced system has exactly the same equilibria as the full system, computed in Section S2.

#### The reduced system

Tikhonov’s theorem (see e.g. Chapter 11 of (3)) then tells us that, on each compact time interval, the solution of Eq. S7 satisfies 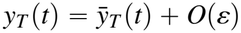, where 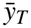 is the solution, with the same initial value, of the *reduced system*

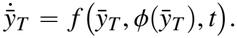

Moreover, 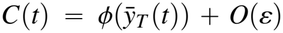 holds except during an initial boundary layer of duration of order *ε*/*γ* = 1/(*k*_off_ + *α*), during which *C* moves to the slow manifold. (In the pulse experiment there is no boundary layer, since the initial state *y* = *C* = 0 lies on the slow manifold because *q*(0) = 0.) Observe also that *u* appears only in the slow equation. Thus switching the input on or off does not move the slow manifold, and the estimates hold over the whole pulse (one applies the theorem on each interval where *u* is constant). Since, for each constant input, the reduced system has a globally exponentially stable equilibrium, these estimates even hold uniformly for all *t* ≥ 0, by the version of Tikhonov’s theorem for the infinite time interval, also in Chapter 11 of (3).

Finally, we write the reduced system in terms of the free regulator *y* = *y*_*T*_ − *C*. Along the slow manifold we have *y*_*T*_ = *y* + *q*(*y*), so 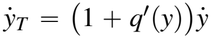, while *f* = *u* − *γy* − *αq*(*y*). We conclude that, up to *O*(*ε*), the free regulator satisfies the following reduced scalar equation:

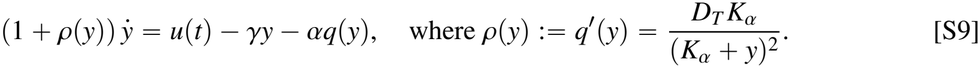

Each identity in what follows is an exact identity for this reduced system, and holds up to *O*(*ε*) for the original system. For notational simplicity, we omit time arguments, but both *C* and *y* are functions of time.

The load *D*_*T*_ acts in two complementary manners: through the *dynamic loading factor* 1 + *ρ*(*y*), which rescales time, and through the term *αq*(*y*), which is only present if *α* ≠ 0, i.e., if bound regulator is not protected from degradation. Observe that 1 + *ρ*(*y*) ≈ 1 whenever *D*_*T*_ is small or if binding is weak (*K*_*α*_ → ∞), and is large for abundant downstream targets *D*_*T*_ which bind tightly (*K*_*α*_ small), which is consistent with the finding in (4).

The above two effects have opposite consequences, which we analyze by comparing Eq. S9 with the respective unloaded (*D*_*T*_ = 0) equation 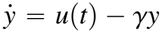 at the same value of *y*, that is for two solutions that have this value at some times. A simple calculation gives:

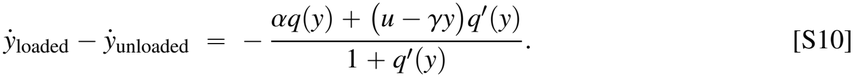

Suppose first that *u*(*t*) > *γy*(*t*) at a given instant; that is, the state is below the steady state level *u*/*γ* that the unloaded system converges to. It follows that both terms in the numerator of Eq. S10 are nonnegative, implying that 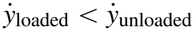 at that state. Therefore, the load strictly reduces the rate of increase, and this happens for every *α. The condition u*(*t*) > *γy*(*t*) *holds along the entire induction transient if using a step input u starting from an equilibrium. This is because the right-hand side u − γy − αq*(*y*) *of the differential equation in Eq*. S9 *is strictly decreasing in y, with a unique zero y*\*, so y increases monotonically from its initial value to y**, and *γy* < *γy*\* ≤ *γy*\* + *αq*(*y*\*) = *u* throughout.* Upon removal of the input, setting *u* = 0, the two terms in the numerator have opposite signs, so the numerator is no longer obviously positive or negative, and its sign depends on parameters and the value of *y*. As the denominator is positive and the fraction is preceded by a minus sign, the loaded derivative is the smaller of the two exactly when the numerator *αq*(*y*) − *γyq*′(*y*) is positive, that is, precisely when:

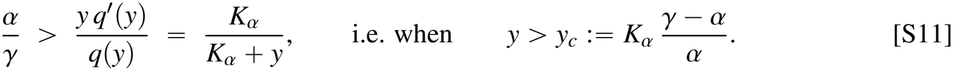

Note that here a smaller derivative means a faster decay, because when *u* = 0 both derivatives are negative at every *y* > 0:

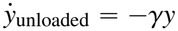

and, by Eq. S9,

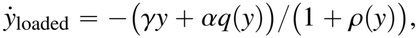

for every *α* ≥ 0. Thus, when the difference in Eq. S10 is negative, which happens exactly when the condition in Eq. S11 holds, we have 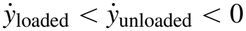, that is, 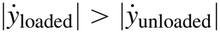; when it is positive, 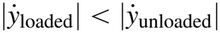, and the loaded system decays more slowly. If *α* = 0 (the protected case), the condition never holds (*y*_*c*_ = ∞), so the decay is slowed down, not just the rise. In the unprotected case *α* = *γ*, it holds for every *y* > 0 (*y*_*c*_ = 0). For partial protection, 0 < *α* < *γ*, the decay is accelerated while *y* > *y*_*c*_, and it is slowed when *y* falls below *y*_*c*_. Mechanistically, when bound regulator is removed at the same rate as free regulator, the complex continually regenerates free binding sites, and those sites keep removing free regulator; this is the content of the term *αq*(*y*).

The identity in Eq. S10 and the condition in Eq. S11 together describe an asymmetry. Loading reduces the rate of every increase, no matter the value of *α*, but it increases the rate of decrease as soon as *y* > *y*_*c*_, and therefore at every *y* > 0 in the unprotected case *α* = *γ*. Since Eq. S9 is scalar, these pointwise comparisons of rates can be reinterpreted in terms of the time needed to transfer between any two levels *y*_2_ < *y*_1_, which, on a phase where the input is held at a constant value *u*, is

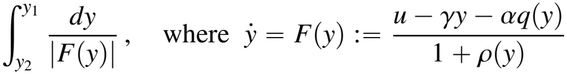

and *F* does not vanish on [*y*_2_, *y*_1_].

To see why this formula holds, let us write *η* for the integration variable, to distinguish it from the solution *y*(*t*). Note first that *F* is continuous on [0, ∞): *q* and *ρ* are rational functions whose denominators *K*_*α*_ + *y* and (*K*_*α*_ + *y*)^2^ are positive there, and the denominator of *F* satisfies 1 + *ρ*(*y*) ≥ 1. Moreover, *F*(*y*) has the sign of its numerator *u* − *γy* − *αq*(*y*), which, as observed above, is strictly decreasing in *y*; its only zero in [0, ∞) is the equilibrium *y*\* (with *y*\* = 0 when *u* = 0). Hence *F* does not vanish on [*y*_2_, *y*_1_] exactly when *y*\* ∉ [*y*_2_, *y*_1_]. This is the case for any two levels reached during the induction transient, since these lie below *y*\* (and there *F* > 0), and for any two levels 0 < *y*_2_ < *y*_1_ after the input is set to zero, since then *y*\* = 0 (and *F* < 0 for all *y* > 0). The same applies to the unloaded system, which is the case *D*_*T*_ = 0; since its equilibrium *u*/*γ* is at least *y*\*, the levels reached by the loaded system during induction also lie below it. Being continuous and without zeros on [*y*_2_, *y*_1_], *F* has a constant sign there, and |*F*| ≥ *m* on [*y*_2_, *y*_1_] for some *m* > 0, because a continuous function attains its minimum on a closed bounded interval.

Consider now the rising case, *F* > 0 on [*y*_2_, *y*_1_], and a solution with *y*(*t*_*a*_) = *y*_2_. As long as *y*(*t*) ∈ [*y*_2_, *y*_1_], we have 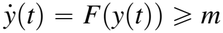, so *y* is strictly increasing, and it reaches *y*_1_ at some time *t*_*b*_ ≤ *t*_*a*_ + (*y*_1_ − *y*_2_)/*m*, with *y*(*t*) ∈ [*y*_2_, *y*_1_] for all *t* ∈ [*t*_*a*_, *t*_*b*_]. On this time interval 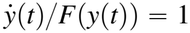, and therefore, with the substitution *η* = *y*(*t*),

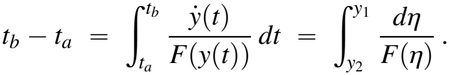

Equivalently, *t* ↦ *y*(*t*) is a strictly increasing bijection from [*t*_*a*_, *t*_*b*_] onto [*y*_2_, *y*_1_], whose inverse *η* ↦ *t*(*η*) has derivative *dt*/*dη* = 1/*F*(*η*), and the formula is obtained by integrating this derivative over [*y*_2_, *y*_1_]; this is the change of variables obtained by inverting *t* ↦ *y*(*t*).

Now for the falling case, *F* < 0 on [*y*_2_, *y*_1_], and the solution moves from *y*(*t*_*a*_) = *y*_1_ down to *y*(*t*_*b*_) = *y*_2_. The same computation as above gives 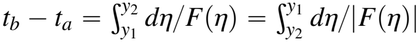, which is what we had claimed.

Interpreted like this, a pointwise smaller rate gives a longer switching time, since the integrand 1/|*F*| is then pointwise larger, and a pointwise larger rate gives a shorter time. Along the induction transient, and for every *α*, the loaded system takes strictly longer to reach any level it attains. In the unprotected case *α* = *γ*, after the input is set to zero, it instead takes strictly less time to fall from a level *y*_1_ to any lower level *y*_2_ > 0. In particular, since the unloaded decay is exponential, and its halving time (log 2)/*γ* does not depend on the level from which it starts, the halving time of the loaded system after input removal is strictly shorter than that of the unloaded system. For *α* = *γ* the loaded steady state is lower than *u*/*γ*, so the estimates for the induction half-time, measured relative to each system’s own asymptotic value, need a separate argument; see (1). This asymmetry is called a *sign-sensitive delay*: the sign of the effect of the load on the speed of response depends on the direction of the input change. The experiments of (1) displayed this sign-sensitive behavior.

### S4 Steady-state retroactivity in covalent modification cycles

We recall that in this system (see Fig. S4 for a molecular picture) the state of the upstream system is *x* = (*z, P, Y, C*_1_, *C*_2_), the output is *y* = *P*\*, the activated substrate, the downstream system has *F* = 0 and 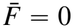, and both *v* and *y*_*D*_ are absent. The input is the production rate *u* of a kinase *z*, and this kinase converts *P* into its *P*\* through the intermediate complex *C*_1_, while a phosphatase *Y* converts *P*\* back to *P* through the complex *C*_2_. A downstream target *D*, in the role of *D*_1_ in system 5, reads the output *P*\* by reversible binding, forming the complex *C*, which is 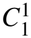 in system 5, and generates a retroactivity flux *s*. In terms of the general form, we have in addition *u*_*D*_ = 0, *δ* = 0, and *μ* = 0. Also, *f* and *g* are implicitly defined. As before, when *α* = 0, *P*\* is protected from degradation due to the binding. The system dynamics take the following form:

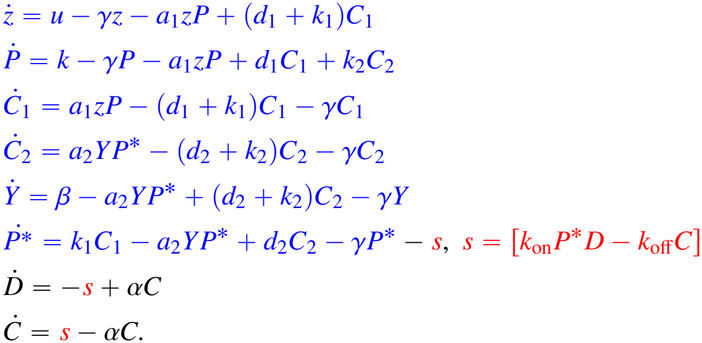

and the corresponding system of chemical reactions is:

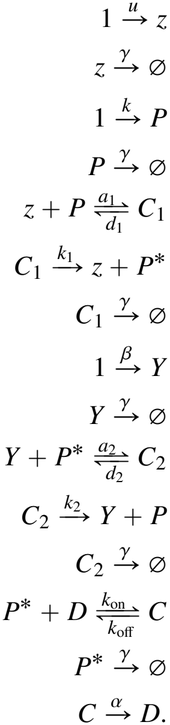

**Fig. S4.**
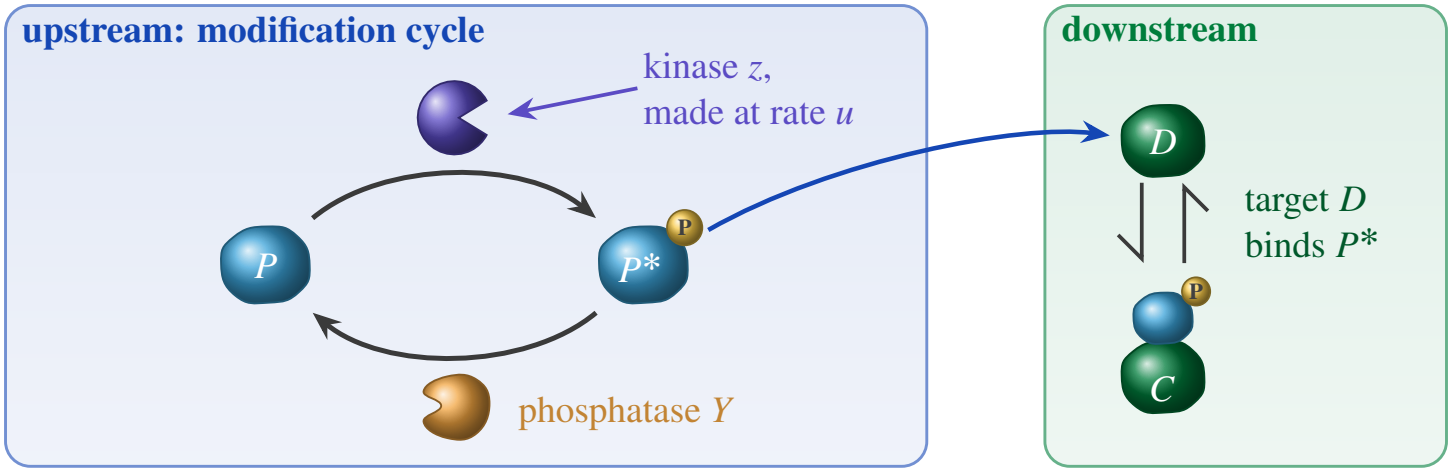
Molecular picture of the covalent modification example of Sections S4 and S5. Left: the kinase *z*, produced at rate *u*, phosphorylates the substrate *P* into *P*\*, and the phosphatase *Y* converts *P*\* back into *P*. Right: the downstream target *D* binds *P*\* reversibly, forming the complex *C*. The blue arrow shows *P*\* binding the target. While *P*\* is bound to the target, it is not part of the upstream cycle: the phosphatase cannot act on it, and it does not count as the upstream output *y* = *P*\*. This removal of *P*\* from the upstream cycle by the downstream target is what creates retroactivity.

We assume that *α* = *γ*, that is, the decay rate of *P*^*\**^ is the same whether it is bound to D or not (no protection). Let *P*_*T*_ *:= P + P*^*^ + *C*_1_ + *C*_2_ + *C*, which can be interpreted as the total amount of *P* (free unphosphorylated, free phosphorylated *P*^*\**^, bound to kinase z, *P*^*^ bound to phosphatase *Y* or to downstream target *D*). Then, since *α* = *γ*, 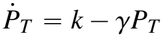, so that *P*_*T*_ = *k*/*γ* at steady state. This is the same value as for the isolated cycle, without the target, in which *P* + *P*^*^ + *C*_1_ + *C*_2_ obeys the same equation: substrate bound to the target is removed at the same rate *γ* as free substrate, so the load does not change the total amount of substrate. (For *α* ≠ *γ* one would have instead 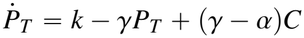.)

At steady state, we also have that *z*_*T*_ := *z* + *C*_1_ satisfies *z*_*T*_ = *u*/*γ* and *Y*_*T*_ := *Y* + *C*_2_ satisfies *Y*_*T*_ = *β*/*γ*. Also *D*_*T*_ := *D* + *C* is constant along solutions.

#### Steady-state response and loss of ultrasensitivity

The phosphorylated substrate is present in three forms: free (*P*^*^), bound to the phosphatase (*C*_2_), and bound to the downstream target (*C*). The equations for these three species are as follows:

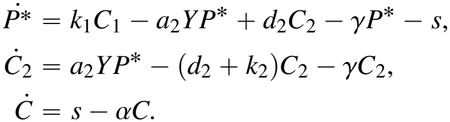

Adding the equations:

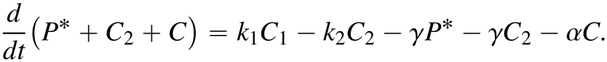

At steady state, the left-hand side is zero, and with *α* = *γ* this gives, at steady state:

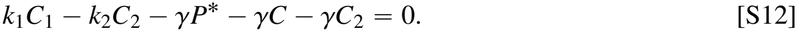

Furthermore, we have the following relations between values at steady state:

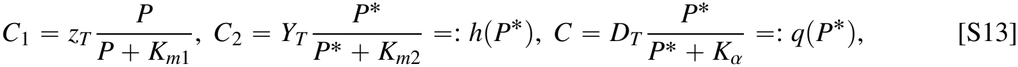

and constants given by

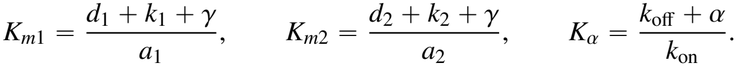

Each of these three relationships is obtained by setting the equation of one complex equal to zero, and using the fact that the enzyme or target in that complex is either free or bound, as follows.

For *C*_1_, at steady state *Ċ*_1_ = 0, that is, *a*_1_*zP* = (*d*_1_ + *k*_1_ + *γ*)*C*_1_. After division by *a*_1_, we have that *zP* = *K*_*m*1_*C*_1_. The kinase is either free or bound in *C*_1_, so *z* = *z*_*T*_ − *C*_1_. Substituting this expression, we obtain:

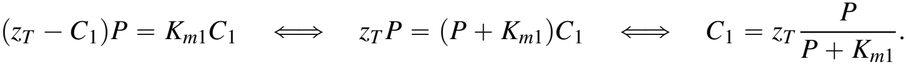

For *C*_2_, proceeding in the same way, *Ċ*_2_ = 0 gives *a*_2_*YP*\* = (*d*_2_ + *k*_2_ + *γ*)*C*_2_, i.e. *YP*\* = *K*_*m*2_*C*_2_. The phosphatase can be either free or bound in *C*_2_, so *Y* = *Y*_*T*_ − *C*_2_; therefore (*Y*_*T*_− *C*_2_)*P*\* = *K*_*m*2_*C*_2_, which in turn gives *C*_2_ = *Y*_*T*_*P*\*/(*P*\* + *K*_*m*2_).

For *C*, we argue as follows: *Ċ* = 0 gives *s* = *αC*, i.e. *k*_on_*P*\* *D* − *k*_off_*C* = *γC* (recall that we have *α* = *γ*). After dividing by *k*_on_, we obtain *P*\* *D* = *K*_*α*_*C*. The target can be either free or be bound, so *D* = *D*_*T*_− *C*. Thus, (*D*_*T*_ − *C*)*P*\* = *K*_*α*_*C*, which gives *C* = *D*_*T*_*P*\*/(*P*\* + *K*_*α*_).

The totals *z*_*T*_ = *z* + *C*_1_, *Y*_*T*_ = *Y* + *C*_2_ and *D*_*T*_ = *D* + *C* that appear in these formulas do not depend on the unknowns *P* and *P*\*. The first two are not constant in time, because the enzymes are produced and decay, but their steady-state values are fixed by the parameters. Indeed, adding the equations for *z* and *C*_1_, the binding and unbinding terms cancel, and so does the catalytic term, since the catalytic step releases the kinase; the result is 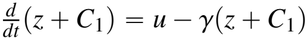, so that *z*_*T*_ = *u*/*γ* at steady state. In the same way, adding the equations for *Y* and *C*_2_ gives 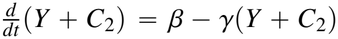, so that *Y*_*T*_ = *β*/*γ* at steady state. Finally, adding the equations for *D* and *C* gives 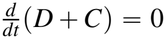 since the target is neither produced nor degraded, *D*_*T*_ is constant in time, equal to its initial value.

Assuming that *z*_*T*_, *Y*_*T*_ ≪ *P*_*T*_, that is, that the amounts of modifying enzymes are much smaller than the total amount of substrate that they modify, we can approximate as follows:

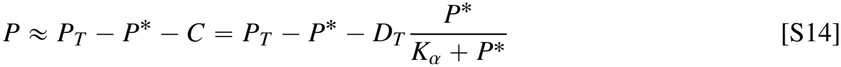

and we will think this as an equality from now on, to simplify the argument; a more systematic analysis could be done keeping the original expression. By substituting this into the expression of *C*_1_ in Eq. S13 and substituting these into Eq. S12, we obtain the following equation, in which the input enters through *z*_*T*_ = *u*/*γ*:

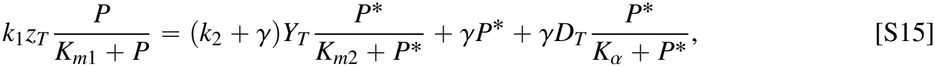

with *P* determined by Eq. S14.

We are interested in analyzing the response of *P*\* (the free activated substrate) as a function of the input *u* (rate of production of the kinase), and in particular its sharpness.

For each *u*, Eq. S15 is a single equation for the unknown *P*\*, and it has exactly one solution with *P* ⩾ 0. Indeed, by Eq. S14, *P* decreases as *P*\* increases, so the left-hand side is strictly decreasing in *P*\*, while the right-hand side is strictly increasing; at *P*\* = 0 the left-hand side is the larger one, and at the value of *P*\* where *P* = 0 the right-hand side is the larger one. Since the left-hand side increases with *u*, the solution *P*\* is an increasing function of *u*. As recalled below, this response is S-shaped when *K*_*mi*_ ≪ *P*_*T*_ and there is no downstream system, *D*_*T*_ = 0. When we add the downstream system, i.e., *D*_*T*_ > 0, the response of *P*\* as a function of the input *u* loses its ultrasensitivity, as discussed in (2, 5). In order to make this statement more precise, we rescale and use the shorthand notations

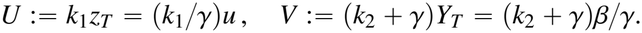

So *V* is a constant that does not depend upon *u*, and *U* is a rescaled version of the input *u*. From now on, we assume that *P*\* ≪ *K*_*α*_. Then *P* ≈ *P*_*T*_ − *P*\*(1 + *λ*), where we may think of *λ* = *D*_*T*_/*K*_*α*_ as the “effective load.” Again replacing approximations by equalities, we can conclude

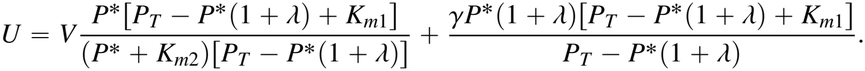

The *response coefficient* is defined as

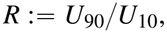

where *U*_*x*_ is the value of *U* where *P*\* reaches *x*% of its maximal value. This maximal value can be shown to be *P*_*T*_/(1 + *λ*) and is approached as *U* → ∞. Indeed, as *P* ≈ *P*_*T*_ − *P*\*(1 + *λ*) must be nonnegative, it follows that *P*\* ⩽ *P*_*T*_/(1 + *λ*); on the other hand, as *U* → ∞ the left-hand side of Eq. S15, *UP*/(*K*_*m*1_ + *P*), must remain equal to the right-hand side, which is bounded, so that *P* → 0. In other words, at large kinase activity essentially all the substrate is phosphorylated, and it is split between free *P*\* and bound *C* ≈ *λP*\* with the ratio 1 : *λ*.

The response coefficient is normally considered as the way to quantify the ultrasensitivity of the response: *R* ≈ 1 for a step-like response, and *R* = 81 for a Michaelis-Menten-like response (2).

Since the equation above gives *U* explicitly as a function of *P*\*, the value *U*_*x*_ is obtained by evaluating it at *P*\* = *x P*_*T*_/(1 + *λ*), where now *x* = 0.1 or *x* = 0.9 denotes a fraction. At this value, *P*_*T*_ − *P*\*(1 + *λ*) = (1 − *x*)*P*_*T*_, and dividing by *P*_*T*_ we obtain, in terms of the normalized quantities 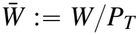,

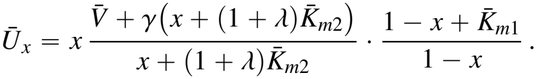

Taking the ratio of the values at *x* = 0.9 and at *x* = 0.1, the factors *x* and 1/(1 − *x*) contribute (0.9/0.1) · (0.9/0.1) = 81, and the remaining factors give the following expression:

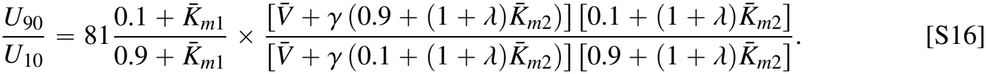

Note that the load enters only through the product 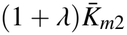. Indeed, as the phosphatase interacts only with free *P*\*, whose maximal value is *P*_*T*_/(1 + *λ*), the load has the same effect as multiplying the phosphatase’s normalized Michaelis constant by 1 + *λ*. When 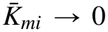 and 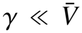, in the limit of saturation of both enzymatic reaction rates, we have that *R* → 1, corresponding to a step-like response. However, even for fixed 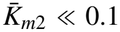 and 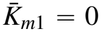, as the load increases, i.e., *λ* → ∞, we have that *R* → 9, which corresponds to a response that is no longer step-wise and is more graded (Fig. 3(b)).

Without the downstream target, that is, for *D*_*T*_ = 0, Eq. S14 gives *P* ≈ *P*_*T*_− *P*\*. If, in addition, dilution is slow compared with the enzymatic turnover, so that *γ* ≪ *k*_2_ and *γP*\* is negligible compared with the dephosphorylation flux *k*_2_*C*_2_, then the terms in *γ* in Eq. S15 can be neglected, and what remains is the familiar Goldbeter–Koshland balance

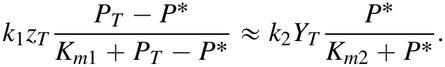

This is the classical model of zero-order ultrasensitivity (6): when *K*_*mi*_ ≪ *P*_*T*_, both enzymes operate near saturation, and *P*\* switches sharply from near 0 to near *P*_*T*_ as *k*_1_*z*_*T*_ crosses *k*_2_*Y*_*T*_, so that the response is S-shaped. Explicitly, the solution of this balance is (see (6)):

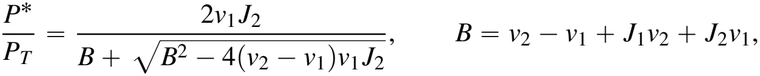

with *v*_1_ = *k*_1_*z*_*T*_ = *k*_1_*u*/*γ, v*_2_ = *k*_2_*Y*_*T*_, *J*_1_ = *K*_*m*1_/*P*_*T*_ and *J*_2_ = *K*_*m*2_/*P*_*T*_. For *J*_1_, *J*_2_ → 0, the expression tends to 0 for *v*_1_ < *v*_2_ and approaches 1 for *v*_1_ > *v*_2_, with a switch at *u* ≈ *γk*_2_*Y*_*T*_/*k*_1_.

#### Response without retroactivity

Without retroactivity, the term −*s* is removed from the equation for *P*\*, and the equations for *D* and *C* are left unchanged. (The downstream system is still driven by *P*\* through *s*, however.) Thus, the upstream equations do notinvolve *D* nor *C*, and they coincide with those of the isolated cycle, i.e. with the equations above for the case in which *D*_*T*_ = 0. The main difference is one of interpretation: *P*_*T*_ = *k*/*γ* is now the steady-state value of *P* + *P*\* + *C*_1_ + *C*_2_, which obeys 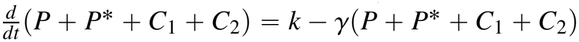 once −*s* is removed, and which does not incoprporate the substrate bound as part of the complex *C*. Therefore, everything derived above for the loaded cycle holds without retroactivity with *D*_*T*_ = 0, that is, with *λ* = 0, whatever the actual amount of target, which is irrelevant. In particular, the steady-state value of *P*\* is an increasing function of *u*, given for slow dilution by the Goldbeter–Koshland function recalled above, and the response coefficient is the value of Eq. S16 at *λ* = 0, which tends to 1 when 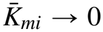 and 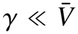. This is the ultrasensitive response that we labeled as “*s* = 0” in the main text Fig. 3(b). Since it does not depend on *D*_*T*_, the loss of ultrasensitivity found above for *D*_*T*_ > 0 is entirely due to retroactivity.

### S5. Dynamic retroactivity in signaling

In this section, we will compare the dynamic behavior of the free phosphorylated substrate *y* = *P*\* in the covalent modification cycle with and without a downstream load. We will also contrast with the similar analysis that was done for transcription in Section S3.

#### S5.1. The reduced equation for *P*\*

We will use the same notations that we used in Section S4. The total amounts of kinase, phosphatase and substrate are *z*_*T*_, *Y*_*T*_ and *P*_*T*_, and the complexes are *C*_1_ (kinase bound to unmodified substrate *P*), *C*_2_ (phosphatase bound to *P*\*), and *C* (*y* = *P*\* bound to the downstream sites *D*). Also like in Section S4, we take here *α* = *γ*. Then the total substrate obeys 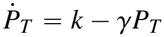 whether or not the load is present, so we may take *P*_*T*_ = *k*/*γ* in both cases. However, we prefer to keep *α* in the formulas, as in Eq. S9, so as to show where the removal of the bound *P*\* (the decay of the complex *C*) enters.

As in the other examples, binding and unbinding are taken to be fast compared with the other reactions, so that the complexes are at their quasi-steady-state values given as in Eq. S13, namely:

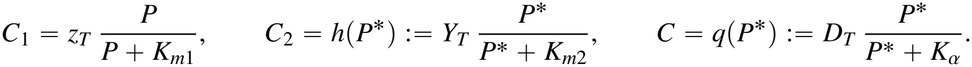

where

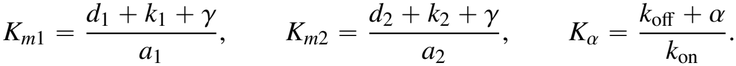

The function *q* plays the same role as in the transcriptional example, Eq. S8. It quantifies the amount of output that is bound to the downstream sites, as a function of the free output *y* = *P*\* (phosphorylated molecules not bound into a complex). The derivative of this function,

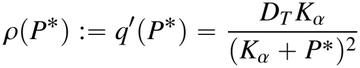

is interpreted as a “loading factor” just as in Eq. S9. Similarly, we think of *h*′(*P*\*) = *Y*_*T*_*K*_*m*2_/(*K*_*m*2_ + *P*\*)^2^ as the marginal change of phosphorylated substrate bound by the phosphatase, in the complex *C*_2_, given a change in free *P*\*.

If free *y* = *P*\* is increased by a small amount Δ*P*\*, the complexes *C*_2_ and *C* will increase by *h*′(*P*\*)Δ*P*\* and *ρ*(*P*\*)Δ*P*\* respectively. This implies that the total phosphorylated protein (free plus bound) must increase by (1 + *h*′(*P*\*) + *ρ*(*P*\*))Δ*P*\*. Equivalently, of any change in the total phosphorylated protein, only a fraction 1/(1 + *h*′(*P*\*) + *ρ*(*P*\*)) appears in free *P*\* and the rest is taken into the complexes. In turn, if free *P*\* falls then the complexes release bound molecules. We say that binding “buffers” *P*\*. Thus, *h*′ measures buffering by the phosphatase, and *ρ* buffering by the downstream sites, like *ρ* did in the transcriptional example.

Under the assumption that *z*_*T*_, *Y*_*T*_ ≪ *P*_*T*_, we have (recall Eq. S14) that the free unmodified substrate is approximated as follows:

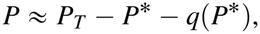

which we take to be an equality from now on. Phosphorylated molecules bound to *D* are part of the total, so, for any given value of *P*\*, the load leaves less free substrate available for the kinase to act upon. Let 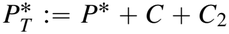 be the total phosphorylated protein: free, bound to *D*, and bound to the phosphatase. Adding the equations for *P*\*, *C* and *C*_2_, the binding and unbinding fluxes cancel each other, so

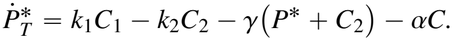

Using that *C* = *q*(*P*\*) and *C*_2_ = *h*(*P*\*), we also have 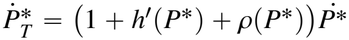. Making one further approximation, using that protein decay is much slower than the enzymatic reactions, the term *γC*_2_ is much smaller than *k*_2_*C*_2_, so we drop it and write

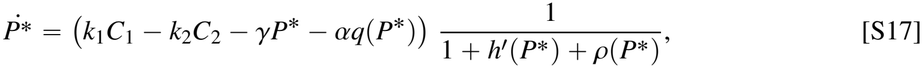

where *C*_1_ and *C*_2_ are as in Eq. S13. Setting the first factor in Eq. S17 to zero gives back the steady-state balance in Eq. S15 of Section S4, except that *k*_2_ + *γ* there is replaced now by *k*_2_; the difference is in the term *γC*_2_ that was neglected above. The first factor is the net rate at which phosphorylated protein is produced: the phosphorylation flux *k*_1_*C*_1_, minus the dephosphorylation flux *k*_2_*C*_2_ and minus the additional terms *γP*\* and *αq*(*P*\*). Note that 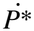 is positive exactly when the phosphorylation flux *k*_1_*C*_1_ is larger than *k*_2_*C*_2_ + *γP*\* + *αq*(*P*\*). The second factor is, as discussed above, the fraction of any change in *P*_*T*_* that appears in free *P*\*; the rest is taken into the complexes *C*_2_ (through *h*′) and, with load, *C* (through *ρ*).

#### S5.2. Comparison with the transcriptional example

Let us carefully compare the dynamics of the output *P*\* in the covalent modification cycle example to the (reduced) dynamics of the output of the transcriptional example. Writing *y* = *P*\*, Eq. S17 is:

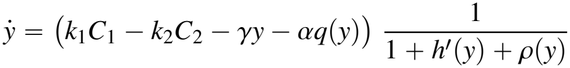

while Eq. S9 is (after dividing by 1 + *ρ*(*y*)):

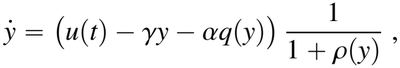

and in both cases 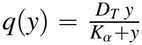 and *ρ*(*y*) = *q*′(*y*). So we have the same general structure of a net production rate multiplied by a factor smaller than one that represents buffering by downstream sites. The differences are as follows:

1. *The driving term*. In the transcriptional example, the driving term is the input *u*(*t*), which represents the rate of production of the transcription factor *y*, and which does not depend on the output *y* nor on the load. In the cycle, by comparison, the driving term is *k*_1_*C*_1_ = *k*_1_*z*_*T*_*P*/(*P* + *K*_*m*1_), which depends on the state through *P* ≈ *P*_*T*_ − *P*\* − *q*(*P*\*), and therefore depends on the load, in the sense that, at the same value of *P*\*, the loaded cycle has less free substrate.
2. *The removal term*. In the transcriptional example, the output *y* can be removed by degradation and dilution, which are represented by the small linear term *γy*. In contrast, in the enzymatic cycle, the removal is dominated by the enzymatic flux *k*_2_*C*_2_ = *k*_2_*h*(*P*\*), which is fast (and also saturates).
3. *The buffering factor*. In the cycle, the second factor contains *h*′(*P*\*). This represents the fact that the phosphatase can bind to *P*\* even if there is no load. The added contribution of the load depends on the size of *ρ* compared with the magnitude of 1 + *h*′. The buffering by the phosphatase is strongest when the phosphatase is far from saturation (*P*\* ≪ *K*_*m*2_, where *h*′ ≈ *Y*_*T*_/*K*_*m*2_) and it is weak when it is saturated (*P*\* ≫ *K*_*m*2_). Thus, in the ultrasensitive regime, where the phosphatase is saturated over most of the range of *P*\*, *h*′ is small, and the buffering by the downstream sites dominates the second factor.

In the transcriptional example the load changes only the term *αq*(*y*) and the buffering factor, which led to the rate difference in Eq. S10 and to the conclusions of Section S3. In the enzymatic cycle, the load also changes the driving term.

#### S5.3. Loaded and unloaded cycles at the same state

The unloaded cycle is the same system with *D*_*T*_= 0, so that *g* ≡ 0 and *ρ* ≡ 0 in that case. The kinase total obeys *ż*_*T*_ = *u* − *γz*_*T*_, the phosphatase total *Y*_*T*_ is constant, and *P*_*T*_ is the same constant in both the loaded and the unloaded (no retroactivity) cycles. None of these depends on the load. Hence, at any time, both cycles see the same *z*_*T*_ (*t*), *Y*_*T*_ and *P*_*T*_, and we may compare the right-hand sides of Eq. S17 at the same times and at the same values of *P*\*. Write respectively

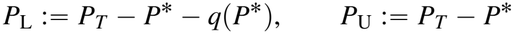

for the free substrate with and without load, and

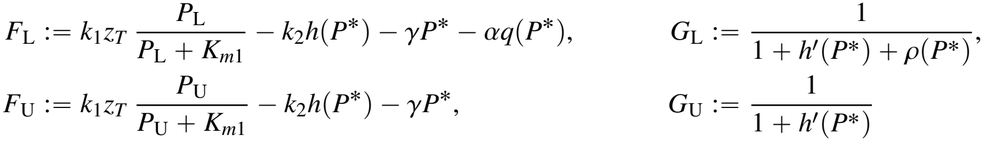

for the first and second factors. So 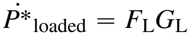 and 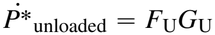.

##### The first factor is smaller with load

The terms *k*_2_*h*(*P*\*) and *γP*\* are the same in both systems. Using 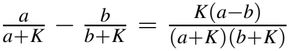 with *a* = *P*_U_, *b* = *P*_L_ and *a* − *b* = *q*(*P*\*), we obtain

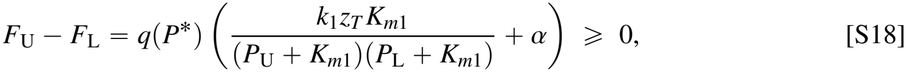

and we have a strict inequality when *D*_*T*_ > 0 and *P*\* > 0. The first term represents depletion of free substrate, in the sense that part of the substrate is sequestered by the downstream sites as bound *P*\*, so the kinase has less substrate to phosphorylate. The second term is the degradation of bound *P*\*, and it is not present if there is no load.

*The second factor is smaller with load*. Since *ρ*(*P*\*) > 0,

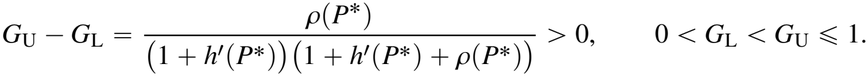

This process is the buffering by downstream sites: with load, a smaller fraction of any change in the total phosphorylated protein appears in free *P*\*.

Combining the two factors,

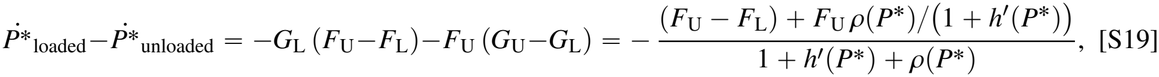

which is the analogue of Eq. S10. Without substrate depletion and without phosphatase buffering (*h*′ = 0), the numerator would be *αq* + *F*_U_*ρ*, with the unloaded net rate *F*_U_ playing the role of *u* − *γy*.

#### S5.4. Rising phase

Let us think of a scenario in which, at a given time, and a given level *P*\*, the unloaded cycle is not decreasing, i.e. *F*_U_ ⩾ 0. In this circumstance, both of the terms in the numerator of Eq. S19 are nonnegative, and the first one is positive when *D*_*T*_ > 0, so that we have:

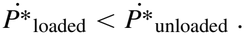

Thus, at every level the loaded *P*\* increases more slowly: the kinase has less free substrate to act on (smaller first factor), and more of the newly phosphorylated protein is taken into the complexes, which now include, in addition to *C*_2_, the complexes *C* with the downstream sites (smaller second factor). We conclude that if both cycles start from rest and are driven by the same input, then the loaded *P*\*(*t*) stays below the unloaded one for as long as the unloaded *P*\*(*t*) is nondecreasing: at an instant where the two values were equal, the loaded one would be rising slower, so it cannot overtake the unloaded one. So the rise is delayed, as in the transcriptional example.

#### S5.5. Falling phase

Suppose now that *F*_U_ < 0, as after a reduction of the kinase input. Now the two terms in the numerator of Eq. S19 have opposite signs and so they have competing effects. The term *F*_U_ − *F*_L_, from substrate depletion and from the loss of bound *P*\*, makes the loaded *P*\* fall faster. On the other hand, the term *F*_U_*ρ*/(1 + *h*′), which is now negative, makes it fall slower, because the bound *P*\* is released as the free level drops and partly replenishes it. The loaded cycle falls faster at a given level exactly when:

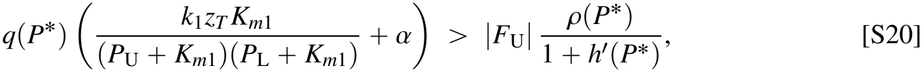

and falls more slowly when the inequality is reversed. This is the analogue of Eq. S11: like there, a large *α* induces a faster fall, but there are two differences. First, substrate depletion also induces a faster decrease, so long as the kinase is still active (i.e., *z*_*T*_ > 0). Second, |*F*_U_| includes the enzymatic flux *k*_2_*h*(*P*\*), which is typically much larger than *γP*\*. This strengthens the buffering term on the right. So, in contrast to the transcriptional example with *α* = *γ*, where the loaded system always falls faster at a given level, the loaded cycle may fall more slowly. Which effect dominates depends on the enzyme regime.

#### S5.6. Response times

The comparisons above were made at equal values of *P*\*. Experiments, and Fig. S3 for the transcriptional example, instead compare responses normalized by their own steady-state levels, and the load lowers and reshapes the steady-state response of the cycle (Section S4). Normalized rise and decay times therefore depend both on the rates as compared above, and on the steady-state levels. Depending on the enzyme regime, the load can shorten or can lengthen them, as observed in a reconstituted cycle (7). Finally, when the cycle is much faster than the variations of its input, a singular perturbation (time-scale separation) argument tells us that *P*\* remains close to its quasi-steady state, and therefore the load acts on the dynamics mainly through the steady-state characteristic. This latter fact is the basis of the mechanism of insulation by phosphorylation cycles (Section S6).

### S6. More details on insulation by phosphorylation cycles

Phosphorylation reactions, being enzymatic reactions, evolve on much faster timescales than protein decay driven by degradation or dilution, so we will assume in this section that *k*_1_, *k*_2_ ≫ *γ*.

We introduce the nondimensional quantities *ε* := *γ*/*k*_2_ ≪ 1 and *η* := *k*_1_/*k*_2_. With these notations, the dynamics of *P*\* in Eq. S17 can be written as follows:

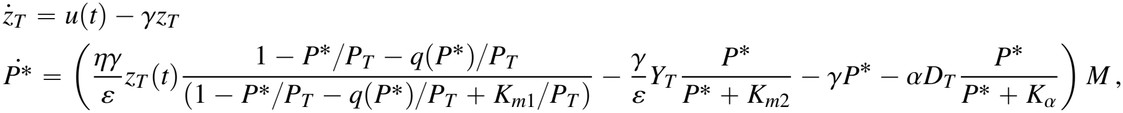

where

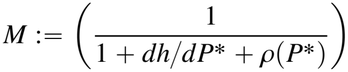

(with *Y*_*T*_ = *β*/*γ*) which when *P*_*T*_ ≫ *D*_*T*_ is well approximated by

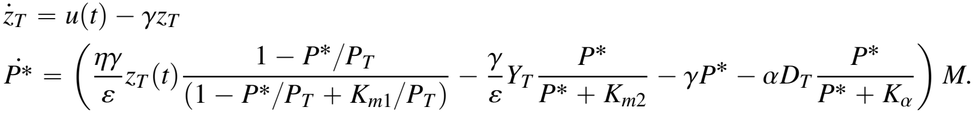

Now, multiplying both sides by *ε* brings the system to standard singular perturbation form:

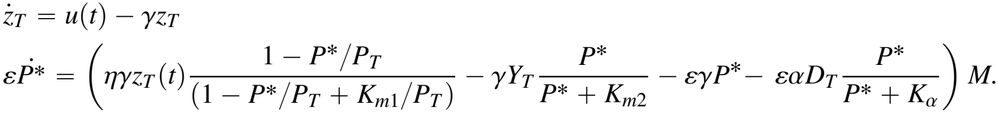

We next sketch, using singular perturbation theory, that this system of two equations reduces to a one-dimensional equation when *ε* ≪ 1. In order to show this, we will prove that the slow manifold is globally asymptotically stable, for any fixed value of *z*_*T*_. Let us set *ε* = 0 in the *P*\* equation, and disregard for now the term *M*, which is everywhere positive, so that we end up with the following right-hand side:

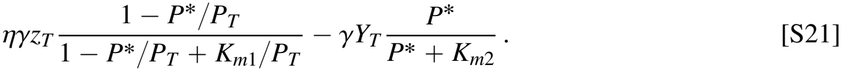

This expression is decreasing on *P*\*. This is because the first term is decreasing on *P*\*, and the second one increases and hence the negative sign makes it decrease. The expression is positive at *P*\* = 0 and negative at the largest attainable *P*\* = *P*_*T*_, so we conclude that the expression is positive for *P*\* until a unique zero *H*(*z*_*T*_), and negative after that, and this sign doesn’t change when we bring back the positive ignored term *M*.

Let us write *G*(*z*_*T*_, *P*\*) for the expression in Eq. S21. In the fast time *τ* = *t*/*ε*, and with *z*_*T*_ frozen, the boundary-layer system is *dP*\*/d*τ* = *M*(*P*\*) *G*(*z*_*T*_, *P*\*), so the argument above shows that *H*(*z*_*T*_) is its unique equilibrium, and that this equilibrium is globally asymptotically stable. The graph of *H* is the slow manifold. Note that *H* does not depend on *D*_*T*_: it is the same function as for the isolated system, *D*_*T*_ = 0.

#### The reduced system

Setting *P*\* = *H*(*z*_*T*_), we obtain the reduced system

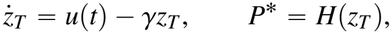

which is one-dimensional. The equation for *z*_*T*_ does not involve *P*\*, so it is exact, and it is the same with and without the load. As in Section S3, we let *ε* → 0 with *η* and all the other constants fixed. Tikhonov’s theorem (Chapter 11 of (3)) then tells us that *P*\*(*t*) = *H*(*z*_*T*_(*t*)) + *O*(*ε*), except during an initial boundary layer, in which *P*\* moves to the slow manifold. In this example, the conclusion can be checked directly, with explicit constants, as follows. First, the interval 0 ⩽ *P*\* ⩽ *P*_*T*_ is forward invariant, because the right-hand side of the equation for *P*\* is nonnegative at *P*\* = 0 and negative at *P*\* = *P*_*T*_. On this interval,

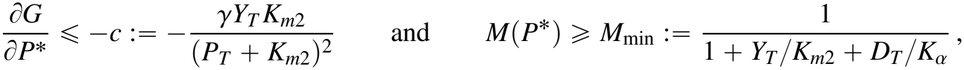

since the first term of *G* is nonincreasing in *P*\*, *h*′(*P*\*) ⩽ *Y*_*T*_/*K*_*m*2_, and *ρ*(*P*\*) ⩽ *D*_*T*_/*K*_*α*_. Let *e*(*t*) := *P*\*(*t*) − *H*(*z*_*T*_(*t*)) be the deviation from the slow manifold. Since *G*(*z*_*T*_, *H*(*z*_*T*_)) = 0, the mean value theorem gives *G*(*z*_*T*_, *P*\*) = −*c*(*t*) *e*(*t*) for some *c*(*t*) ⩾ *c*, and therefore

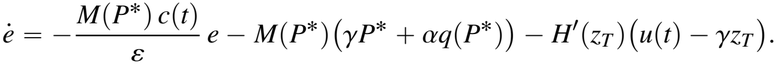

When the input is bounded, the last two terms are bounded in absolute value, along solutions, by a constant *b* that does not depend on *ε*; note that 0 ⩽ *H*′(*z*_*T*_) ⩽ *ηγ*/*c*, by implicit differentiation of *G*(*z*_*T*_, *H*(*z*_*T*_)) = 0. It follows that, for all *t* ⩾ 0,

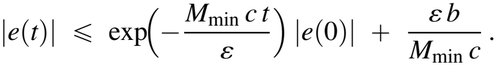

The first term is the boundary layer, which lasts a time of order *ε* /(*M*_min_*c*). This term is not there in the special case that the initial state is already in the slow manifold (for example at rest, *z*_*T*_ = *P*\* = 0, since *H*(0) = 0). After the boundary layer, *P*\*(*t*) = *H*(*z*_*T*_(*t*)) + *O*(*ε*), uniformly for all *t* ⩾ 0. Note that *z*_*T*_(*t*), the input of the cycle, changes on the slow time scale 1/*γ* even when *u* is switched on or off abruptly, which is what allows *P*\* to follow *H*(*z*_*T*_(*t*)).

#### Insulation

The same argument applies to the isolated cycle, *D*_*T*_ = 0, for which *M* = 1/(1 + *h*′), the term *αq* is absent, and *P* = *P*_*T*_ − *P*\* holds without the approximation *D*_*T*_ ≪ *P*_*T*_. It gives 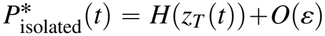, with the same function *H* and the same *z*_*T*_(*t*). Therefore, after the boundary layer,

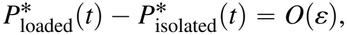

up to the error of the approximation *P* ≈ *P*_*T*_ − *P*\* for the loaded cycle, which is small when *D*_*T*_ ≪ *P*_*T*_, since *q*(*P*\*) ⩽ *D*_*T*_. This is the precise sense in which the cycle insulates its output from the load. The two requirements play different roles: time-scale separation, *ε* ≪ 1, serves to remove the dynamic effects of the load, which enter only through the factor *M* and the term *αq*(*P*\*), because the latter is multiplied by *ε* in the singular perturbation form, and *M* multiplies the whole right-hand side, and thus neither one of them affects the slow manifold. The condition *D*_*T*_ ≪ *P*_*T*_, on the other hand, removes the static effect of the load, the depletion of free substrate. Without this condition, the free substrate would be *P* ≈ *P*_*T*_ − *P*\* − *q*(*P*\*), and the slow manifold, given by the zero of the corresponding expression, would depend on *D*_*T*_, as did the steady state in Section S4.

Note that, although the load does not modify the slow manifold, it does slow down the approach to this manifold. Near the slow manifold, the rate of convergence is *M*(*P*\*) |∂*G*/∂*P*\*|/*ε*, which is the rate for the isolated cycle multiplied by (1 + *h*′)/(1 + *h*′ + *ρ*) ⩾ 1/(1 + *λ*), where *λ* = *D*_*T*_/*K*_*α*_ is the effective load of Section S4. Correspondingly, the constant 1/*M*_min_ in the estimate above grows linearly with *λ*. Thus, the larger the load, the faster the cycle must be: for the same accuracy, *ε* must be smaller by a factor of up to about 1 + *λ*. Note also that the retroactivity flux *s* is not necessarily small. Since *C* = *q*(*P*\*), we have 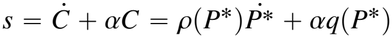, which has order 1/*ε* during the boundary layer, and has order 1 after it. Its dynamic effect on *P*\* is nevertheless of order *ε*, because the enzymatic fluxes *k*_1_*C*_1_ and *k*_2_*C*_2_ (both of which have order 1/*ε*) readjust to compensate.

### S7. Analysis of competitive binding model

For clarity, in this SI we use the more illustrative notations *y*_*A*_ and *y*_*R*_ in place of *y*_1_ and *y*_2_ respectively in the main text.

The constitutive equations are:

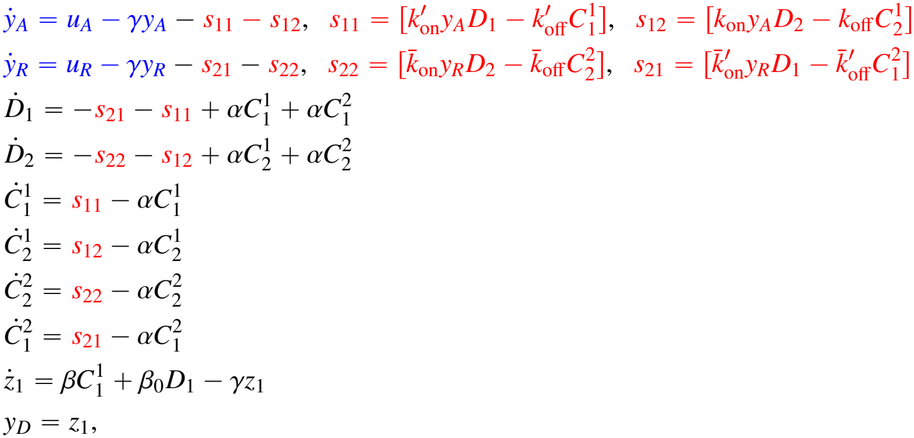

in which 0 < *β*_0_ < *β* is the basal expression rate constant. Referring to the general system 5, *s*_*ijk*_ = 0, and *v* = *z*_1_, so that 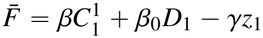, and *μ* = 0. Also, *u*_*D,i*_ = 0, *F* = 0, and *δ* = 0. The corresponding chemical reactions are given by:

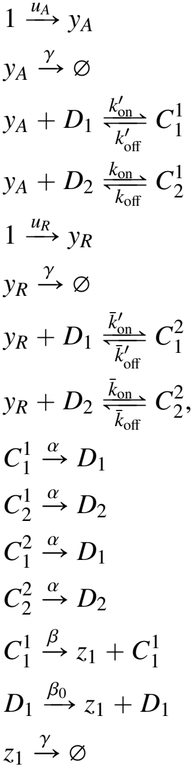

in which we will assume that *α* = *γ*, that is, the proteins decay at the same rate whether bound or not to the downstream sites. This assumption is important, because when bound regulators are protected from degradation (i.e., *α* = 0), the equations for the complexes become 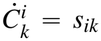, so all net binding fluxes *s*_*ik*_ vanish at steady state. This implies *y*_*A*_ = *u*_*A*_/*γ* and *y*_*R*_ = *u*_*R*_/*γ*, which happens regardless of the presence of decoys, and thus *z*_1_ increases with *u*_*A*_, just as would happen in the protected case of Section 3. Since *y*_*A*_ is a transcriptional activator of *z*_1_, the production rate of *z*_1_ is increasing with 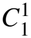, which is the complex of *y*_*A*_ with the DNA *D*_1_ expressing *z*_1_. One would thus expect that as *u*_*A*_, the production rate of *y*_*A*_, is increased, the level of *z*_1_ will increase. However, this is not necessarily the case, due to the retroactivity terms. We discuss that phenomenon next.

#### Steady states of the complexes

We start by adding the equations for *D*_1_, 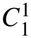 and 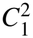 as well as those for *D*_2_, 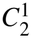 and 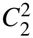. This gives the DNA conservation laws 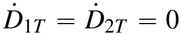, where the constants 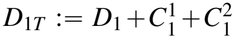 and 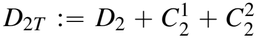 are respectively the total amounts of target and decoy sites. At a steady state, 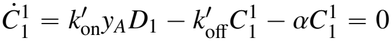allows us to eliminate 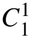 as follows:

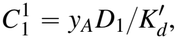

where 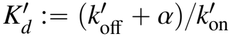. Setting to zero the rates of change of 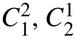 and 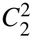 gives three more equations:

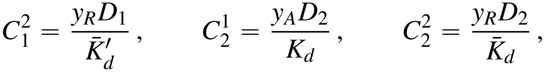

where 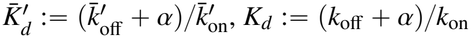 and 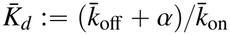. We substitute these expressions into the conservation laws to get 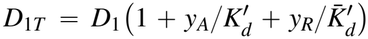 and 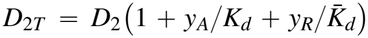.

Solving these expressions for *D*_1_ and *D*_2_, and substituting into the eliminated variables, we end up with:

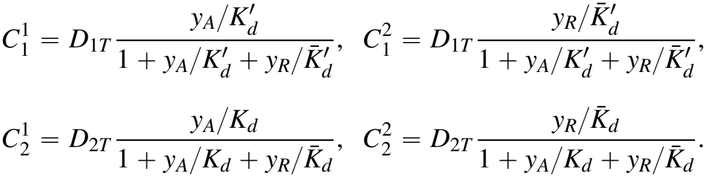

The steady state equation 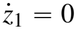 gives us 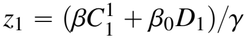. Let us define, for any nonnegative *a, r*:

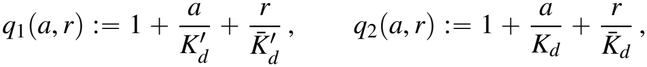

and let us consider the following function of two nonnegative variables (*a, r*):

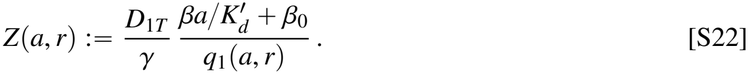

The above form of *z*_1_ can then be summarized by *z*_1_ = Z(y_A_, *y*_*R*_).

Differentiating Eq. S22, with respect to each argument, we have the following sign-definiteness properties:

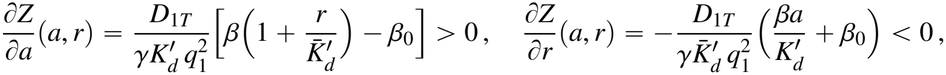

where we omitted arguments and wrote *q*_1_ instead of *q*_1_ (*a, r*), and where the first inequality used that *β* > *β*_0_. These signs are simply a reflection of the fact that *A* is an activator of *z*_1_ and *R* a repressor. If it were the case that the steady-state value of one regulator could be changed while keeping the other one unchanged, then *z*_1_ would increase with *y*_*A*_ and decrease with *y*_*R*_. In turn, and given that *u*_*A*_ is the production rate of *A*, one might then expect *z*_1_ to increase with *u*_*A*_. However, *the steady-state values of y*_*A*_ *and y*_*R*_ *cannot be changed independently*, because the retroactivity terms *s*_*ik*_ make the two regulators compete for the same sites; changing *u*_*A*_ then changes both regulators. We make this precise next.

#### The steady-state free regulators

Let us denote 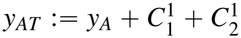 and 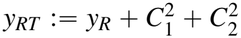, which are the total amounts of activator and of repressor, respectively, in any form (free, or bound to promoters). Adding the equations for *y*_*A*_, 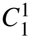 and 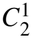, and using *α* = *γ*, gives 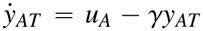; similarly, 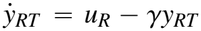. Hence *y*_*AT*_ = *u*_*A*_/*γ* and *y*_*RT*_ = *u*_*R*_/*γ* at steady state. Define these two functions of *a, r* ⩾ 0:

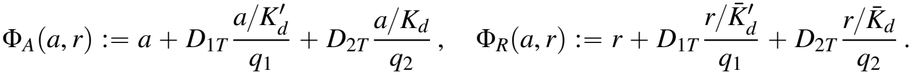

where *q*_1_ and *q*_2_ are evaluated at (*a, r*). Substituting the expressions for the complexes, we know that the steady-state free amounts (*y*_*A*_, *y*_*R*_) are the solutions of the following system of two equations in two unknowns:

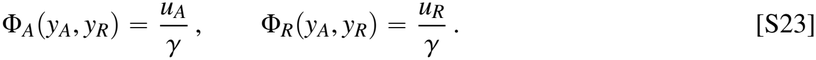

Conversely, each solution of Eq. S23, together with the formulas above for the complexes, *D*_1_, *D*_2_ and *z*_1_, gives a steady state.

We next consider the Jacobian matrix *J* of Φ = (Φ_*A*_, Φ_*R*_). The entries of *J* are:

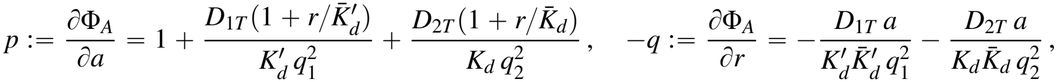

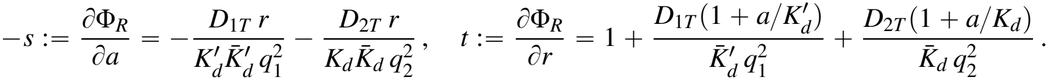

Note that *p, t* > 0, *q, s* ⩾ 0, and

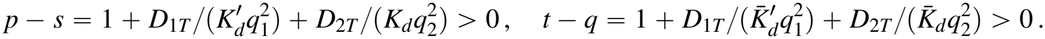

We conclude that det *J* = *pt* − *qs* > 0.

As Φ_*R*_ (*a, r*) − *r* is the amount of bound repressor when the free amounts are *a* and *r* (so that, at a steady state, Φ_*R*_ (*y*_*A*_, *y*_*R*_) − *y*_*R*_ = *y*_*R,T*_ − *y*_*R*_) the inequality *∂*Φ_*R*_ */∂a* ⩽ 0 translates into saying that, for any given fixed amount of free repressor, more free activator leads to less bound repressor, meaning that the activator displaces the repressor from the binding sites, and a similar interpretation applies to *∂*Φ_*A*_ */∂r* ⩽ 0.

#### Existence and uniqueness of the steady state (solutions of Eq. S23)

Let us fix *u*_*R*_ > 0. For each *a* ⩾ 0, the function *r* ↦ Φ_*R*_(*a, r*) has a root at *r* = 0, is strictly increasing on *r* (because we showed *∂*Φ_*R*_/*∂r* ⩾ 1), and tends to infinity as *r* → ∞ (because Φ_*R*_(*a, r*) ⩾ *r*). Hence there is a unique *ρ*(*a*) ⩾ 0 such that Φ_*R*_(*a, ρ*(*a*)) = *u*_*R*_/*γ*. Moreover, applying the Implicit Function Theorem, we know that the function *ρ* is continuously differentiable, and its derivative is

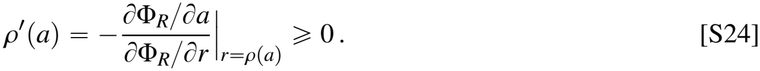

Now consider the corresponding function for *A*, evaluated along these roots: *ϕ*(*a*) := Φ_*A*_(*a, ρ*(*a*)). We have that *ϕ*(0) = 0, *ϕ*(*a*) ⩾ *a*, and (with every partial derivative evaluated at (*a, ρ*(*a*))):

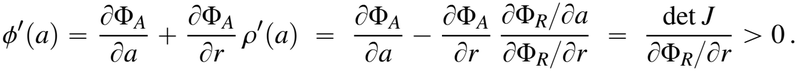

We therefore conclude that *ϕ* is a strictly increasing bijection [0, ∞) → [0, ∞).

Moreover, the above constructions show that, for each pair of inputs (*u*_*A*_, *u*_*R*_), Eq. S23 has a unique solution, given by *y*_*A*_ = *ϕ*^−1^(*u*_*A*_/*γ*) and *y*_*R*_ = *ρ*(*y*_*A*_), which we denote by 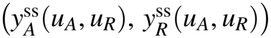. Observe that, since *ϕ* is strictly increasing, its inverse also is, and thus we have that more activator input always results in more free activator, i.e. 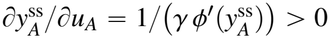.

Putting it all together, we have arrived at an explicit formula for the steady-state output as a function of the inputs:

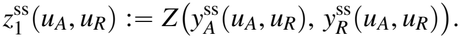

#### Paradoxical behavior in the response to the activator input: when is 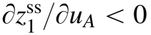?

From now on, we keep *u*_*R*_ fixed and consider the function of one variable *G*(*a*) := *Z*(*a, ρ*(*a*)). This represents the steady state output under the fixed value *u*_*R*_ when the free activator is *a*: since 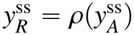, we have 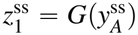. The chain rule gives:

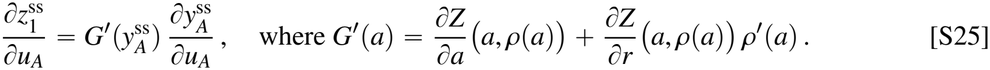

Since (as remarked earlier) 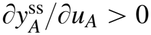, the steady-state output decreases with *u*_*A*_ if and only if 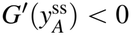. In the expression for *G*^*’*^, the first term is positive (activation), and the second is nonpositive (more free activator implies also more free repressor, *ρ*^*’*^ ⩾ 0, which represses). The sign of the response, therefore, is determined by the balance between these two terms.

**Fig. S5.**
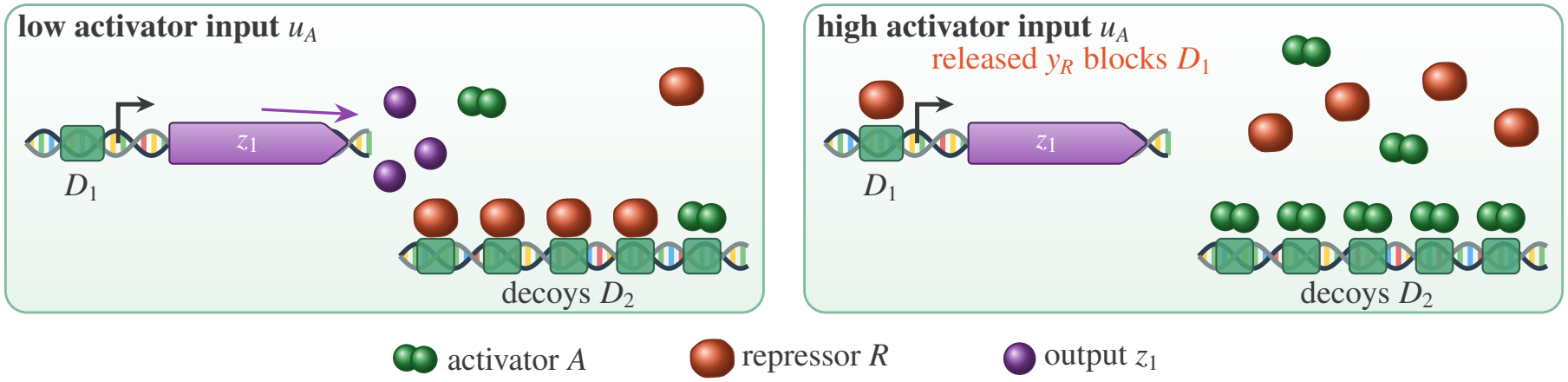
Molecular picture of the paradoxical regulation in the competitive binding example of Section S7 (compare Fig. 4(c)). The activator *A* and the repressor *R* both bind the decoy sites *D*_2_ and the target *D*_1_, which drives the expression of *z*_1_. Left: at low activator input *u*_*A*_, most of the repressor is held on the decoys, the target is free of repressor, and *z*_1_ is expressed. Right: at high *u*_*A*_, the activator displaces the repressor from the decoys, and the released repressor binds *D*_1_ and blocks the expression of *z*_1_. When Eq. S26 holds, raising the activator input thus lowers the output, 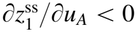.

Computing the partial derivatives of *Z*, we have that Eq. S25 is, more explicitly (with *q*_1_ and *q*_2_ now evaluated at (*a, ρ*(*a*)), here and in the formula for *ρ*^*’*^ (*a*) below),

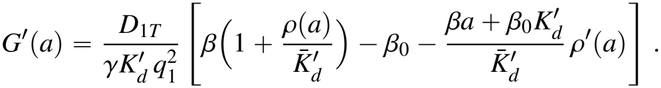

So, 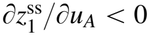, which is equivalent to 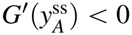, holds if and only if

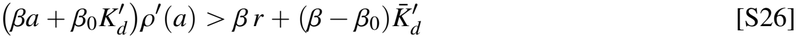

at 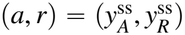. By Eq. S24 and the formulas for the partial derivatives of Φ_*R*_,

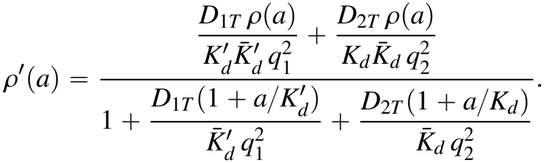

The two terms in the numerator correspond to repressor released from the target sites and repressor released from the decoys (Fig. S5).

#### Note that the decoys are necessary

Indeed, if *D*_2*T*_ = 0, then Eq. S26 never holds, because in that case, writing *r* = *ρ*(*a*) and 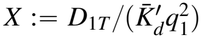, we have 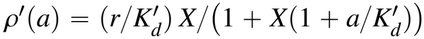, so, using *β*_0_ < *β*, the left-hand side of Eq. S26 satisfies

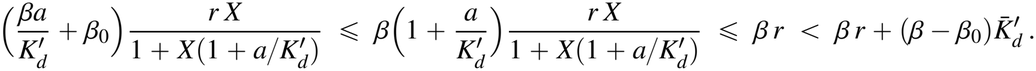

This means that competition for the target sites alone cannot reverse the response. We need that the repressor be released from a separate pool of sites.

#### With decoys, weak binding of the activator to the target produces the reversal

Suppose now that *D*_2*T*_ > 0 and *u*_*R*_ > 0. We will show that Eq. S26 holds when 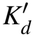 is large enough, giving the paradoxical behavior. We will show this by bounding the right-hand side of Eq. S26 from above by a constant *M*, and its left-hand side from below by 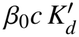, where *M* and *c* do not depend on 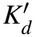.

Let 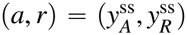, so that *r* = *ρ*(*a*). Since Φ_*A*_(*a, r*) ⩾ *a* and Φ_*R*_(*a, r*) ⩾ *r*, we have that *a* ⩽ *u*_*A*_/*γ* and *r* ⩽ *u*_*R*_/*γ*. Therefore, the right-hand side of Eq. S26 is upper bounded by

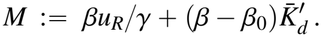

On the other hand, since 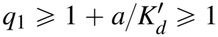 and *q*_2_ ⩾ 1 + *a*/*K*_*d*_ ⩾ 1, we have 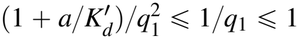 and 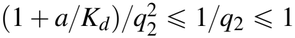, so the denominator in the formula for *ρ*^*’*^ (*a*) given above is upper bounded by

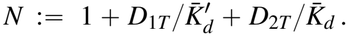

Similarly, *u*_*R*_/*γ* = Φ_*R*_(*a, r*) ⩽ *rN*, i.e. *r* ⩾ *u*_*R*_/(*γN*). Finally, since *a* ⩽ *u*_*A*_/*γ* and *r* ⩽ *u*_*R*_/*γ*,

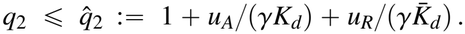

Keeping only the decoy term in the numerator of *ρ*^*’*^(*a*), we obtain this lower bound on *ρ*^*’*^(*a*):

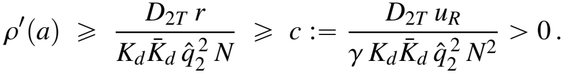

In summary, dropping the nonnegative term *βa ρ*^*’*^(*a*), the left-hand side of Eq. S26 is lower bounded by 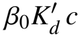. Since *M* and *c* do not depend on 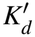, Eq. S26 holds whenever 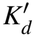 is sufficiently large, namely

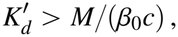

as we wanted to establish.

In summary, the reversal occurs when the dissociation constant 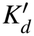 of the activator binding to the target is sufficiently large, as also shown in (8). In that regime, the activator activates *z*_1_ only weakly, and its main effect is to release repressor from the decoys. This is illustrated in Fig. 4(c).

We remark that, if there is no retroactivity, then no paradoxical effect arises: an activator always activates. Indeed, in the no-retroactivity system in which the terms *s*_*ik*_ are removed from the equations for *y*_*A*_ and *y*_*R*_, these equations become 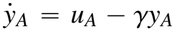 and 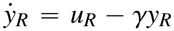, so that *y*_*A*_ = *u*_*A*_ */γ* and *y*_*R*_ = *u*_*R*_ */γ* at steady state. The complexes, and hence *z*_1_, are still given by the formulas above, so the steady-state output is *Z*(*u*_*A*_/*γ, u*_*R*_/*γ*), and this is increasing in *u*_*A*_, because *∂Z*/*∂a* > 0.

### S8. Analysis of resource sharing model

The equations are as follows:

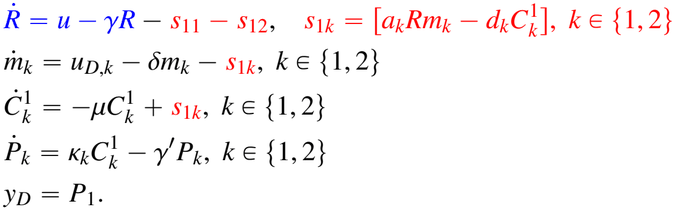

Here, we have that *v*_*k*_ = *P*_*k*_, 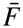 is implicitly defined, *F* = 0, and *α* = 0. In this system, *γ* is the decay rate constant of the ribosomes. Ribosomes are stable, so *γ* is the dilution rate due to cell growth. Free mRNA is diluted at this same rate and, in addition, is actively degraded, so its decay rate constant *δ* is the sum of *γ* and a degradation rate constant, and thus *γ* < *δ*. We also assume that *µ* = *γ*, to model that, when the mRNA is bound to ribosomes, its degradation rate is negligible. (I.e., mRNA is protected from degradation when bound to ribosomes, a phenomenon called “ribosome shielding” or “translational protection” (9).)

When *µ* = *γ*, the steady states are obtained as follows. Setting 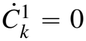 gives 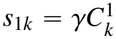, that is, 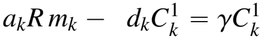, and therefore

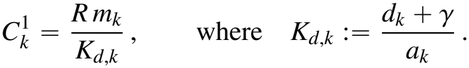

Setting 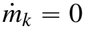 and using 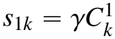 gives 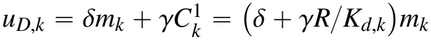, so that

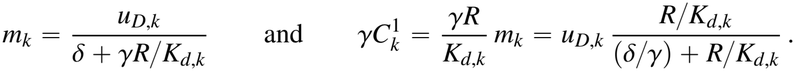

Setting 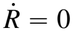 and using again 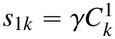 gives

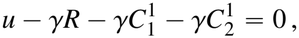

which says that the total amount of ribosomes 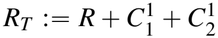 equals *u*/*γ* at steady state. Substituting the expressions for 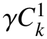, we finally obtain the equation that determines the steady-state level of free ribosomes:

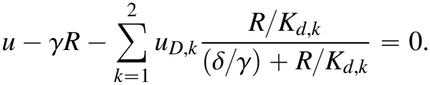

Note that the left-hand side is strictly decreasing in *R*, equals *u* > 0 at *R* = 0, and is ⩽ 0 at *R* = *u*/*γ*. Hence, this equation has exactly one solution, which lies in (0, *u*/*γ*]. Once *R* is known, *m*_*k*_, 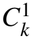 and 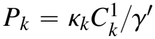 follow from the formulas given above.

We are interested in the response of *P*_1_ to *u*_*D*,1_, in the case that *m*_2_ is not zero, that is, in the presence of the system Σ_2_. For that purpose, we need to compute *R* as a function of *u*_*D,k*_, and then solve for the steady state value of *P*_1_ as a function of *R*. In order to better understand the behavior of this response, we will make the following simplifying assumption:

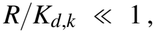

corresponding to having a small free ribosome level and/or weak binding to the mRNA. Although this assumption is often met in practice (10), the qualitative results that follow do not depend on it. In any event, since also *γ* < *δ*, this assumption gives *γR*/*K*_*d,k*_ ≪ *δ*, which is the only property used below. In particular, (*R*/*K*_*d,k*_)/((*δ*/*γ*) + *R/K*_*d,k*_) ≈ *γR*/(*δK*_*d,k*_) in the equation for *R* derived above, which leads to the following expression for the steady-state ribosome level:

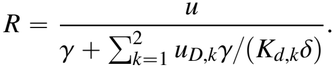

With this, since 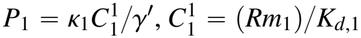, and *m*_1_ = *u*_*D*,1_/(*δ* + *γR*/*K*_*d*,1_) ≈ *u*_*D*,1_/*δ* (by *γR*/*K*_*d,k*_ ≪ *δ* with *k* = 1), we have (this is an approximation, but we are writing it as an equality for simplicity):

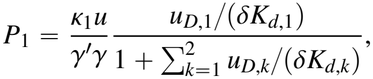

which describes how the response of *y*_*D*_ = *P*_1_ to *u*_*D*,1_ is affected by the presence of the system Σ_2_ (*u*_*D*,2_ ≠ 0). The resulting responses of *P*_1_ to its own input *u*_*D*,1_, and to *P*_2_’s input *u*_*D*,2_, are shown in Figure 5(c). The corresponding molecular mechanism is depicted in Figure 5(d), which illustrates that when we increase the amount of mRNA *m*_2_ (via *u*_*D*,2_), the ribosome will occupy the *m*_2_ molecules, leaving less *m*_1_ molecules occupied. This ultimately leads to a decrease of the translated protein *P*_1_ as *u*_*D*,2_ increases (see also Fig. S6). As in the previous cases, when *s*_12_ = 0 in the differential equation of *R*, then *y*_*D*_ would not be affected by *u*_*D*,2_.

**Fig. S6.**
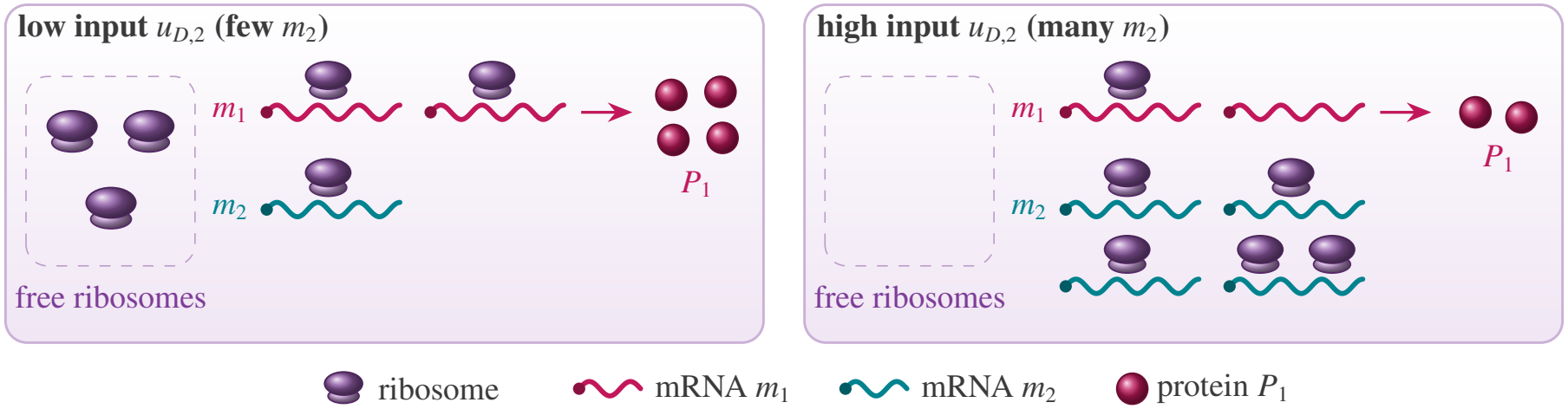
Molecular picture of the coupling through ribosomes in the resource sharing example of Section S8 (compare Fig. 5(d)). The input *u*_*D*,2_ sets the transcription rate of *m*_2_; ribosomes bound to *m*_1_ make *P*_1_, and ribosomes bound to *m*_2_ make *P*_2_ (not shown). Both panels contain the same total number of ribosomes (six): when *µ* = *γ*, the total 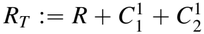 satisfies 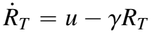, so *R*_*T*_ = *u*/*γ* at steady state, whatever the values of *u*_*D*,1_ and *u*_*D*,2_. Left: at low *u*_*D*,2_, there are few copies of *m*_2_, some ribosomes are free, and both copies of *m*_1_ are translated. Right: at high *u*_*D*,2_, the many copies of *m*_2_ sequester the ribosomes, so no free ribosome is left and only one copy of *m*_1_ is translated. Since 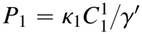 at steady state, *P*_1_ drops. Notice that no regulator directly connects the two genes: *u*_*D*,2_ affects *P*_1_ only through the term *s*_12_ in the equation for *R*. Without retroactivity (*s*_1*k*_ = 0), the free amount of ribosomes would be *u/ γ* in both panels, and *P*_1_ would not change.

#### Response without retroactivity

Without retroactivity (*s*_*ik*_ = 0), the terms −*s*_11_ − *s*_12_ are removed from the equation for *R*, which becomes 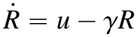, while the equations for *m*_*k*_, 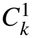, and *P*_*k*_ do not change. At steady state, *R* = *u*/*γ*, and this is true no matter what values *u*_*D*,1_ and *u*_*D*,2_ take. The expressions 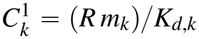 derived above and *m*_*k*_ = *u*_*D,k*_ */*(*δ* + *γR/K*_*d,k*_) still hold in this no-retroactivity scenario, because they come only from the downstream equations. Therefore:

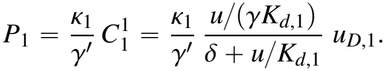

Thus, without retroactivity, *P*_1_ is proportional to its input *u*_*D*,1_. It is independent of *u*_*D*,2_, because Σ_2_ can affect Σ_1_ only through the load on ribosomes, which are no longer depleted. Making the same approximation as above, with *k* = 1 and *R* = *u*/*γ* (that is, *u*/*K*_*d*,1_ ≪ *δ*), this becomes 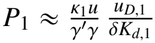, which is the same as the expression for *P*_1_ with retroactivity, but without the denominator 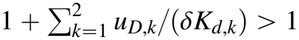. We conclude that the response with retroactivity is less or equal than the one without it, and this holds for every possible *u*_*D*,1_ > 0. Also, it is a decreasing function of *u*_*D*,2_. This is illustrated in Fig. 5(c).

These above conclusions do not depend on the approximation *R /K*_*d,k*_ ≪1. Indeed, let *f* (*R*) denote the left-hand side of the equation for *R* derived above. For *R* > 0, *f* is strictly decreasing in *R* and in *u*_*D*,2_, and *f* (*u/ γ*) < 0 when *u*_*D*,1_ > 0. Hence the steady-state *R* is smaller than *u/γ*, its value without retroactivity, and it decreases as *u*_*D*,2_ increases. Since

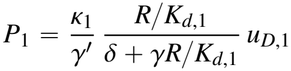

is increasing in *R*, with or without retroactivity, it follows that *P*_1_ is smaller with retroactivity than without it, and that, with retroactivity, it decreases as *u*_*D*,2_ increases.

### S9. Analysis of resource serial connection model

In this example, system 5 becomes the system that we analyzed in Section S8, except that we set 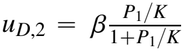. In other words, the input to downstream system 2 is *P*_1_, the output of downstream system 1, acting as a transcriptional activator for this second system (see Fig. S7 for a molecular picture). Also, we now take the output of the second system, *P*_2_, as the output of interest. The equations thus are:

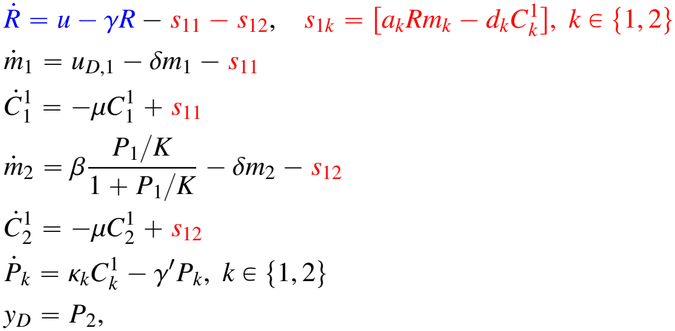

We assume again that *µ= γ*. Proceeding as above, by setting the time derivatives to zero, we can compute the response of *P*_2_ to *u*_*D*,1_. We will show that this response is biphasic, that is, as *u*_*D*,1_ increases, the output *y*_*D*_ ultimately goes down.

Let

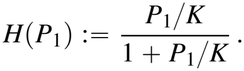

Since the system is the same one that we studied in Section S8, but with *u*_*D*,2_ replaced by *βH*(*P*_1_), the steady-state relations that we had there still hold after this replacement. Thus, with *K*_*d,k*_ *= (d*_*k*_ *+γ)/a*_*k*_ as before,

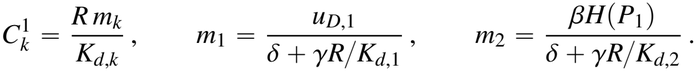

Writing

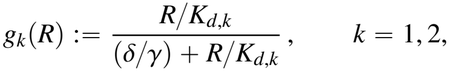

we have, as in Section S8, that 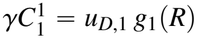 and 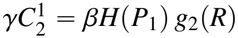. Since 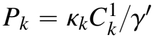, it follows that

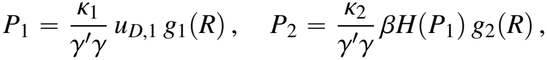

and the equation for the free ribosomes, 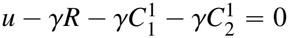, becomes:

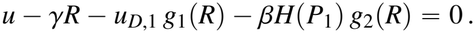

After substituting the expression for *P*_1_, the left-hand side is a function of *R* alone. This function is strictly decreasing in *R*, because *g*_1_, *g*_2_ and *H* are increasing. Moreover, the function equals *u >*0 at *R =* 0 and it is *≤*0 at *R=u/ γ*. Therefore, for each *u*_*D*,1_ *≥*0, there is exactly one steady state, with *R* ∈ (0, *u/ γ*], and *P*_1_ and *P*_2_ are given by the formulas above.

To obtain explicit expressions, we keep the assumption *R*/*K*_*d,k*_ « 1 of Section S8, so that, as there, *γR*/*K*_*d,k*_ « *δ*, and therefore *g*_*k*_(*R*) ≈ *γR*/(*δK*_*d,k*_) for *k* = 1, 2. The equation for *R* then becomes

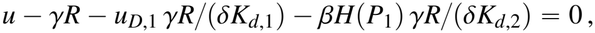

which gives us:

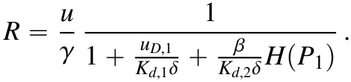

**Fig. S7.**
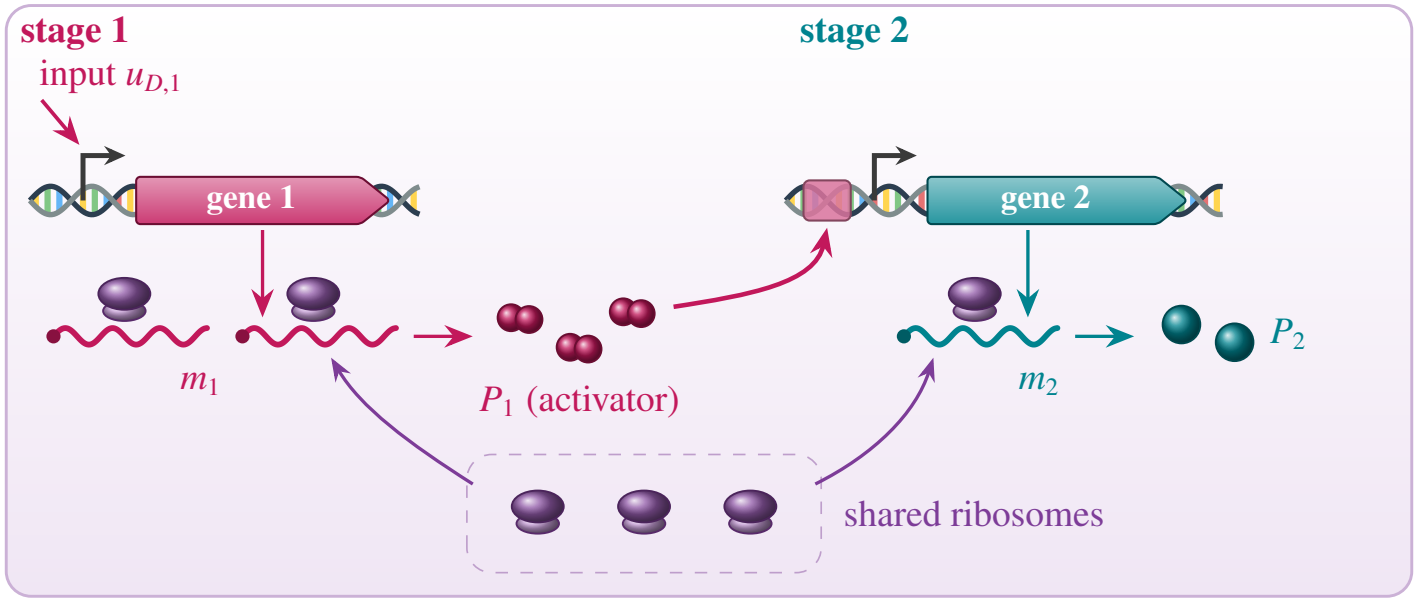
Molecular picture of the cascade with shared ribosomes of Section S9 (compare Fig. 6(a)). The input *u*_*D*,1_ sets the rate at which gene 1 is transcribed into *m*_1_; the vertical arrows from each gene to its mRNA indicate transcription. The protein *P*_1_, translated from *m*_1_, activates the transcription of gene 2, so that *u*_*D*,2_ = *βH* (*P*_1_), and *m*_2_ is translated into the output *P*_2_. Both mRNAs are translated by ribosomes from the same pool. At high values of *u*_*D*,1_, the many copies of *m*_1_ sequester most of the ribosomes, so that few remain for translating *m*_2_; in this way, *P*_2_ decreases even though *P*_1_ keeps increasing. The response from *u*_*D*,1_ to *P*_2_ is biphasic (Fig. 6(c)). Without retroactivity (*s*_1*k*_ =0), the free amount of ribosomes would be *u*/*γ* whatever the value of *u*_*D*,1_, and this response would be monotone.

Furthermore, substituting the above approximation into the expressions 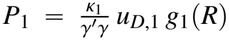 and 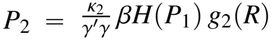 derived above, in which the factor *γ* then cancels, gives:

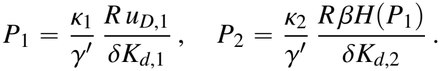

By substituting the expression for *R* into those for *P*_1_ and *P*_2_, we finally obtain

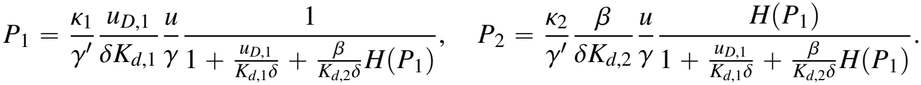

The first formula is an equation for *P*_1_ whose right-hand side is decreasing in *P*_1_ and increasing in *u*_*D*,1_, so it has exactly one solution *P*_1_ *≥*0, which is positive when *u*_*D*,1_ > 0 and increases with *u*_*D*,1_. Since *H* (*P*_1_)< 1, the second formula gives

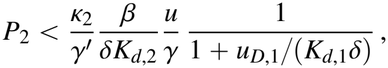

so, even though *P*_1_ increases with *u*_*D*,1_, *P*_2_ ⟶ 0 as *u*_*D*,1_ ⟶ ∞. On the other hand, *P*_1_ = *P*_2_ = 0 when *u*_*D*,1_ = 0, while *P*_2_ > 0 when *u*_*D*,1_ > 0. Therefore, *P*_2_ is not monotonic in *u*_*D*,1_: it attains a maximum at a positive value of *u*_*D*,1_ and tends to zero as *u*_*D*,1_ ⟶ ∞. This is the biphasic behavior shown in Figure 6(c).

#### Response without retroactivity

Without retroactivity, once again 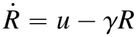, so *R = u/ γ* at steady state. Note that this holds for any given value of *u*_*D*,1_. Proceeding just as we did in Section S8, with *u*_*D*,2_ = *βH* (*P*_1_), we obtain now:

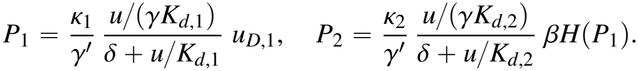

Since *P*_1_ is proportional to *u*_*D*,1_ and *H* is an increasing function, it follows that *P*_2_ is increasing on *u*_*D*,1_. Moreover, *P*_2_ approaches the asymptotic value 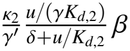 when *u* _*D*,1_ ⟶ ∞. Thus we obtain qualitatively a monotone response like the one labeled *s*_*ik*_ =0 in Fig. 6(c). Making the same approximation as above, with *R = u*/*γ* (that is, *u*/*K*_*d,k*_ ≪ *δ* for *k =*1, 2), these become the expressions for *P*_1_ and *P*_2_ derived above without their common denominator 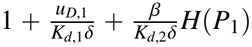, which originated from the depletion of the free ribosomes and was responsible for *P*_2_ converging to zero as *u*_*D*,1_ ⟶ ∞.

As in Section S8, these conclusions do not qualitatively depend on our simplifying approximation *R*/*K*_*d,k*_ ≪ 1. Indeed, the exact equation for *R* derived above gives *u*_*D*,1_ *g*_1_(*R*) ⩽*u*, so *g*_1_(*R*) ⟶ 0, and therefore *R* ⟶ 0, as *u*_*D,1*_ ⟶ ∞. Since *H*(*P*_1_) < 1, it follows that 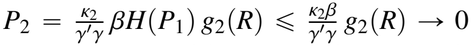 as *u*_*D,1*_ ⟶ ∞, while *P*_2_ = 0 when *u*_*D*,1_ = 0 and *P*_2_ > 0 when *u*_*D*,1_ > 0. So, with retroactivity, *P*_2_ attains a maximum at a positive value of *u*_*D*,1_ and tends to zero as *u*_*D*,1_ ⟶ ∞, whereas without retroactivity it is increasing in *u*_*D*,1_. The term responsible for this difference is *s*_11_ in the equation for *R*, which represents the load that *m*_1_ places on the ribosomes. If we had only removed this term from that equation, then at steady state we would have 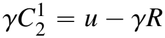, so 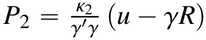. In this case *R* solves *u* − *γR − βH*(*P*_1_) *g*_*2*_ (*R*) = 0, with 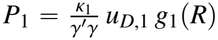 increasing in *u*_*D*,1_ for each fixed *R*, so *R* decreases as *u* _*D*,1_ increases, and therefore *P*_2_ is increasing in *u*_*D*,1_. If instead only *s*_12_ were removed, the equation for *R* would still give *u*_*D*,1_ *g*_1_(*R*) ⩽*u*, and the argument above would still show that *P*_2_ → 0 as *u*_*D*,1_ → ∞ and the response would remain biphasic.

### S10. Analysis of scaffolding model

The general system 5 then takes the form:

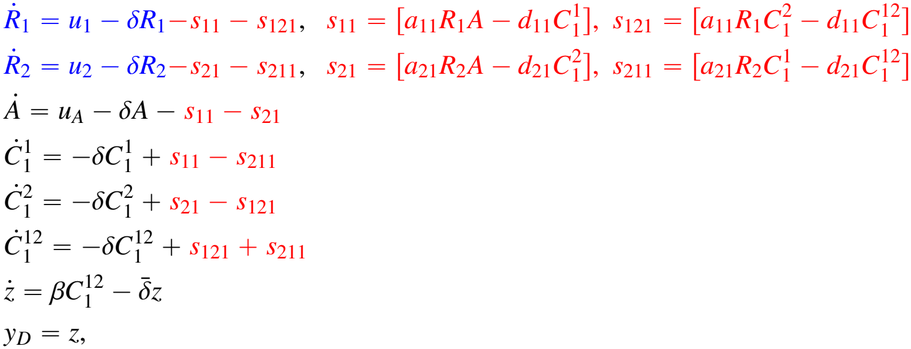

in which 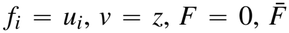 implicitly defined, 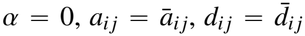, and *µ =γ= δ* is the decay rate constant for all species except *z*, which decays at rate 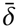. Notice that each resource is loaded in two ways: it can bind a free scaffold, or it can complete a scaffold that already carries the other resource. The corresponding set of chemical reactions is given by

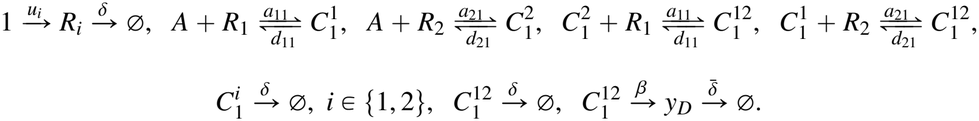

Notice that 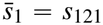 and 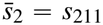, in terms of the notations of the paper.

The input/output response of interest here is the steady state response from *u*_*A*_ to *y*_*D*_. To compute steady states, we set derivatives to zero. Let us introduce the total amounts of resources and scaffold, 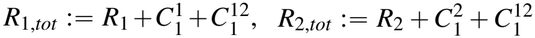, and 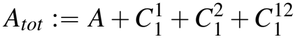. Adding the corresponding equations, and observing that all the binding fluxes cancel, we then obtain:

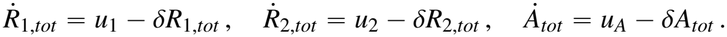

Thus, at steady state we have *R*_1,*tot*_ =*u*_1_/*δ, R*_2,*tot*_= *u*_2_/*δ* and *A*_*tot*_ = *u*_*A*_/*δ*. Moreover,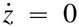 gives 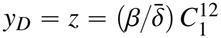 at steady state, so it suffices to study 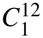.

Qualitatively, when *u*_*A*_ is small, adding scaffold *A* creates additional opportunities for one molecule of *A* to capture both resources, so 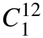 increases. When *u*_*A*_ is very large compared to the two resource totals, almost every resource molecule is captured somewhere, but the resources are increasingly likely to reside on different scaffold molecules. The singly bound species 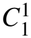 and 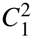 then dominate, while the probability that the same scaffold contains both scarce resources decreases. Consequently 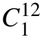 eventually decreases (see Fig. S8). The network above is a special case of the scaffold-binding system analyzed in (11) and is also the same system analyzed and experimentally characterized in (12).

**Fig. S8.**
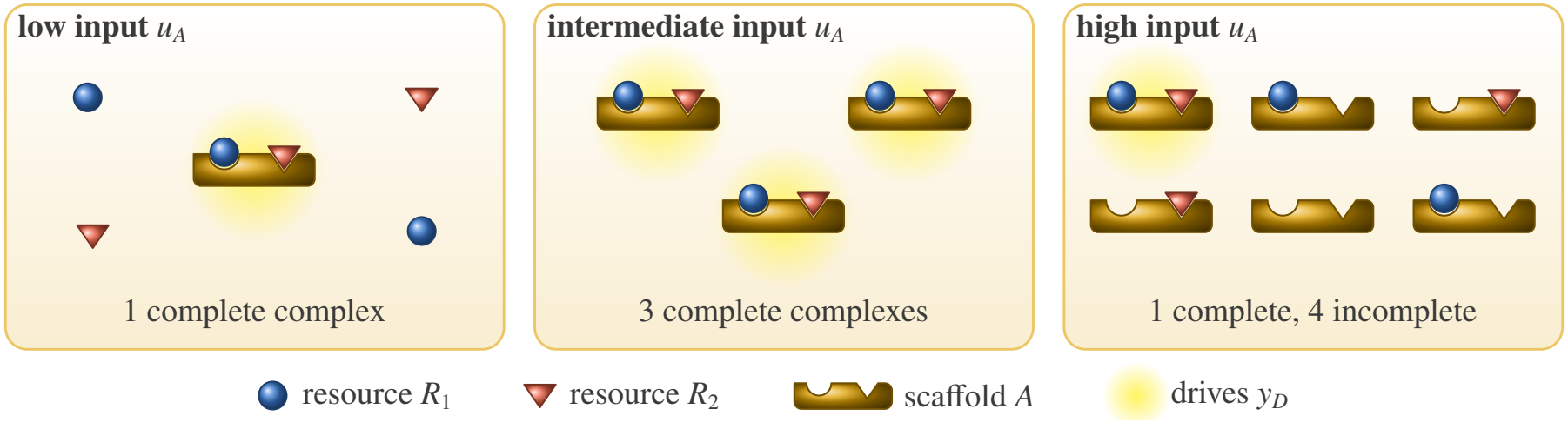
Molecular picture of the biphasic response in the scaffolding example of Section S10 (compare Fig. 7(d)). The scaffold *A*, produced at rate *u*_*A*_, has one binding site for each resource: a round pocket for *R*_1_ and a triangular notch for *R*_2_. Only a scaffold that carries both resources (a complete complex, marked by the glow) activates the expression of *y*_*D*_. All three scenes contain three copies of each resource, because at steady state *R*_1,*tot*_ *= u*_1_ /*δ* and *R*_2,*tot*_ *=u*_2_/ *δ*, whatever the value of *u*_*A*_. Left: at low *u*_*A*_, the one scaffold carries both resources, and the remaining resources are free. Middle: at intermediate *u*_*A*_, three scaffolds hold all the resources, in three complete complexes. Right: at high *u*_*A*_, the resources are spread over many scaffolds, most of which carry only one of them; only one complete complex is left, and *y*_*D*_ drops. Without retroactivity 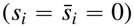, the free amounts of the resources would be *u*_*i*_ */δ* whatever the value of *u*_*A*_, and *y*_*D*_ would increase linearly with *u*_*A*_.

The above qualitative discussion can be made rigorous as follows. Setting 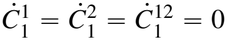 gives

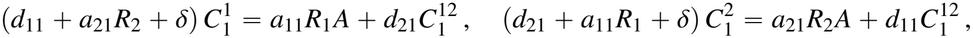

and

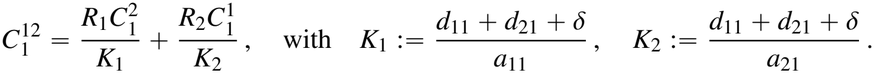

When *u*_*A*_ = 0, we have *A*_*tot*_ = 0, so 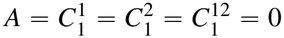 and thus *y*_*D*_ =0.

When *u*_*A*_ > 0 (and *u*_1_, *u*_2_ > 0), we have that *A* must be positive at steady state, because substituting *A*= 0 in the right-hand side of the 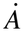 equation would give 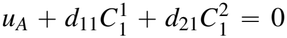, contradicting that *u*_*A*_ >0.

Similarly, *R*_1_ > 0 and *R*_2_ > 0. The equations obtained from 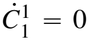 and 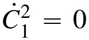 then give 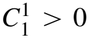 and 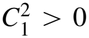, since their right-hand sides are positive, and the expression for 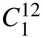 then gives 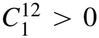, so that *y*_*D*_ > 0.

The steady state is also unique. To show this, we use injectivity, as we also did in (8) for the model of activator and repressor competition. Let *f* denote the right-hand side of the differential equations for 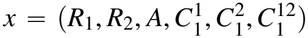 (the equation for *z* is decoupled from these). Since each of these six species decays at rate *δ*, there are no conservation laws, and the determinant criterion of (13) can be applied directly to the Jacobian matrix *D f* (*x*). Assigning independent rate constants to the eight binding and unbinding reactions, a direct expansion (not shown here) gives that det (−*D f* (*x*)) is a polynomial in these rate constants, in *δ*, and in the concentrations, with 125 terms, all of whose coefficients are positive. Hence *f* is injective on the positive orthant, so there is at most one positive steady state, and we showed above that every steady state is positive when *u*_*A*_ *>* 0. A steady state exists because the set of nonnegative concentrations with *R*_1,*tot*_ *⩽u*_1_ / *δ, R*_2,*tot*_ *⩽u*_2_/*δ* and *A*_*tot*_ *⩽u*_*A*_/*δ* is compact, convex, and invariant under the dynamics, so that Brouwer’s fixed point theorem applies, as done in (8) for the activator/repressor system. Therefore, for each *u*_*A*_ > 0 there is precisely one steady state.

We next show that 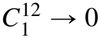 as *u*_*A*_ → ∞. Since 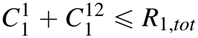 and 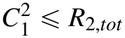, we have

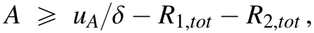

so we know that *A* → ∞ as *u*_*A*_ → ∞. The equation obtained from 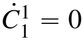 gives

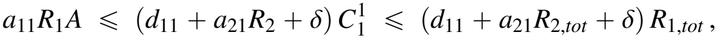

from which we obtain the upper bound

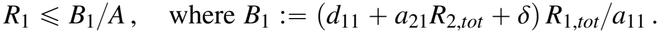

Similarly, we have that

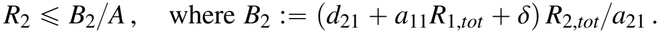

Using these bounds, together with 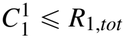 and 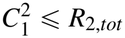, in the expression for 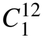, we obtain finally the bound:

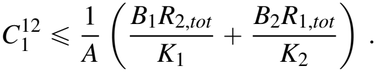

The right-hand side tends to zero as *u*_*A*_→ ∞. In summary, we have that (a) *y*_*D*_ *=* 0 when *u*_*A*_ *=* 0, (b) *y*_*D*_ *>* 0 when *u*_*A*_ *>* 0, and (c) *y*_*D*_ → 0 as *u*_*A*_ → ∞. We conclude that the response is biphasic, as we wanted to show. Similar statements hold for any number of independently binding molecules *R*_*i*_, see (11).

We remark that one can also estimate the rate at which *y*_*D*_ decays. As *u*_*A*_ → ∞, we have 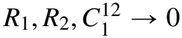, and therefore 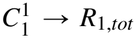 and 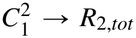. The equations obtained from 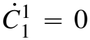 and 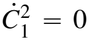 then give *R*_1_*A* → *K*_*m*1_*R*_1,*tot*_ and *R*_2_*A* → *K*_*m*2_*R*_2,*tot*_, where *K*_*m*1_ ≔ (*d*_11_ +*δ*)/*a*_11_ and *K*_*m*2_ ≔ (*d*_21_ +*δ*)/*a*_21_. Substituting in the expression for 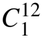, and using that *A* ≈ *u*_*A*_/*δ* for large *u*_*A*_, we conclude that, for large *u*_*A*_,

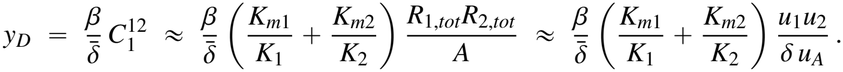

#### Response without retroactivity

Without retroactivity 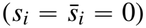, the equations for the resources become 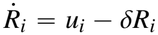. We conclude that at steady state *R*_*i*_ = *u*_*i*_ */δ*. This holds for any given value of *u*_*A*_. Observe that the equations for 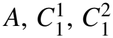 and 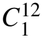 are unchanged. With *R*_1_ and *R*_2_ fixed, these four equations are linear in 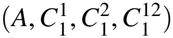, and *u*_*A*_ is their only constant term, so their steady state is proportional to *u*_*A*_. More explicitly, the steady-state equations for the three complexes can be solved to obtain 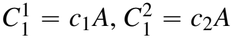 and 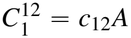, where we defined

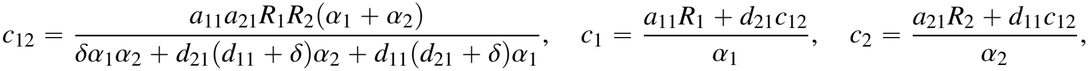

and where *α*_1_ ≔ *d*_11_ +*δ* +*a*_21_*R*_2_ and *α*_2_ ≔ *d*_21_ +*δ* +*a*_11_*R*_1_. These constants depend on *u*_1_ and *u*_2_ but do not depend on *u*_*A*_. Adding the four equations shows that 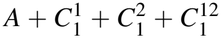 satisfies 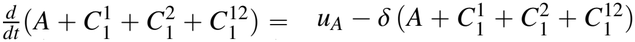 so this total equals *u*_*A*_*/ δ* at steady state, and *A = u*_*A*_ /(*δ(1+*c_1_ + c_2_ + c_12_)). Therefore

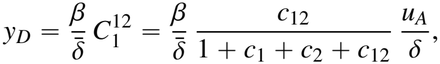

which increases linearly with *u*_*A*_: the monotone response marked 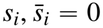 in Fig. 7(c).

## Notes

### Competing Interest Statement

The authors have declared no competing interest.

